# RNA polymerase occlusion factors restrict nucleic-acid engagement

**DOI:** 10.64898/2026.12.09.771125

**Authors:** Owain J. Bryant, Anthony M. Ciancone, Alexander V. Yakhnin, Kaylah A. Longmore, Mikhail Bubunenko, Lucyna Lubkowska, Katerina Atallah-Yunes, Thomas Griffiths, Kitaik Lee, Justin C. Deme, Mikhail Kashlev, Susan M. Lea, Francis J. O’Reilly

## Abstract

Discovery of regulatory mechanisms is biased toward factors that can be purified or whose loss produces a strong phenotype, obscuring other modes of regulation even in the best-studied molecular machines. Bacterial RNA polymerase (RNAP) binds and releases DNA and RNA, yet how access to its nucleic-acid-binding surfaces is regulated between productive states is unclear. Combining in situ crosslinking mass spectrometry, cryo-EM of endogenous and reconstituted complexes, and nascent-transcript profiling, we define two RNAP assemblies. YacL forms a NusG-RNAP complex that occupies upstream DNA and emerging RNA paths. Its loss causes NusG-dependent accumulation of RNA 3′ ends on RNAP. YifE (MaoP) binds an uncharacterized surface of RpoB and extends an acidic tail toward the promoter-recognition region. Its loss causes broad transcriptional changes. We propose that YacL and YifE, like δ in Bacillota, are occlusion factors that limit nucleic-acid access to RNAP, and suggest they have counterparts in other lineages.

**Highlights:**

- In-cell crosslinking MS maps YacL and YifE (MaoP) on bacterial RNA polymerase.
- YacL binds NusG and occupies the upstream-DNA and RNA-exit paths of RNAP
- YacL prevents NusG-dependent accumulation of RNAP associated-RNA at transcript 3′ ends
- YifE regulates transcription initiation through a conserved charged tail

## Introduction

Our understanding of cellular regulation is shaped by mechanisms that can be investigated through biochemical reconstitution or detected through genetic phenotypes. As a result, mechanisms that are transient, context-dependent, or phenotypically subtle can remain undiscovered even in intensively studied systems. Bacterial RNA polymerase (RNAP) is one such system. RNAP binds promoter DNA during initiation, maintains contact with both DNA and nascent RNA throughout elongation, and releases the transcript at termination ^1,2^, yet the regulation of nucleic-acid access to the enzyme outside productive transcription complexes is less well understood. This question is important because RNAP is not automatically reset after each transcription cycle and, following transcript release, it can remain associated with DNA, slide over long distances, and reinitiate unregulated transcription without σ factor ^3,4^. In the absence of DNA, RNAP core can also bind RNA to form unproductive complexes ^5^. These observations suggest that preventing inappropriate occupation of RNAP nucleic-acid-binding surfaces, and clearing bound nucleic acids when such interactions occur, is a fundamental but understudied aspect of transcription regulation.

Several mechanisms are known to restrict access to RNAP nucleic-acid-binding surfaces. In Enterobacteriaceae, the σ⁷⁰ acidic region 1.1 occupies the downstream DNA channel of the RNAP holoenzyme until it is displaced by promoter DNA ^6,7^. Similarly, 6S RNA occupies the nucleic-acid-binding cleft of σ⁷⁰-containing RNAP, competing with promoter DNA and preferentially inhibiting transcription from a subset of promoters ^8,9^. Following termination, the Swi2/Snf2 ATPase RapA removes RNAP that remains associated with DNA and limits non-specific DNA binding ^10-12^. Other bacterial lineages have evolved distinct solutions. In Bacillota, the δ subunit combines an RNAP-binding globular domain with a disordered polyanionic tail that promotes RNA dissociation, modulates open-complex formation, and accelerates RNAP recycling ^5,13^. HelD, a specialized UvrD-family ATPase characterized in Bacillota and Actinomycetota,^14^ inserts into the main and secondary channels of RNAP to expel bound nucleic acids ^6,15^. Enterobacteria lack both δ and HelD,^16^ raising the possibility that additional mechanisms remain to be discovered for controlling nucleic-acid access to RNAP in these organisms.

Regulators that are transient, context-dependent, or phenotypically subtle can escape both biochemical reconstitution and genetic screens, and the recent characterization of CedA and RNase HII as RNAP-associated factors demonstrates that the inventory of RNAP binders is still incomplete ^17,18^. Crosslinking mass spectrometry in intact cells can extend this inventory by capturing interactions before lysis and identifying the crosslinked residue pairs ^19-21^. This approach provided early spatial restraints on the association of the δ subunit on Bacillus subtilis RNAP ^22^. Structural analysis of endogenous complexes and assemblies within cells can, in turn, directly establish their organization without requiring a predefined subunit composition or stoichiometry ^21,23-27^. Together, these approaches provide a means to discover RNAP assemblies and determine how their components engage the enzyme.

Previous proteomic observations also left unresolved questions about the RNAP interaction network. A protein of unknown function, YacL, has previously been detected in purifications of *E. coli* RNAP and NusG ^28,29^. Our subsequent crosslinking MS analysis of fractionated bacterial lysates placed YacL near NusG and the upstream-DNA region of RNAP and also detected crosslinks between another protein, YifE, and RpoB ^30^. YifE, also known as MaoP for a proposed role in organizing the Ori macrodomain, was previously described as a nucleoid-associated regulator, and is needed for full σS activity ^31-34^. However, these observations did not define the mechanistic basis for the proposed functions or whether either protein directly regulates transcription through an association with RNAP.

To determine how factors associated with RNAP in cells influence its engagement with nucleic acids, we combine whole-cell crosslinking MS, targeted in-cell photo-crosslinking (PhIX-MS)^23^, cryo-EM of endogenous complexes and nascent-transcript profiling in *Salmonella enterica* and *Escherichia coli* to uncover how additional factors engage RNAP and regulate its interactions with nucleic acids ^35,36^. We show that YacL binds RNAP through a composite NusG-YacL interface and occupies the paths of upstream DNA and emerging RNA. In its absence, RNAP accumulates at RNA 3′ ends in a NusG-dependent manner. We also find that YifE forms a complex with RNAP in cells but is poorly recovered without prior in-cell crosslinking, revealing an association that is not readily preserved during purification. YifE docks on a previously uncharacterized surface of RpoB and carries a conserved charged tail that crosslinking places near the promoter-recognition region. Loss of YifE broadly alters transcription initiation. We propose that YifE and YacL limit unproductive encounters between RNAP and nucleic acids at opposite ends of the transcription cycle, revealing occlusion of nucleic-acid-binding surfaces on DNA-free RNAP as a mechanism for regulating distinct stages of the transcription cycle.

## Results

### *In situ* crosslinking MS maps the *S. enterica* protein interaction network

To identify RNAP-associated proteins missed by conventional pulldown approaches, we first mapped the whole-cell interactome of *S. enterica* by crosslinking MS with the cleavable crosslinker DSSO (**Figure 1A, S1A**). RNAP subunits are among the most abundant proteins in the whole-cell proteome (RpoB, RpoC and RpoZ rank in the top 6% of 3,338 proteins; **Table S1A**), making this complex accessible to untargeted crosslinking MS (**Figure S1B**)^37^. We identified 1,351 inter-protein crosslinks, corresponding to 689 protein-protein interactions at false discovery rate (FDR) of 2% (**Figure 1B**, **Table S1B**).

**Figure 1.**
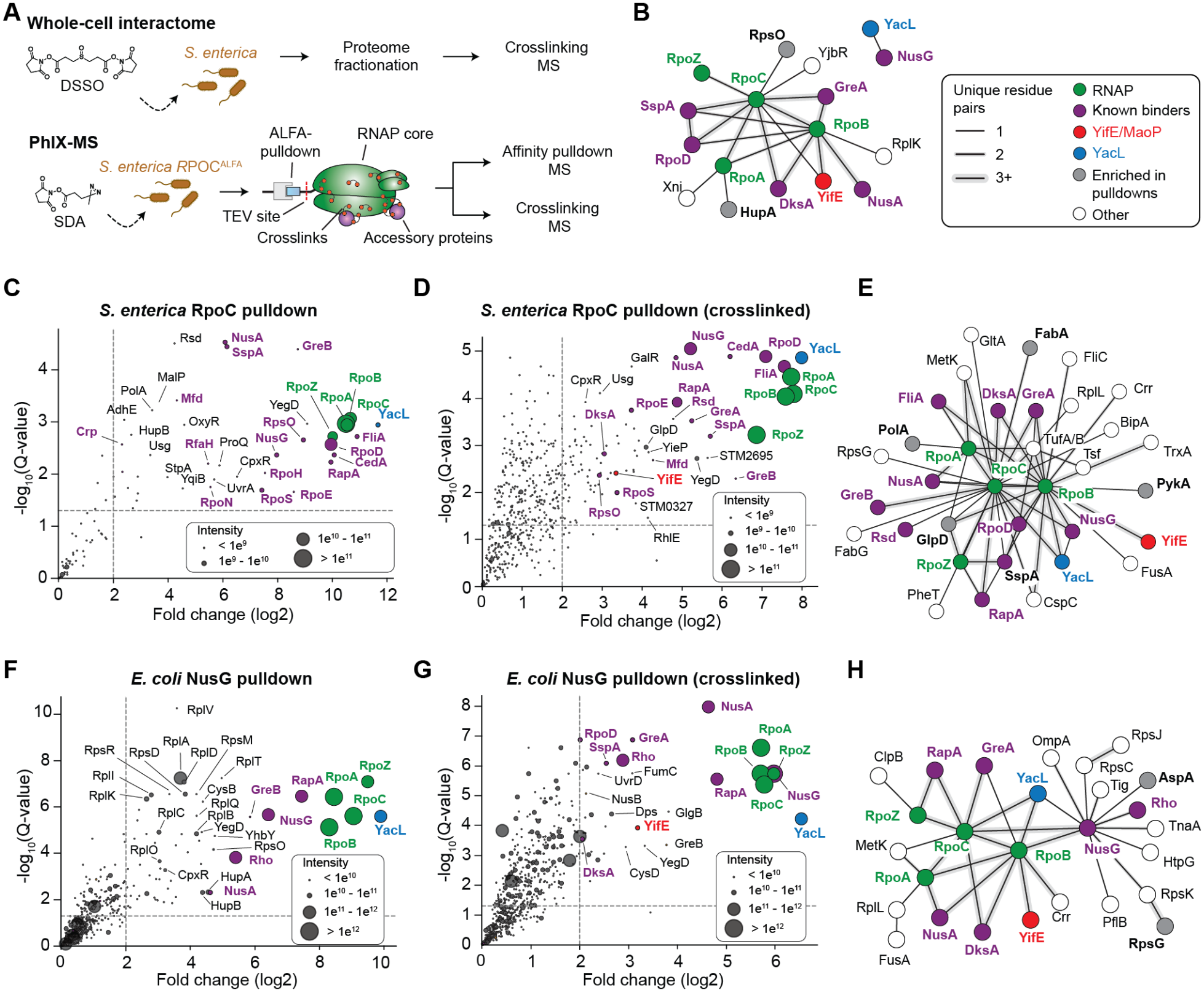
The RNAP interactome in cells. **(A)** *In situ* crosslinking MS workflow. Above, whole-cell DSSO crosslinking of *Salmonella enterica* followed by proteome fractionation and crosslinking mass spectrometry. Below, PhIX-MS: SDA crosslinking of an ALFA-tagged RpoC strain, affinity pulldown and TEV release of the RNAP core with its accessory proteins, read out by both affinity and crosslinking mass spectrometry. **(B)** Sub-network of the whole-cell crosslinking network centered around RNAP. **(C, D)** *Salmonella enterica* RpoC-ALFA pulldown without **(C)** and with **(D)** crosslinking. YifE is recovered only after crosslinking. **(E)** All crosslinks to the RNAP subunits within the SDA crosslinked RpoC-ALFA pull down. **(F, G)** *E. coli* NusG ALFA pulldown without **(F)** and with **(G)** crosslinking. YifE is again recovered only after crosslinking. **(H)** All crosslinks to the RNAP subunits within the *E. coli* SDA crosslinked NusG-ALFA pull down.

The network recovered many bacterial assemblies, including the 30S and 50S ribosomal subunits, ATP synthase, respiratory complexes, pyruvate and 2-oxoglutarate dehydrogenases, DNA gyrase, and the BAM complex (**Figure S1C**). The RNAP network recovered previously established binders RpoD ^38^, SspA ^39^, GreA ^40^, NusA ^41^ and DksA ^42^ (**Figure 1B, Table S4F**). On structures of *E. coli* RNAP bound to RpoD and SspA (PDB: 7C97 ^43^), NusA and NusG (PDB: 7PY5 ^44^) and DksA (PDB: 5W1T ^45^), 92–96% of these crosslinks satisfied the distance restraint (30 Å Cα–Cα)^46^, respectively (**Tables S1C-E**). The dataset therefore recapitulates known cellular organization and provides structurally interpretable distance restraints on RNAP.

To distinguish pairs likely to form a direct binding interface from those crosslinked through proximity in the cell, we modeled all 689 protein pairs with AlphaFold2-Multimer ^47^ and AlphaFold3 ^48^ (**Table S2**). Of the 40 high-confidence interactions (mean predicted interface score, ipTM >0.65 across the top three models in both AF2 and AF3), 10 predicted structures had no homolog in the PDB (**Figure S1D, E**). Three involved proteins of unknown function: YifE bound to RpoB, and two were membrane-associated pairs; YfgM-CypD ^49^ and YiaF-SrfA. For these two membrane-associated complexes, all DSSO crosslinks were satisfied as distance restraints (30 Å Cα–Cα) on AF models (**Figure S1F,G, Table S1B**). Within the RNAP network, the predicted YifE–RpoB interaction was supported by three crosslinked residue pairs and a fourth pair linked K98 in the C-terminal tail of YifE (see below) to RpoC K321 (**Figure 1B; Table S1B**). A single residue pair linked YacL to the elongation factor NusG. These observations extend our earlier crosslinking analysis of fractionated lysates ^30^ by establishing the YifE–RNAP and YacL-NusG contacts in intact *S. enterica* cells.

### Targeted PhIX-MS maps YifE and YacL on RNAP

To examine these associations in greater detail, we used targeted PhIX-MS ^23^, in which interactions are photo-crosslinked in intact cells before affinity purification. Targeted analysis recovered both membrane pairs (YfgM-CypD and YiaF-SrfA) and identified DamX as an additional partner of YiaF (**Figures S2A-F**). Direct tagging of YifE disrupted its expression, so we instead added a C-terminal ALFA tag ^50^ to the endogenous RpoC and compared RNAP pulldowns with and without prior in-cell crosslinking. RpoC pulldowns from both crosslinked and non-crosslinked cells recovered detailed RNAP interactomes (**Figure 1C,D, Tables S3A,B**), but YifE was enriched only after crosslinking (**Figure 1C,D, Tables S3A,B**). YacL, by contrast, was recovered with and without crosslinking, consistent with a more purification-stable association (**Figures 1C,D,S2G**, **Tables S3A,B**).

We next analyzed these same crosslinked samples to crosslinking MS (**Figure 1E**). This identified 3,744 residue pairs at 1% residue-pair FDR (**Table S4B**). On three benchmark RNAP structures, 82–85% of all restraints, and 66–79% of those between subunits, fell within 25 Å Cα–Cα (**Figures S2I-L and Tables S4C-E**). Five residue pairs linked YifE to RpoB, three from the globular domain and two from the C-terminal tail (S95 and K98, to RpoB D42 and E40). For YacL, 12 residue pairs linked it to NusG, RpoB and RpoC on RNAP (**Figure 1E; Tables S4A,F**)

To test whether these contacts were conserved we repeated the PhIX-MS using C-terminally ALFA-tagged NusG as bait in *E. coli.* Pulldowns again enriched known RNAP binders ^38-42^ (**Tables S3C,D**), while σ⁷⁰ was comparatively depleted relative to the *S. enterica* RpoC purification (**Figure 1H**). This is consistent with enrichment of a more elongation-associated RNAP population ^51^ because NusG and σ⁷⁰ compete for the same binding site (**Figures 1F,G, S2H**). YifE was again enriched only after in-cell crosslinking (**Figure S2J, Tables S3C,D**), with crosslinks to RpoB, whilst YacL crosslinked to NusG, RpoB, and RpoC (**Figure 1H; Table S4J**). Thus, different baits in two species recovered the same interactions. Crosslinking MS reveals only binary interactions, we therefore turned to endogenous cryo-EM of endogenous RNAP to ask which proteins occupy the same RNAP.

### Endogenous cryo-EM resolves a cooperative NusG-YacL RNAP assembly

We purified RNAP from late-log phase *S. enterica* carrying a chromosomally encoded ALFA-tagged RpoC subunit (OD_600_ = 1.0) (**Figure 2A**; STAR Methods). Alongside the core subunits the preparation contained RapA, σ⁷⁰, NusG and YacL (**Figure 2A, S3A, S4**). Single-particle analysis of 3,760,021 particles yielded a 2.5 Å reconstruction containing endogenous DNA (**Figure 2B, S3**). We saw additional density at the σ/NusG-binding region. We therefore performed focused classifications with a mask this region which separated six classes (**Figure 2C, Figure S3**): an initiation complex carrying σ-factor and promoter DNA (15% of particles, **Figure 2C,D**), DNA-bound RNAP core (20%), three classes with weak density for σ factor and promoter DNA (total 47%), and one, 18% of particles at 2.9 Å, carrying both NusG and YacL (**Figure 2C**). Given the established association of NusG with elongating RNAP ^52,53^, we expected to recover NusG-containing RNAP independently of YacL. Instead, despite YacL being less abundant than NusG in whole-cell proteomics (**Figure S1B**, **Table S1A**), classifications only found NusG together with YacL, with no detectable RNAP-NusG or RNAP-YacL classes. Consistent with this coupling, RNAP purified from Δ*yacL* cells contained significantly less NusG (**Figure S5A**). These observations suggest that YacL and NusG form a cooperative RNAP assembly.

**Figure 2.**
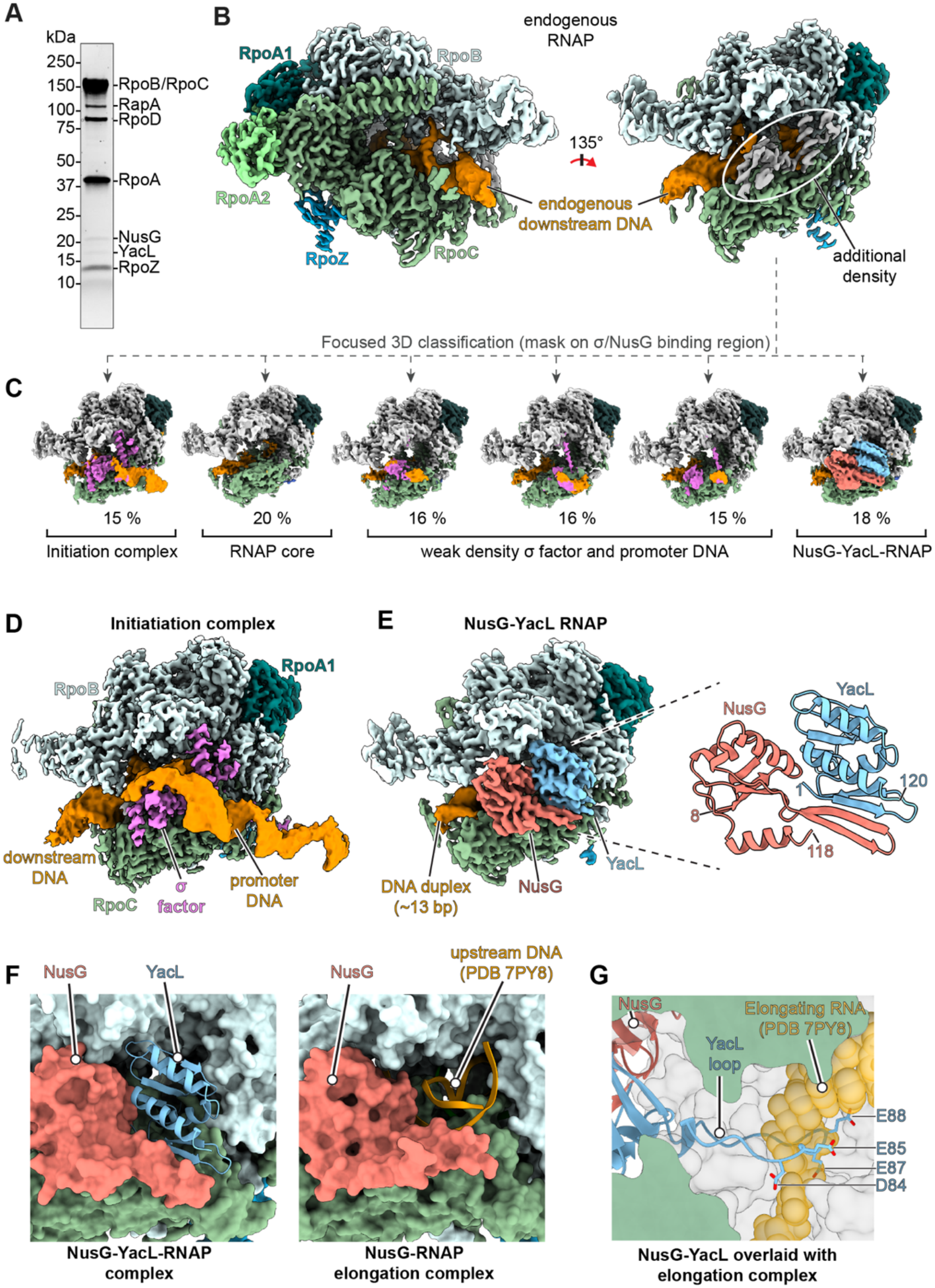
Cryo-EM of endogenous RNAP identifies a NusG-YacL-RNAP complex that occludes the nucleic-acid paths. **(A)** Endogenous *Salmonella* RNAP prepared for cryo-EM. Coomassie-stained gel of the subunits and annotated associated factors recovered. **(B)** The 2.5 Å endogenous reconstruction in two orientations. Endogenous DNA is orange and additional unexplained density (grey) is circled. **(C)** Focused three-dimensional classification of the endogenous particles into six states, with particle occupancy beneath each: an initiating complex (15%), RNAP core (20%), three classes carrying weak density attributable to σ-factor and promoter DNA (16%, 16% and 15%), and a NusG-YacL-complex (18%, 2.9 Å). **(D)** The initiation complex (2.6 Å), with σ-factor in magenta and promoter DNA in orange. **(E)** The NusG-YacL-RNAP complex (2.6 Å) from tandem affinity purification, NusG in salmon and YacL in blue, with a short fragment of duplex DNA in orange. Right, the atomic model of the interface, in which YacL completes the NusG β-sheet by strand addition; the first and last modeled residues of each chain are numbered. **(F)** The NusG-YacL-RNAP complex (left) compared to a NusG-containing elongation complex (right, PDB 7PY8). YacL occupies the volume that upstream DNA takes in elongation, so the two cannot be accommodated together. **(G)** Superposition on the elongation complex places a charged loop of YacL in the path of the nascent transcript, shown as gold spheres from PDB 7PY8, with the conserved acidic residues highlighted so that YacL excludes RNA by charge as well as by volume.

To resolve the RNAP-NusG-YacL assembly in greater detail, we enriched the population by tandem affinity purification through RpoC-ALFA and YacL-HIS_6_ and collected further cryo-EM data (**Figure S5B-D**). Refinement of combined 30°-tilted and untilted particles yielded a 2.6 Å reconstruction that enabled atomic model building (**Figure 2E**). This complex carried some bound fragments of duplex DNA (∼13 bp) in the cleft downstream of NusG and YacL (**Figure S6A,B**), likely through rebinding of digested DNA during purification. YacL binds the N-terminal domain of NusG through a β-strand complementation interface (**Figure 2E, Figure S6C**). A second, smaller interface buries Arg21 Arg88 of NusG against YacL at Glu71 and Glu104 (**Figure S6C**). In total these interfaces bury ∼930 Å² of surface between NusG and YacL (**Figure S6C**). A large surface area (∼1,660 Å²) is buried in additional contacts with RpoB and RpoC (**Figure S6D**). NusG bound to YacL is subtly moved relative to RNAP, and a NusG loop is remodeled into two β-strands (**Figure S6E,F**).

### YacL occupies the nucleic-acid paths through RNA polymerase

Superposition of a NusG-containing elongation complex (PDB 7PY8 ^44^) onto the YacL-NusG structure reveals that YacL does not induce large-scale conformational rearrangements within RNAP (RMSD Cα = 1.1 Å). However, the main body of YacL occupies the path normally occupied by the upstream portion of the DNA (**Figure 2F**). Consequently, simultaneous binding of YacL and elongation-complex DNA is sterically incompatible. These overlaps involve the main chain of YacL and cannot be relieved by side-chain rearrangements. YacL binding is therefore incompatible with the upstream DNA duplex and the exiting transcript of an elongation complex. The YacL loop that approaches the RNA exit channel is acidic (Asp84, Glu85, Glu87, Glu88; **Figure 2G**), which would block the exiting transcript of an elongating RNAP. The complex is not devoid of nucleic acid, because about 13 bp of duplex DNA occupy the downstream cleft (**Figure S6A,B**). This DNA may have rebound after nuclease digestion, or it may be the protected remnant of a DNA-bound complex. In the latter case the assembly would resemble the post-termination complexes in which RNAP stays on DNA after releasing its transcript ^3,10^.

### YacL suppresses a NusG-dependent 3′-RNA-associated RNAP state

To determine where YacL acts during the transcription cycle, we used RNET-seq to compare RNAP-protected RNA footprints in Δ*yacL* and wild-type cells ^54^ (**Figure 3A**, STAR Methods). Although overall gene-body profiles were similar, Δ*yacL* cells accumulated peaks approximately one RNAP footprint wide (median, 16 nt), with sharply defined 3′ edges (**Figure 3B; Figure S7,S8A**). A genome-wide scan requiring at least 25-fold enrichment of footprint abundance in Δ*yacL* libraries relative to wild-type libraries identified 86 sites, compared with 5 in label-swapped controls (empirical FDR 5.8%, see STAR Methods; **Figure 3B,C, S7**, **S8, Table S7**).

**Figure 3.**
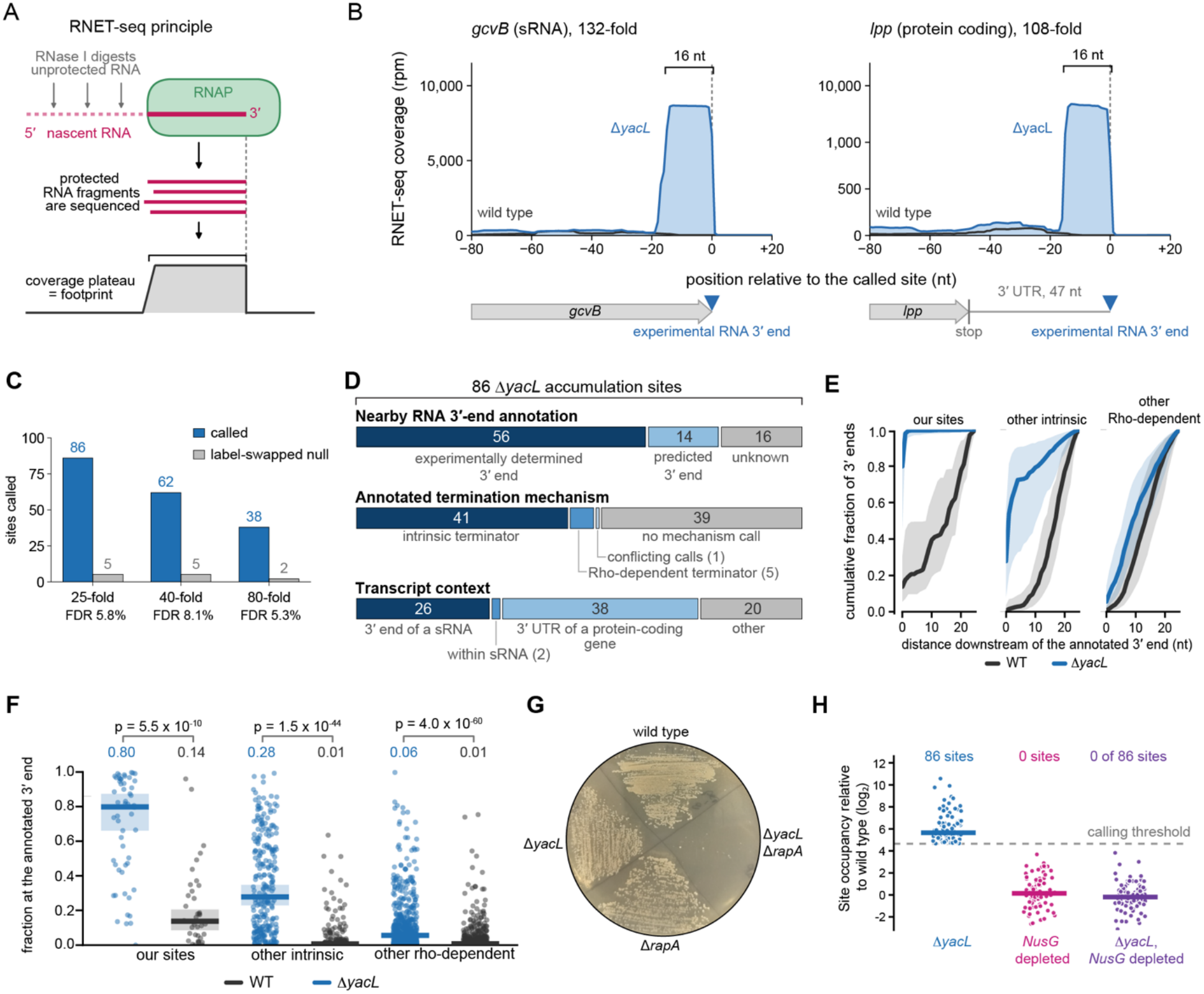
Loss of YacL causes NusG-dependent accumulation of RNAP on RNA transcript 3′ ends. **(A)** RNET-seq principle. RNase I digestion leaves RNAP-protected RNA fragments. Their coverage spans approximately one RNAP footprint (∼16-17 nt), with the downstream edge marking the RNA 3′ end. **(B)** Representative footprints at the *gcvB* sRNA (132-fold enrichment) and the *lpp* 3′ UTR (108-fold enrichment). Traces show mean coverage in reads per million for two *ΔyacL* and three wild-type libraries. Dashed lines mark the called sites, blue arrowheads mark experimentally mapped RNA 3′ ends, and brackets indicate peak width at half maximum (16 nt at both sites). **(C)** Sites called independently at 25-, 40-, and 80-fold enrichment in ΔyacL (blue), with genotype-label-swapped controls (gray). The three thresholds yielded 86, 62, and 38 sites, respectively (empirical FDRs of 5.8%, 8.1%, and 5.3%). Subsequent analyses used the 86 sites called at 25-fold enrichment. **(D)** Annotation of the 86 sites using same-strand features within 5 nt of the called edge. Top, experimentally mapped 3′ ends (56), predicted intrinsic terminators only (14), or no annotation (16). Middle, published termination mechanism: intrinsic (41), Rho-dependent (5), conflicting (1), or unassigned (39). Bottom, transcript context: sRNA 3′ end (26), elsewhere within an sRNA (2), protein-coding 3′ UTR (38), or other (20) (Table S8A). **(E, F)** Distribution of RNET-seq 3′ ends at the 56 experimentally mapped accumulation-site ends and two independent SEnd-seq reference sets comprising intrinsic and Rho-dependent terminators. Reference sets excluded positions within 5 nt of any of the 86 called sites. Blue, Δ*yacL*. Black, wild type. **(E)** Cumulative fraction of read 3′ ends from the annotated coordinate (0) to each downstream position within a 25-nt window. Lines show medians and shading indicates interquartile ranges. **(F)** Fraction of read 3′ ends in the window that map exactly to the annotated coordinate. Each point represents one measurable site. Bars show medians and boxes indicate bootstrap 95% confidence intervals. Exact paired sign tests included sites measurable in both genotypes (38 accumulation-site ends, 193 other intrinsic terminators, and 573 Rho-dependent terminators). **(G)** Growth of wild-type, Δ*yacL*, Δ*rapA*, and Δ*yacL* Δ*rapA* strains on high-salt medium. Deletion of *yacL* exacerbates the salt-sensitivity phenotype associated with loss of *rapA*. **(H)** Occupancy of the same 86 Δ*yacL* accumulation sites in Δ*yacL*, NusG-depleted, and Δ*yacL* NusG-depleted cells. Median enrichments were 50.2-fold in Δ*yacL*, 1.14-fold in NusG-depleted cells, and 0.90-fold in Δ*yacL* NusG-depleted cells. No site reached the 25-fold calling threshold in either NusG-depleted background.

Most sites coincide with RNA 3′ ends. Fifty-six of the 86 sites (65%) lay within 5 nt of an experimentally mapped RNA 3′ end^55^, and a further 14 (16%) lay within 5 nt of a predicted intrinsic terminator (**Figure 3D**, Table S8A, STAR methods) most matches were exact, with 39 of the 70 falling on the annotated nucleotide itself and 61 within 1 nt. Of the 47 previously assigned sites with a termination-mechanism, 41 are classified as intrinsic terminators, 5 as Rho-dependent terminators, and 1 carried conflicting assignments (**Figure 3D**). In contrast, transcription start sites and gene 5′ ends showed no enrichment (STAR methods). Small RNAs (sRNAs) dominate. The 28 sites that lie at sRNA 3′ ends fall in 27 loci, *cyaR* carrying two, and together account for 79% of the accumulation signal (Table S8B). Of these, 27 lay within 5 nt of annotated sRNA 3′ ends, including those of ArcZ, GcvB, OxyS, RyhB and DsrA (**Table S8B**). The remaining 16 sites lay near no annotation of any kind and exhibited the weakest accumulation signals. The nearest transcript 3′ end, terminator or processing site of any source was a median 653 nt away, and none lay within 25 nt of one.

We next asked how precisely the RNAP-associated RNA 3′ ends aligned with experimentally mapped transcript ends. For each mapped end, we examined reads whose 3′ ends fell within a 25-nt window beginning at the annotated nucleotide and measured the fraction ending at that nucleotide (**Figure 3E,F**). At the accumulation site with a mapped transcript 3′ end, we counted RNAP-protected RNA fragments ending either exactly at that nucleotide or within 25 nt downstream. In wild type libraries, a median of 14% of these footprints ended exactly at the mapped nucleotide. In ΔyacL libraries, this rose to 80% (**Figure 3E,F**). We also saw this shift at terminators outside the 86 accumulation sites. The fraction ending at the mapped nucleotide rose from 1% to 28% at other intrinsic terminators and from 1% to 6% at Rho-dependent terminators (**Figure 3E,F, Table S8B**).

To assess downstream occupancy independently of the accumulation peak height, we compared coverage in two windows flanking each site (an 80 nt window ending 200 nt before the plateau’s 5′ boundary, against 50 to 150 nt past the called edge, so that the accumulation itself falls in neither). Across the 34 sites with sufficient upstream coverage, the median downstream-to-upstream coverage ratio was similar in wild type and Δ*yacL* (0.249 and 0.224, respectively, paired Wilcoxon p = 0.75**, Figure S8D**). Thus, loss of YacL caused a sharp local accumulation of RNAP-associated RNA with little overall change in relative downstream occupancy.

The 86 accumulation sites accounted for approximately 4% of transcript-associated RNAP footprints in Δ*yacL* cells, compared with ∼0.1% in wild type. This excess occupancy is equivalent to roughly one-sixth of the freely diffusing RNA polymerase pool, assuming the trapped complexes would otherwise contribute to initiation, based on previous estimates that the freely diffusing fraction is ∼12% of total cellular RNAP ^56^. Despite this large redistribution of RNAP, transcriptomic and proteomic analyses changes were modest, with a median effect size of only 1.8-fold amongst the 223 proteins that changed significantly (**Figure S8E, Table S9**).

The accumulation of RNAP-associated RNA at mapped transcript 3′ ends, together with the position of YacL at the RNA exit channel, supports a model in which YacL limits nonproductive interactions between released transcripts and RNAP. The concentration of RNAP footprints at transcript termini prompted us to test for a genetic interaction with RapA, which promotes RNAP recycling following termination. Δ*rapA* strains are known to exhibit salt sensitivity. Consistent with previous reports, our Δ*rapA* strain displayed reduced growth under high-salt conditions, although the phenotype was less severe in our strain background than previously described. Δ*yacL* cells alone had no detectable growth defect under elevated salt conditions but exacerbated the salt-sensitive phenotype of Δ*rapA* (**Figure 3G**). This genetic interaction is consistent with YacL and RapA making distinct contributions to the fate of RNAP after termination.

The endogenous YacL-NusG structure prompted us to ask whether formation of the Δ*yacL* accumulation sites depends on NusG. At the 86 accumulation sites, median RNAP occupancy relative to wild type was 50.2-fold in Δ*yacL* cells, 1.14-fold in nusG-depleted cells, and 0.90-fold in Δ*yacL* NusG-depleted cells (**Figure 3H; Figure S8B**). Repeating the genome-wide scan at the same 25-fold threshold in both depleted backgrounds left neither distinguishable from its label-swap null, and none of the positions called was one of the 86 (**Figure S8C**). Furthermore, deletion of *yacL* did not detectably alter the transcriptional pausing phenotype associated with NusG depletion (**Figure S8F,G**). These results indicate that accumulation of RNAP-associated RNA 3′ ends in Δ*yacL* cells requires NusG.

Our cryo-EM structure finds YacL occupies the paths of upstream DNA and emerging RNA (**Figure 2F,G**). The RNAP must disengage from upstream DNA before YacL can bind RNAP in the observed configuration. These findings support a model in which YacL limits nonproductive RNAP-RNA interactions at or after transcription termination. The observed footprints could arise either from retention of RNA by RNAP during termination or from rebinding of released transcripts, including processed RNAs.

### YifE binds a previously unrecognized regulatory site on RNA polymerase

YifE was enriched with RNAP only after in-cell crosslinking and was not resolved in cryo-EM reconstructions of endogenous RNAP. We therefore added recombinant YifE to purified endogenous RNAP, stabilized the complex with sulfo-SDA, and collected two cryo-EM datasets. Focused classification recovered YifE density in 20–24% of particles in each dataset. Combining 222,287 particles yielded a 2.9 Å reconstruction (**Figure 4A, Figure S9**). The structure revealed YifE bound to a previously uncharacterized surface of RpoB (**Figure 4A**). YifE binds a surface of RpoB that is distinct from the sites occupied by σ factors and known transcriptional regulators in available bacterial RNAP structures, identifying YifE as a member of a previously undescribed class of RNA polymerase-associated factors that target this surface.

**Figure 4.**
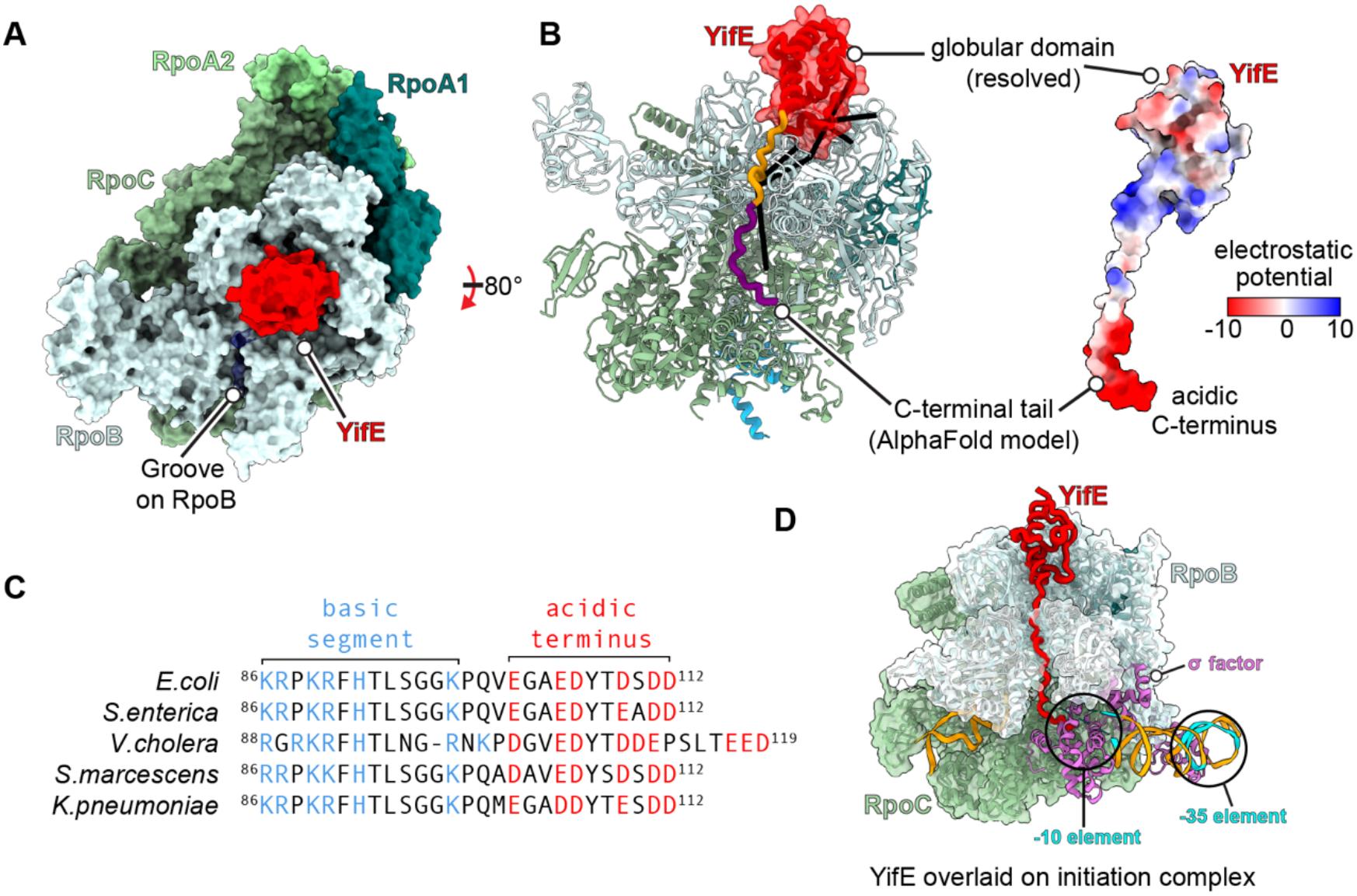
YifE binds an unrecognized RNAP surface and projects a conserved acidic tail toward the promoter elements. **(A)** Cryo-EM structure of the RNAP-YifE complex as a surface, with the resolved YifE anchoring domain in red on RpoB. RpoA1, RpoA2, RpoB and RpoC are colored individually. **(B)** The same complex rotated by 80° and drawn as a ribbon representation. The resolved YifE globular domain is shown as a red surface. The proximal portion of the C-terminal tail, positioned by AlphaFold prediction and supported by in situ crosslinking restraints, is shown in orange, whereas the distal low-confidence region of the AlphaFold model is shown in purple. Black dashed lines indicate crosslinks supporting placement of the proximal tail. Right, electrostatic surface representation of YifE showing the basic anchoring domain and the acidic C-terminal region, colored from negative (red) to positive (blue) according to the scale shown. **(C)** The YifE C-terminal tail across representative Enterobacteriaceae, residues 86–112 and 88–119 in Vibrio cholerae, showing a conserved basic region followed by a highly acidic C terminus. Residues are colored by electrostatic character, basic blue and acidic red. **(D)** Overlay of position of YifE in an initiation complex (PDB 8HKC). The anchoring domain binds RpoB while the predicted trajectory of the acidic tail extends toward the promoter-recognition surfaces adjacent to the σ-factor-bound −10 and −35 elements, circled in cyan. Promoter DNA is orange and σ-factor magenta.

The reconstruction resolved the globular YifE domain but not of the C-terminal tail (**Figure 4B,S9**). In the AlphaFold3 model, residues connecting the globular domain to residue 84 extend along a previously uncharacterized groove on the RpoB surface, a placement supported by in-cell crosslinking restraints (**Figure S10A**). Beyond residue 84, the sequence is highly conserved among Enterobacteriaceae and comprises a basic segment (residues 86–98) followed by a strongly acidic end (residues 102–112; **Figure 4B,C, S10A**). Consistent with this organization, electrostatic surface analysis revealed that RNAP binding buries much of the positively charged face of the globular domain while the acidic tail is fully exposed (**Figure S10A**). Superposition of the YifE–RNAP complex onto a transcription initiation complex positioned the acidic tail adjacent to the promoter-recognition element of the holoenzyme, including the surface used for recognition of the −10 promoter element (**Figure 4D**) but distant from the -35 element. In whole cells, YifE K98 of the tail crosslinked to RpoC K321 in the rudder which is consistent with this placement. This side chain lies about 6 Å from σ⁷⁰ region 2 and 9–10 Å from promoter DNA (PDBs 6OUL, 7C97). These observations suggest a model in which the globular domain anchors YifE to RpoB while the surface groove guides the flexible tail toward the promoter-recognition region. In this position, the acidic terminus could compete with promoter DNA for access to the −10 recognition surface but is too distant to directly contact the –35 recognition site, thereby influence productive promoter engagement through the – 10 region.

### The YifE acidic tail restricts initiation at genes with distinct −10 promoter elements

The modeled position of the YifE tail adjacent to the promoter-recognition region prompted us to ask how transcription responds to YifE loss. RNET-seq identified 441 genes with increased and 460 genes with decreased RNAP occupancy in ΔyifE cells (adjusted p < 0.05; **Figure 5A,B**; STAR Methods).

**Figure 5.**
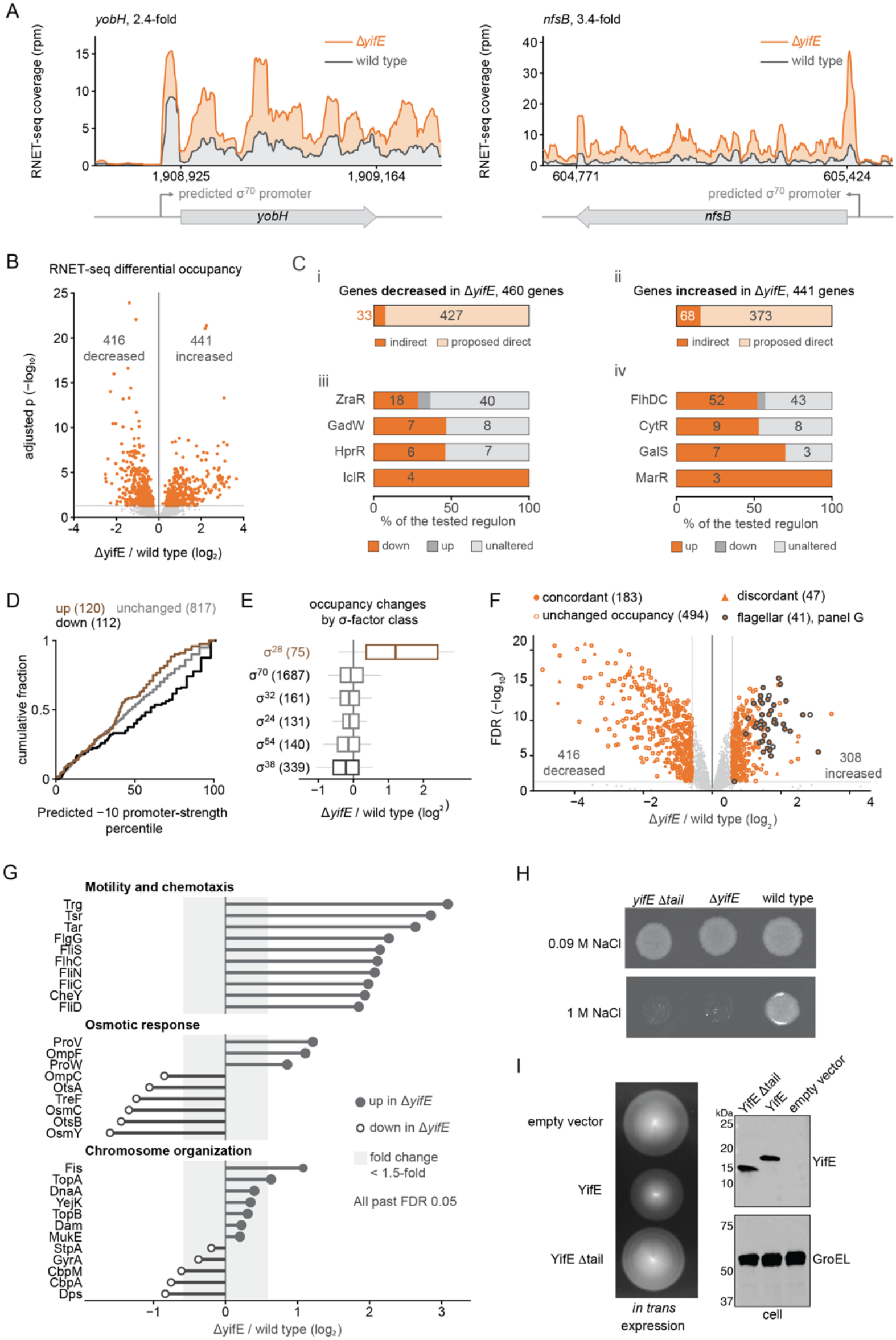
YifE restrains initiation at weak promoters, and its loss propagates into the proteome. **(A)** RNET-seq coverage at *yobH* and *nfsB*, averaged across seven wild-type and six Δ*yifE* libraries. Gene models and predicted σ^70^ promoters are shown below each trace. RNAP occupancy increased 2.4-fold at *yobH* and 3.4-fold at *nfsB* in Δ*yifE* cells (adjusted p = 1 × 10⁻⁴ and 5 × 10⁻⁵, respectively). **(B)** Volcano plot of RNAP occupancy changes across 4,368 genes in Δ*yifE* relative to wild type (adjusted p < 0.05). The deleted gene, *yifE*, is highlighted (log₂ fold change = −4.8, adjusted p = 3 × 10⁻⁴⁹). *rrfB* (log₂ fold change = +6.8) and *btsT* (log₂ fold change = -5.0) also fall outside the plotting limits. **(C)** Regulon enrichment among genes with decreased (i) or increased (ii) RNAP occupancy. iii) Of the 460 genes with decreased occupancy, 33 belonged to an annotated regulon whose regulator changed in the same direction and 427 remained unassigned. iv) Of the 441 genes with increased occupancy, 68 were assigned and 373 remained unassigned. For each enriched regulon, bars show members that changed in the direction of the regulon response (orange), changed in the opposite direction (dark gray), or showed no significant change (light gray) (Table S10A,B). **(D)** Cumulative distributions of −10-element strength for the 1,049 tested genes carrying a single σ^70 promoter. Genes are grouped according to occupancy changes in Δ*yifE*. Mean promoter-strength percentiles were 43.5, 48.2, and 55.9 for the increased, unchanged, and decreased groups, respectively (*p* = 0.001 for increased versus decreased genes). **(E)** Occupancy changes stratified by σ-factor class. Classes were assigned using RegulonDB promoter annotations for each transcription unit. Box plots log₂ fold changes in occupancy, *ΔYifE* vs Wild type. Boxes indicate the interquartile range, whiskers the 10th–90th percentiles, and the central line the median (Table S10C). **(F)** Volcano plot of protein abundance in ΔyifE versus wild-type cells measured by whole-cell proteomics. Dashed lines mark the 1.5-fold change and adjusted p = 0.05 cutoffs. Symbols compare protein abundance changes with RNAP occupancy changes measured by RNET-seq. Filled circles indicate concordant changes (183), filled triangles indicate discordant changes (47), and open circles indicate no significant occupancy change or no RNET-seq data (494). Black outlines identify flagellar and chemotaxis proteins. **(G)** Abundance changes in selected protein groups. Orange indicates increased abundance and black indicates decreased abundance (adjusted p < 0.05). Top, the 10 largest increases among 41 detected flagellar and chemotaxis proteins, all of which increased in abundance. Middle, osmotic-response proteins. Bottom, chromosome-organization proteins. **(H)** Salt sensitivity of Δ*yifE* cells. Growth of wild-type, Δ*yifE*, and YifE Δtail strains (deletion of residues 102-112) on medium containing 0.09 M or 1 M NaCl. Deletion of *yifE* confers salt sensitivity, and deletion of the YifE C-terminal tail phenocopies the null mutant. **(I)** Swimming motility of cells overexpressing N-terminally Myc-tagged YifE variants in trans. Full-length YifE inhibited swimming, whereas the tail-deletion variant had no detectable effect. Right, anti-Myc immunoblot of both variants with GroEL as the loading control.

We first examined whether the occupancy changes were concentrated in known transcriptional regulons using annotations from RegulonDB ^57^). The clearest example was FlhDC. Of its 100 tested targets, 52 gained occupancy in ΔyifE (52 of 100 tested regulon members, adjusted p = 2.5 × 10⁻²⁴). Targets of CytR, GalS, and MarR were also enriched among genes that gained occupancy, whereas targets of ZraR, IclR, GadW, and HprR were enriched among those that lost occupancy. Overall, only 68 of the 441 genes that gained occupancy and 33 of the 460 that lost occupancy belonged to an enriched regulon whose regulator gene changed in the same direction (**Figure 5C, Table S10A,B**).

We next compared the sequences of promoters associated with each response. We used position weight matrices to score the −10 and −35 elements of 1,916 annotated σ⁷⁰ promoters (STAR Methods). For the primary comparison, we used the 1,049 genes with a single annotated σ⁷⁰ promoter, so that each gene contributed one sequence. Genes that gained occupancy in Δ*yifE* contained significantly weaker −10 elements than genes that lost occupancy (mean promoter-strength percentiles of 44 and 56, respectively; p = 0.0015), whereas unchanged genes averaged the 48th percentile (**Figure 5D**). Genes with decreased occupancy also carried significantly stronger −10 elements than all remaining genes combined (p = 0.005). The gain-versus-loss difference persisted when we included all scored promoters of tested genes and permuted genes with their promoters kept together (p = 2 × 10⁻⁴). At the −35 element the trend was weaker and ran the other way, the genes that lost occupancy carrying the weaker elements (40.4 against 48.0 for gained and 48.5 for unchanged; adjusted p = 0.085 for the two elements tested; **Figure S10B**). The principal promoter feature associated with YifE responsiveness is therefore the −10 element.

Across individual genes, the correlation between −10 score and occupancy change was weak (Spearman ρ = −0.06, p = 0.045), indicating that promoter sequence alone explains only a small portion of the variance. Nevertheless, the promoter-strength bias remained evident after controlling for expression level and after restricting the analysis to σ⁷⁰-regulated genes.

σ³⁸-dependent genes were enriched among genes that lost occupancy in ΔyifE (76 of 339 σ³⁸ genes, p = 1 × 10⁻¹¹), whereas σ²⁸-dependent flagellar genes were strongly enriched among genes that gained occupancy (49 of 75 σ²⁸ genes, p = 6 × 10⁻³²) (**Figure 5E**, Table S10C). However, excluding both regulons did not eliminate the promoter-strength difference, with genes gaining occupancy remaining enriched for weaker −10 elements than genes losing occupancy (43rd versus 57th percentile, p = 0.001). Restricting the analysis to σ⁷⁰-regulated genes yielded a similar result (41st versus 52nd percentile, p = 0.02). Thus, the association between YifE responsiveness and −10-element strength cannot be explained by σ²⁸- or σ³⁸-mediated transcriptional programs.

The flagellar response also extended to protein abundance. All 41 flagellar and chemotaxis proteins detected by quantitative proteomics increased in Δ*yifE* cells, and 38 of their corresponding genes also gained RNAP occupancy in RNET-seq (**Figure 5F,G**). Proteins involved in DNA topology also changed in abundance. Levels of both relaxing topoisomerases increased, while GyrA abundance decreased (**Figure 5G**). Previous work linked YifE to chromosome organization near the origin of replication ^31,34^, and these changes raise the possibility that altered topoisomerase abundance contributes to the reported phenotype.

To test whether the C-terminal tail contributes to YifE function *in vivo*, we compared tail-deletion (residues 102-112) and null mutants. Deletion of the tail phenocopied the salt-sensitive phenotype of a Δ*yifE* strain (**Figure 5H**), demonstrating that the globular domain is insufficient for YifE function. Likewise, overexpression of full-length YifE produced a pronounced swimming motility defect (**Figure 5I**), whereas the tail-deleted protein had no detectable effect at comparable expression levels (**Figure 5I**). The tail is therefore required for both phenotypes. Together with the position of the tail near σ and the −10 recognition surface, these phenotypes are consistent with a model in which the tail influences promoter engagement.

## Discussion

By fixing molecular contacts *in vivo* and resolving endogenous RNAP assemblies, we identify and characterize two small proteins that appear to control access to nucleic-acid-binding surfaces between productive transcription states. YacL survived purification with RNAP, but copurification alone left its role unclear. Cryo-EM of endogenous RNAP showed that YacL and NusG occupy the same polymerase and revealed how β-strand complementation between them positions YacL across the paths of upstream DNA and emerging RNA (**Figure 2E–G**). These paths are already occupied in the elongation complexes typically used to study NusG ^44,52^.

Loss of YacL causes RNAP-associated RNA to accumulate at transcript 3′ ends, and NusG depletion suppresses these footprints in ΔyacL cells. Whether NusG remains in the complexes that accumulate without YacL or acts earlier in their formation remains open. Once upstream DNA vacates the YacL-binding site, YacL could limit rebinding of released transcripts or favor release of RNA retained by RNAP after termination. Either route could account for the sharp 3′ edges of the footprints (**Figure 6A**). The genetic interaction with RapA also links YacL to RNAP recycling. RapA uses ATP-dependent remodeling to release RNAP that persists on DNA after termination ^10,11,58^. Loss of YacL exacerbates the salt sensitivity of ΔrapA, consistent with the two factors making distinct contributions to polymerase reuse (**Figure 3G**).

**Figure 6.**
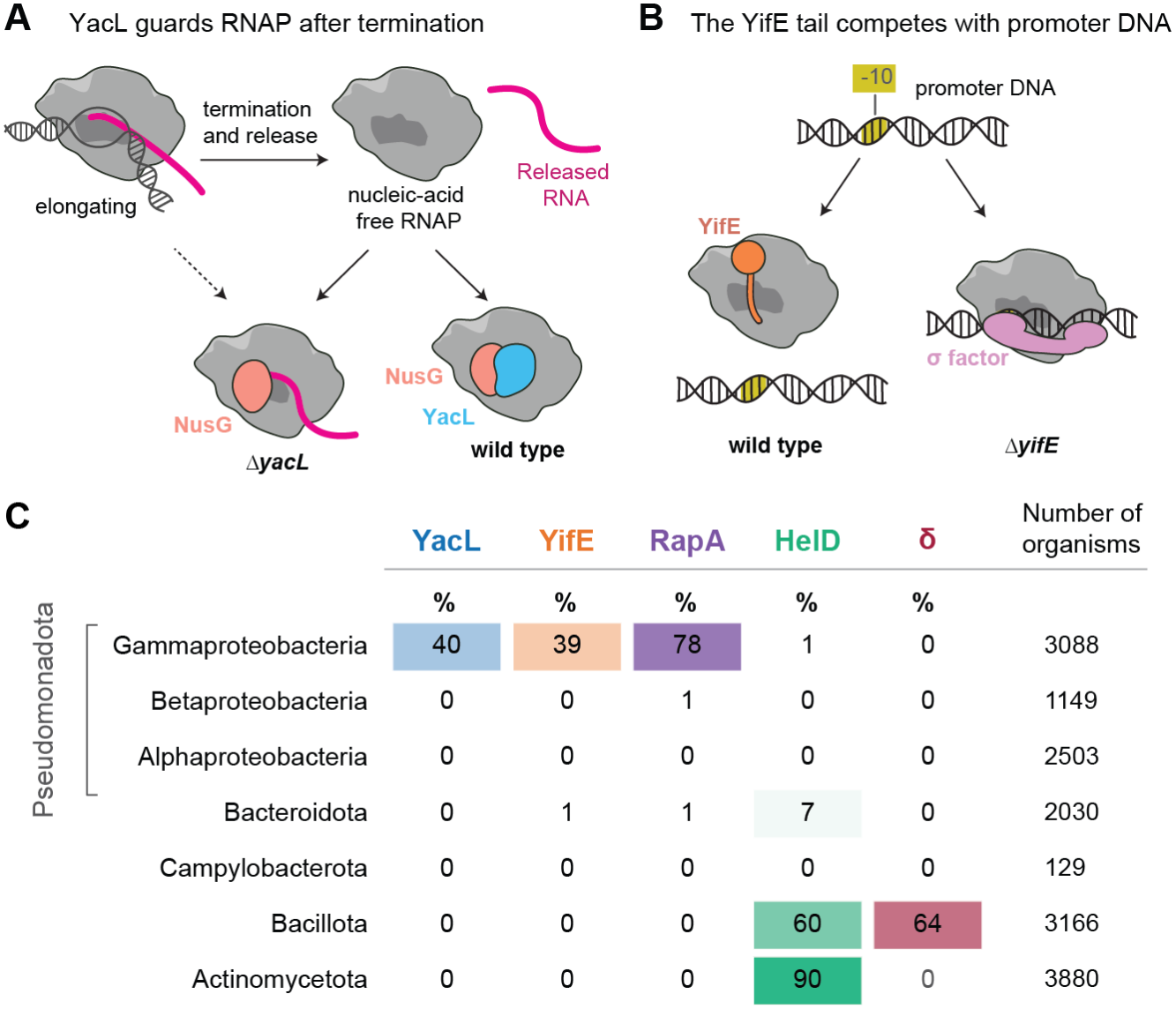
Models for YacL and YifE regulation of RNAP and the distribution of related activities across bacterial lineages. (A) The RNAP-RNA complexes that accumulate in ΔyacL cells could arise through RNA retention at termination (dashed arrow) or rebinding of released RNA (route through nucleic-acid-free RNAP). Once upstream DNA disengages, YacL can bind alongside NusG and occlude the RNA-exit path, potentially favoring release of retained or rebound RNA and limiting further rebinding. Accumulation in *ΔyacL* cells requires NusG, although its presence in the accumulated complex remains unresolved. (B) The YifE globular domain binds RpoB. In the model, its acidic tail extends toward the surface where σ recognizes the −10 promoter element (yellow), potentially limiting promoter DNA engagement. (C) Distribution of YacL, YifE, RapA, HelD, and the δ subunit across selected bacterial lineages. Values are the percentages of surveyed organisms in each lineage with an annotated homolog of each factor, rounded to the nearest whole percent. The final column gives the number of organisms surveyed.

For YifE, the difficulty was preserving the association itself. In both *S. enterica* and *E. coli*, YifE was enriched with RNAP only when we crosslinked intact cells before purification. Preserving that contact in cells guided reconstitution of the complex, which revealed that the globular domain of YifE docks on RpoB, away from sites of σ and known regulators. Although the C-terminal tail was unresolved by cryo-EM, in-cell crosslinks support the modeled path of its proximal segment along a groove on RpoB. This trajectory points the conserved acidic terminus toward the surface where σ recognizes the −10 promoter element (**Figures 4D** and **6B**), and one links K98 to RpoC K321, beside σ region 2 in holoenzyme. Genes that gained RNAP occupancy in Δ*yifE* had lower-scoring −10 elements on average than genes that lost occupancy. Deleting the tail reproduced the salt sensitivity of the null strain and abolished the swimming defect caused by YifE overexpression (**Figure 5H,I**). Together, these findings support a role for YifE in promoter engagement, with direct competition between its acidic tail and promoter DNA remaining a prediction of the structural model. The RNAP interaction may also help explain an observation in Yersinia pestis. Baillez and colleagues found that YifE occupied discrete promoters in cells, although purified YifE-bound DNA without detectable sequence specificity. Their bacterial two-hybrid assays detected no interaction with the RNAP subunits tested, including RpoB ^34^. Our findings in *E. coli* and *S. enterica* raise the possibility that association with RNAP contributes to YifE occupancy at particular promoters alongside its intrinsic DNA-binding activity.

The phenotypes of YacL and YifE deletions gave little indication that either protein might regulate access to RNAP’s nucleic-acid-binding surfaces. This helps explain why their roles remained unidentified even in such a well-studied enzyme. Similar regulators may have escaped notice in other well-studied molecular machines. Crosslinking in intact cells can capture interactions that are lost during purification. For partners that do copurify, structures of endogenous complexes can reveal how they bind together without prior knowledge of which proteins must be present to reconstitute the assembly.

### A general RNAP problem is solved by lineage-specific factors

YacL and YifE are concentrated within a few orders of Gammaproteobacteria, where they represent lineage-specific solutions to controlling RNAP access to nucleic-acid binding surfaces (**Figures 6C** and **S11**). Yet these factors are absent from major bacterial groups including Alphaproteobacteria, Betaproteobacteria, Bacteroidota, and Campylobacterota. The strongest parallel to YifE is the δ subunit of Bacillota, which combines an RNAP-binding domain with a flexible acidic tail, despite sharing no obvious sequence relationship ^13^. Together with the mutually exclusive distributions of the recycling factors HelD (in Bacillota and Actinomycetota) and RapA (in enterobacteria), this suggests that the need to shield, clear or occlude RNAP surfaces is widespread, whereas the proteins that solve this problem are evolutionarily diverse ^6,15^. We therefore suspect that many organisms encode functionally analogous regulators that remain undiscovered because they are unrelated in sequence to currently recognized RNAP recycling factors ^6^.

Other nucleic-acid enzymes may face a similar problem when product release exposes a DNA- or RNA-binding surface before the next substrate engages. By fixing interactions before cell disruption and resolving endogenous complexes rather than only reconstituted ones, *in situ* structural proteomics and structural studies of endogenous complexes provide a way to discover these hidden regulators without prior knowledge of their identity, sequence conservation, or mechanism.

### Limitations of this study

In situ crosslinking MS requires removal of growth media before addition of crosslinker. This limits our RNAP interactome to binders that remain in these conditions. Crosslinking MS is biased towards identifying the most abundant interactions, but as mass spectrometers improve for more sensitive detection, this limitation will be overcome. We have not determined whether Hfq and ProQ whose ligands are strongly over-represented among the sites, are part of the RNAP-RNA species that accumulates without YacL. NusG can only be depleted rather than mutated. Because the cryo-EM samples were nuclease-treated and chemically fixed, class proportions should be interpreted as reflecting the structural diversity of the assemblies rather than their precise relative abundance in cells. The YifE complex was reconstituted with excess protein and crosslinked, its affinity and *in vivo* occupancy are unknown, and its C-terminal tail is modeled with AlphaFold and crosslinks, not resolved in the cryo-EM. We have not identified a promoter feature that predicts the response to YifE. RNET-seq provides a nucleotide-resolution snapshot of transcriptionally engaged RNAP, so changes in footprint abundance cannot distinguish altered polymerase recruitment from changes in elongation dynamics or pausing.

## Supporting information

Tabl_S5

## Resource availability

### Lead contact

Requests for resources and further information should be directed to, and will be fulfilled by, the lead contact, Francis J. O’Reilly.

### Materials availability

Materials are available upon request.

### Data and code availability

Proteomics datasets have been uploaded to PRIDE and JPost and their accession numbers can be found in the Key Resources Table. All data are available upon request. Cryo-EM reconstructions and atomic models for RNAP core (EMD-90081; PDB 40GO), RNAP initiation complex (EMD-90084), RNAP-YacL-NusG complex (EMD-90082; PDB 40GP) and RNAP-YifE complex (EMD-90083; PDB 40GQ) have been deposited in the Electron Microscopy Data Bank and Protein Data Bank, respectively.

## Acknowledgements

We thank Dr. Hadeer Elhabashy for access to their custom PDB-search scripts that enabled relevant analyses. Manuscript edits and verification were done with Anthropic tools with help from David Garfield. We thank Kelly Hughes and Samuel Wagner for providing *Salmonella* strains. This research was supported, in part, by the Intramural Research Program of the National Institutes of Health, National Cancer Institute. S.M.L., and F.J.O. acknowledge funding from the American Lebanese Syrian Associated Charities.

## Author Contributions

O.J.B and A.M.C. performed conceptualization, data curation, formal analysis, investigation, methodology, visualization, and writing. A.Y., K.A.L., K.A-Y., T.G., J.C.D., M.B., L.L. and K.L. performed investigation and methodology. M.K., S.M.L., and F.J.O. performed conceptualization, formal analysis, methodology, visualization, funding acquisition, project administration, resources, supervision, and writing.

## Declaration of generative AI and AI-assisted technologies in the manuscript preparation process

During the preparation of this work the authors used Claude (Anthropic) to obtain a critical pre-submission review, to check the internal consistency of numbers, figures and references. Claude was used in condensing text in the manuscript. ChatGPT and Claude were used throughout to assist in generating scripts for analysis and visualization. After using these tools, the authors reviewed and edited the content and take full responsibility for the content of the published article.

## Resources table

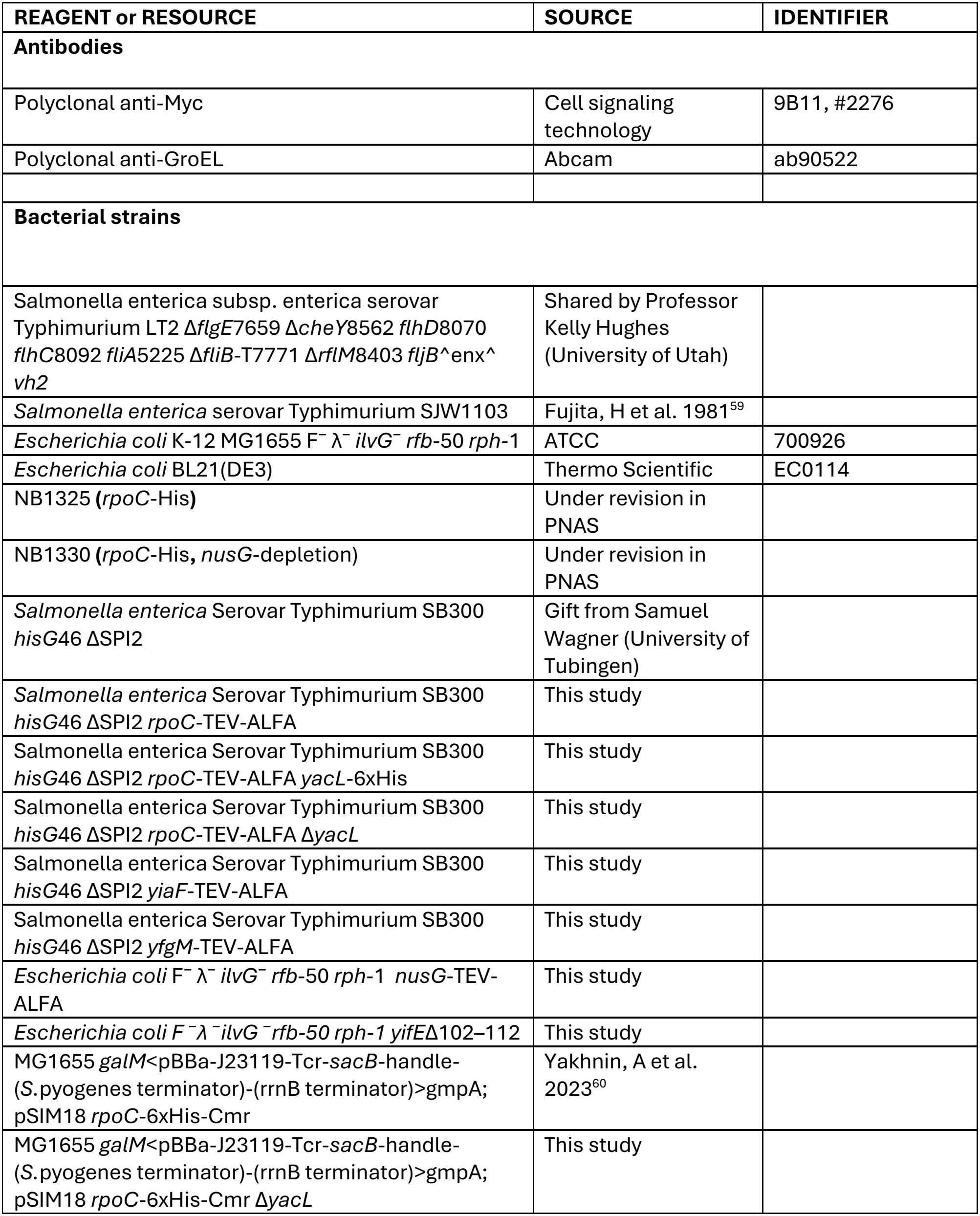
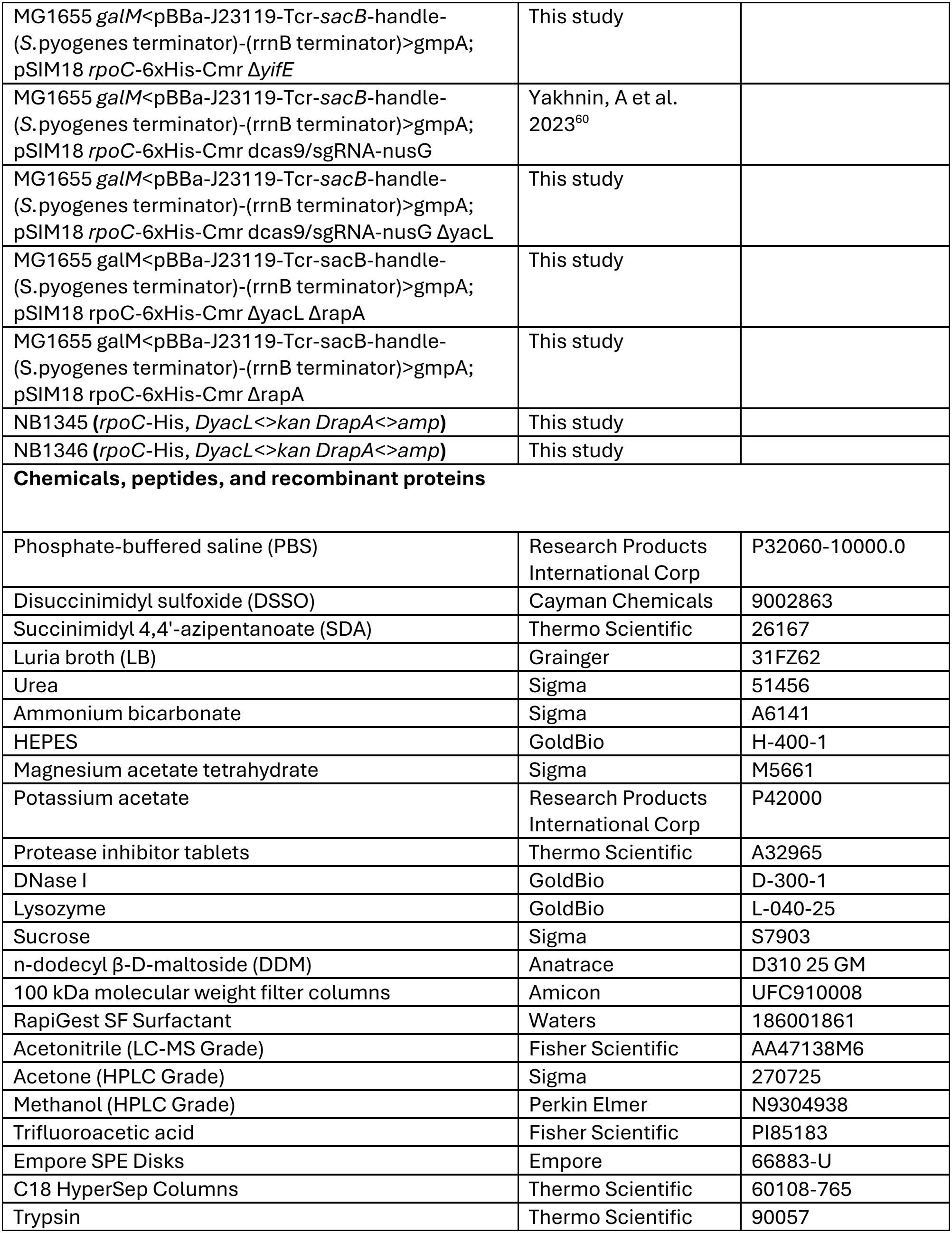
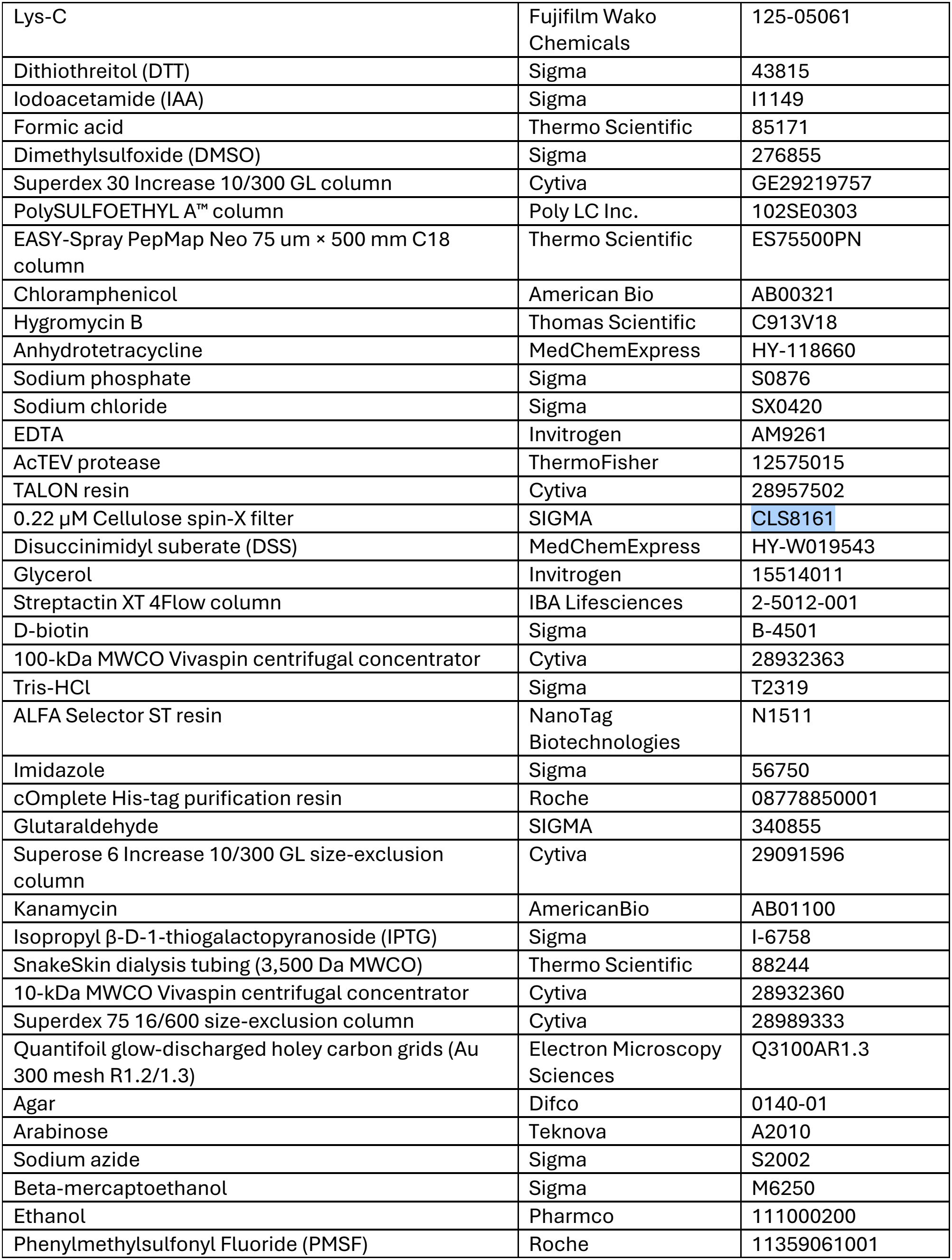
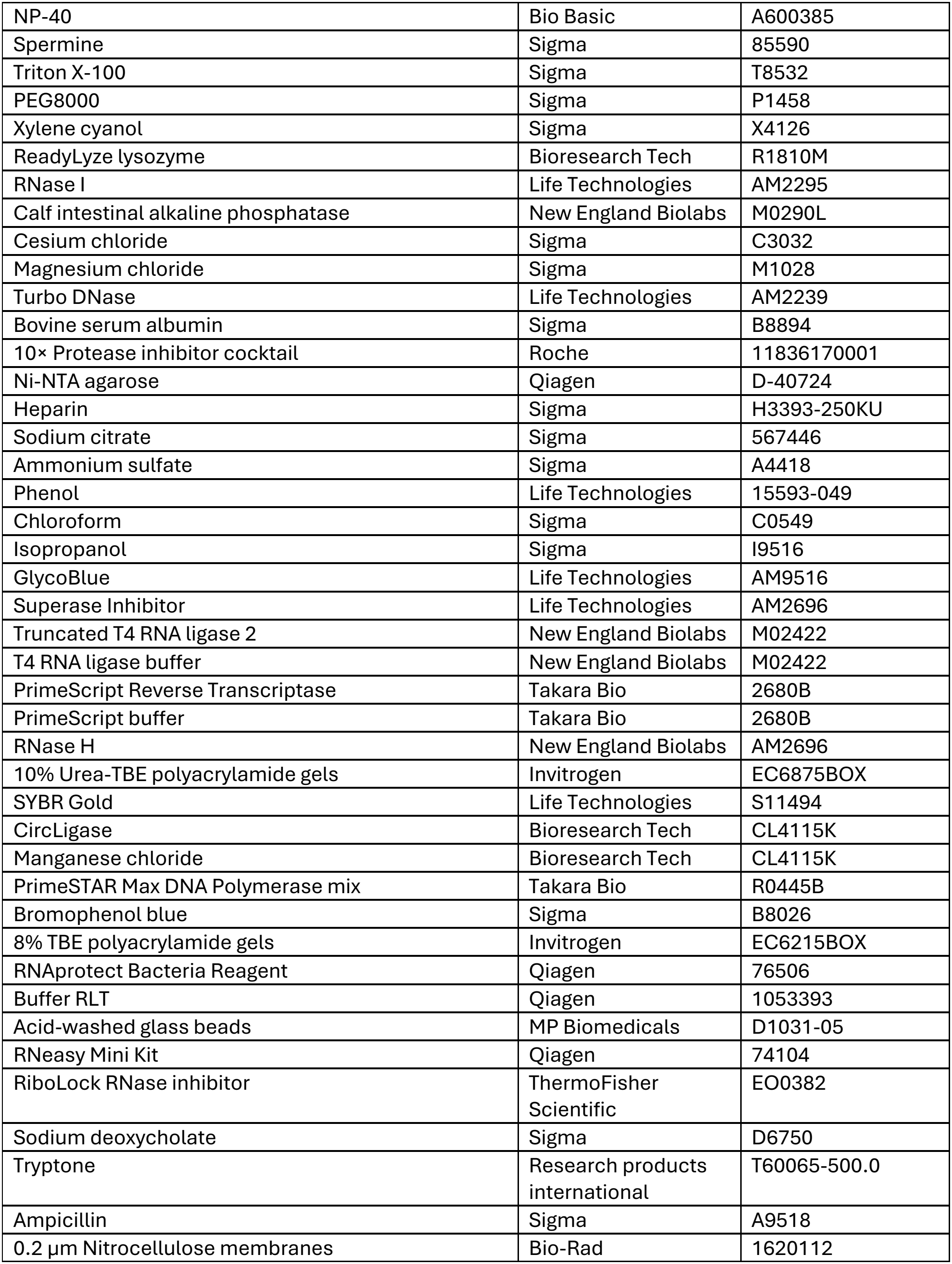
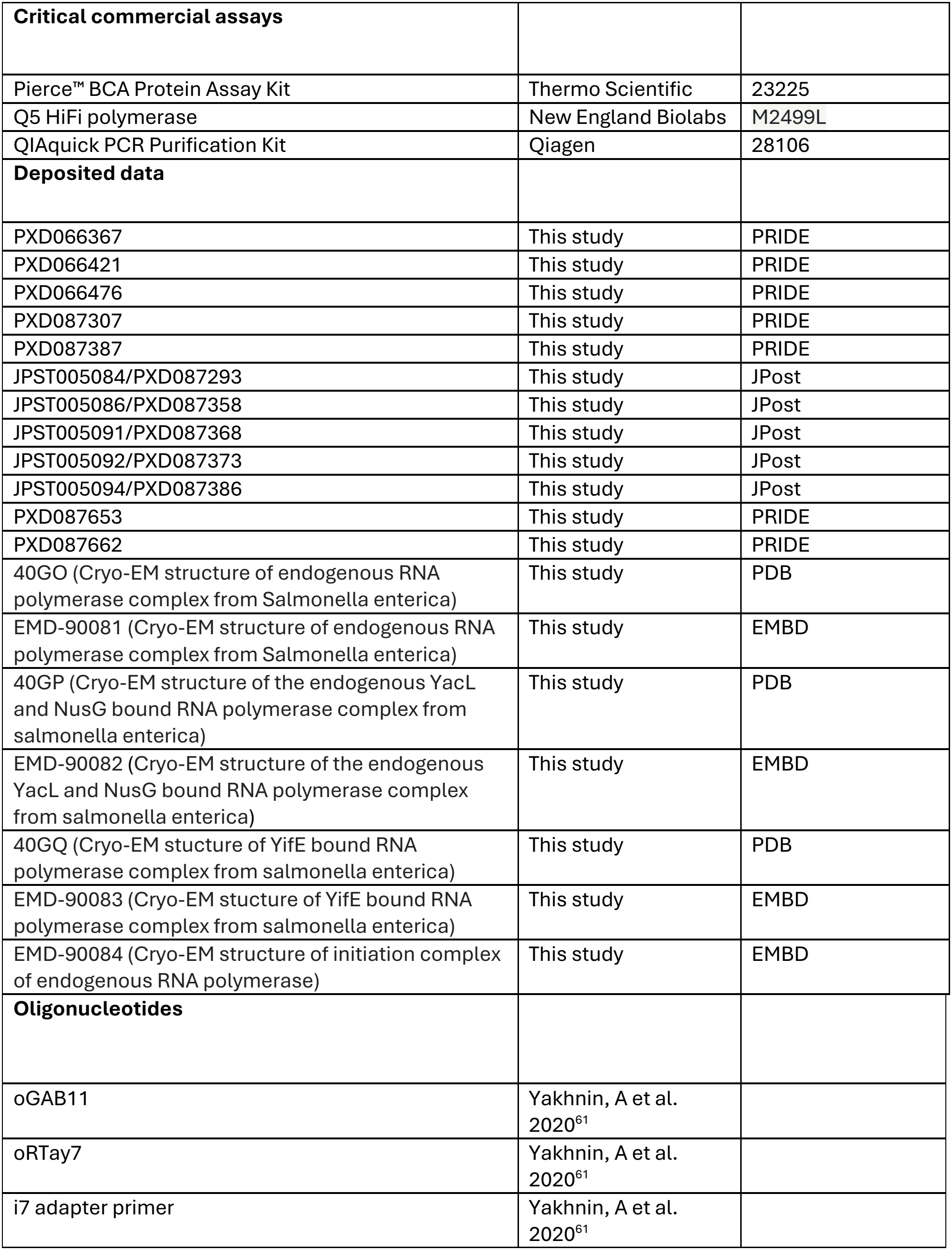
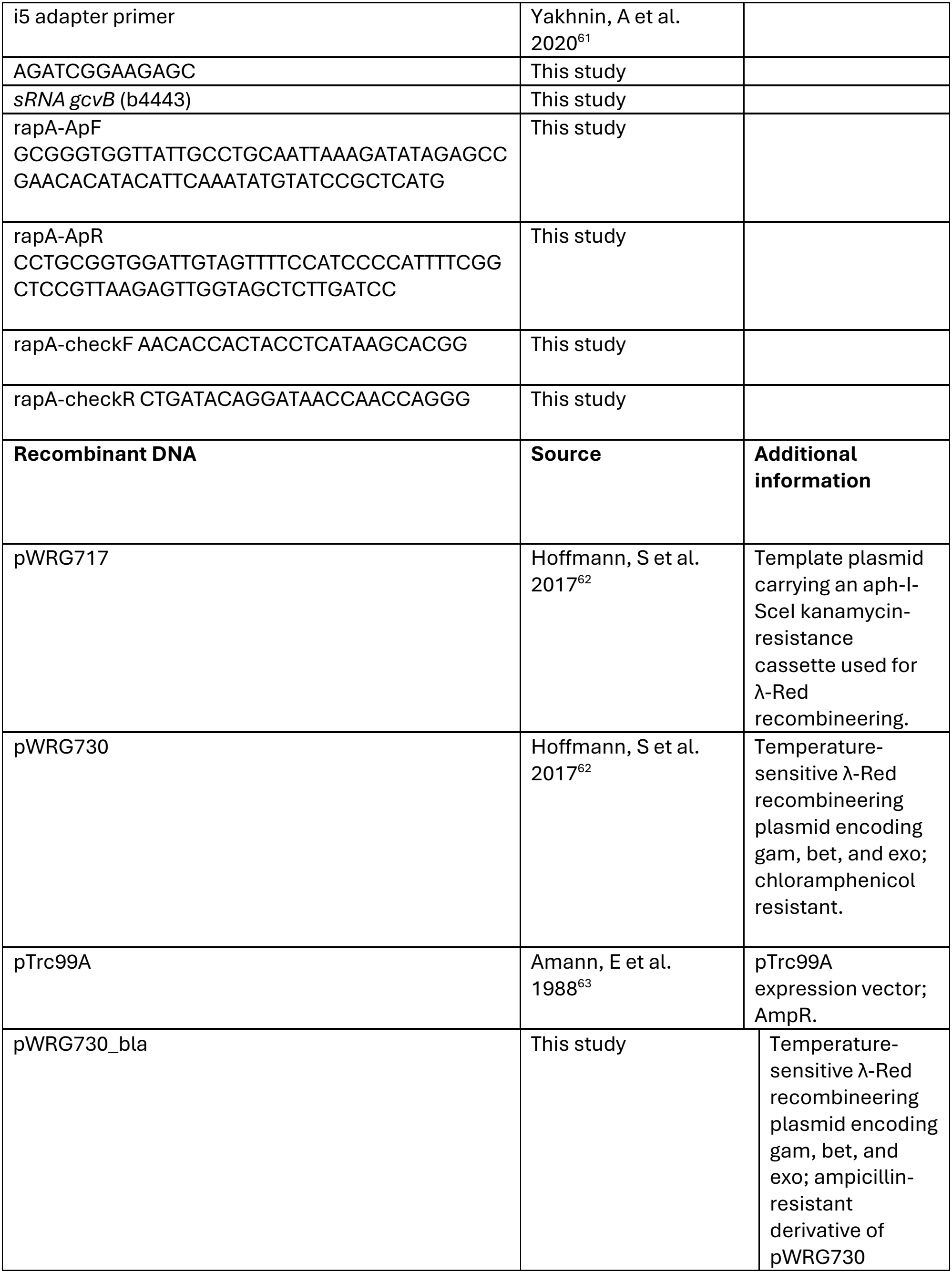
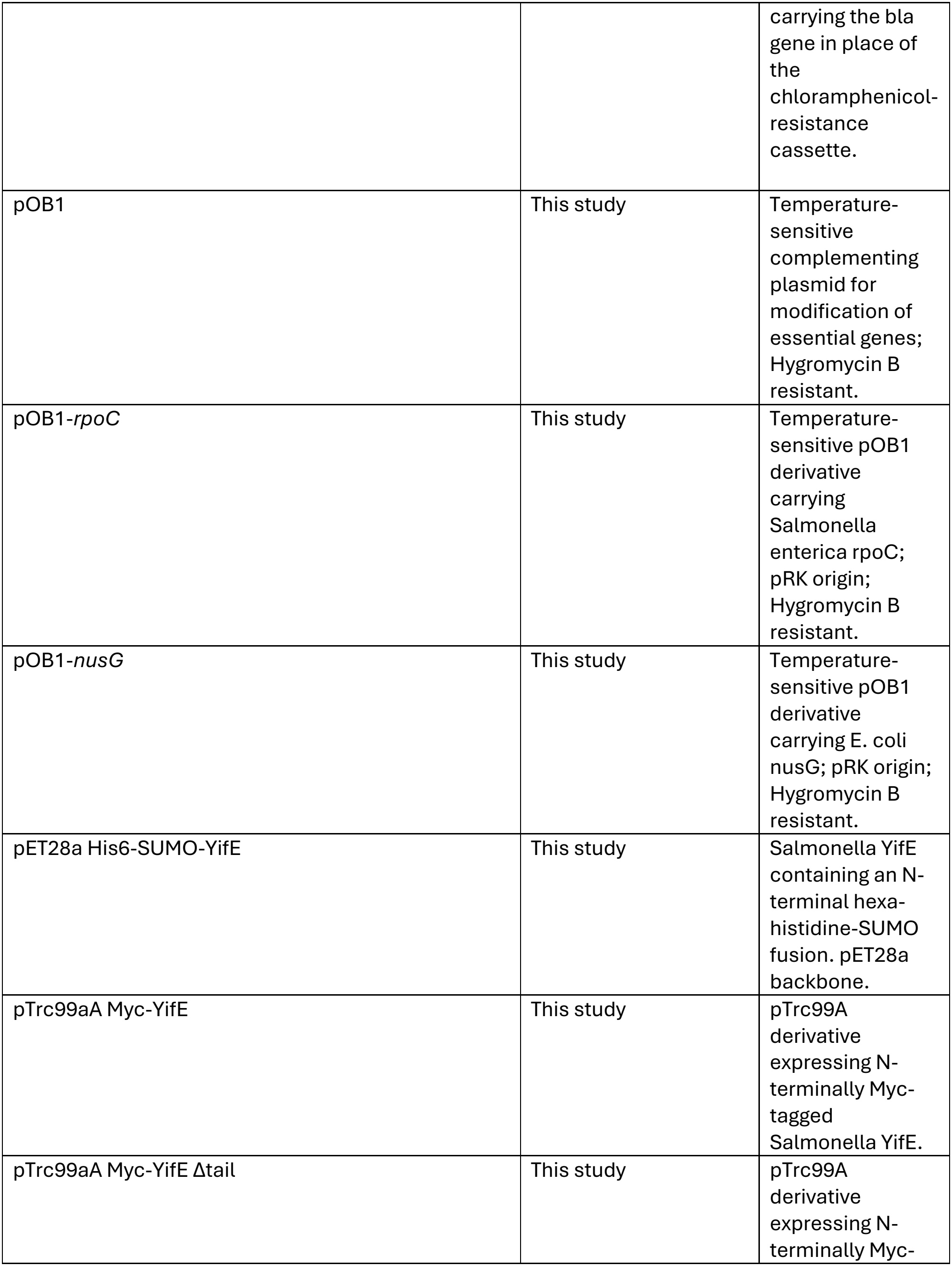
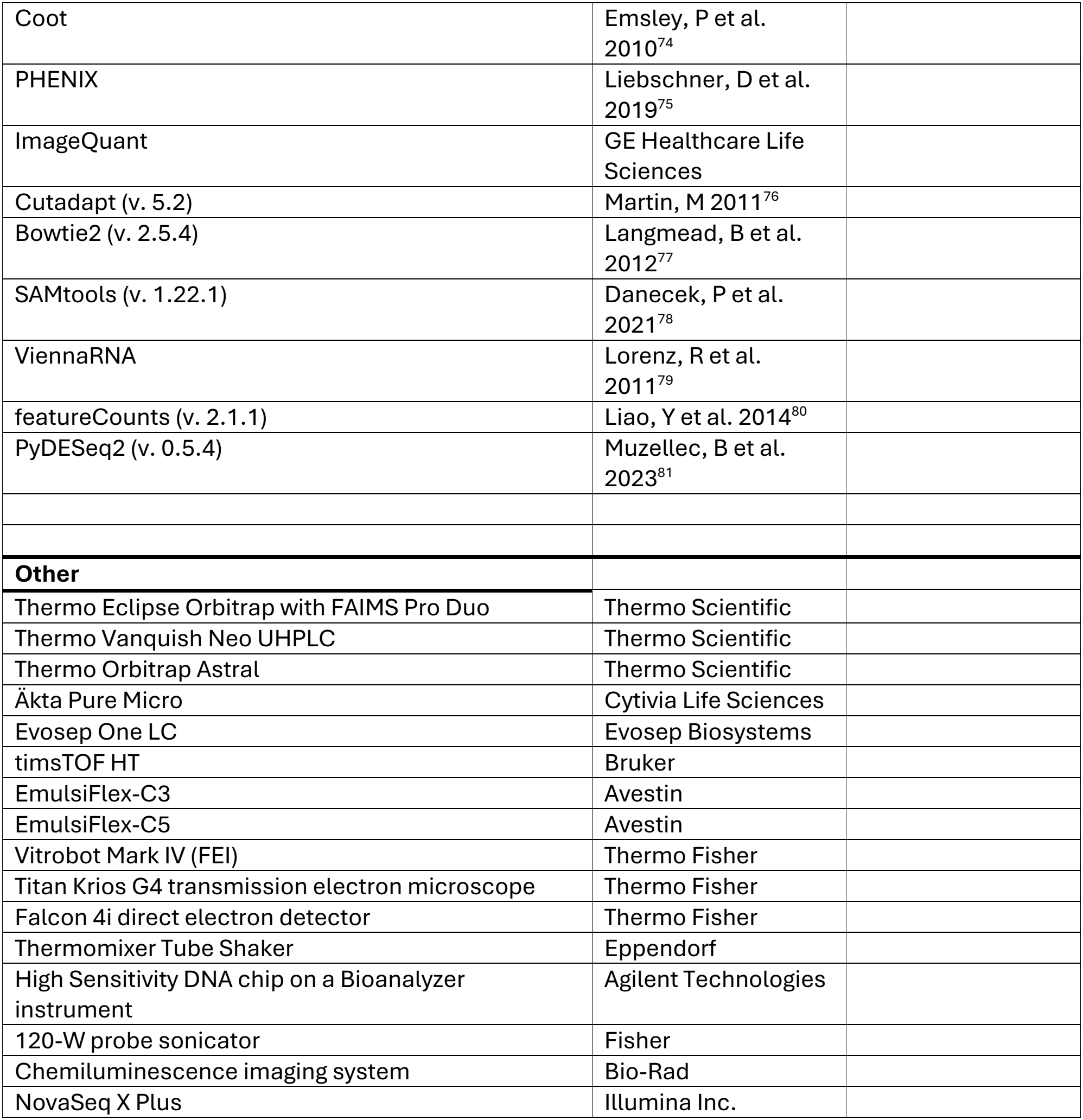

## Methods

### Bacterial strains

*Salmonella enterica* subsp. *enterica* serovar Typhimurium LT2 (kind gift of Prof. K. Hughes, University of Utah), *Salmonella enterica* serovar Typhimurium SJW1103, and *Escherichia coli* K-12 MG1655 (ATCC 700926) were used in this study. Additional derivatives, including chromosomally tagged, deletion, and depletion strains, were generated as described below. All strains used in this study are listed in Key Resources Table. Strains used for RNET-seq analyses were derivatives of NB1325 (*rpoC*-His) or NB1330 (*rpoC*-His, *nusG*-depletion), as indicated throughout the text and figure legends.

### Chromosomal modifications

Chromosomal gene deletions and insertion of ALFA-^50^, His6-, or Twin-Strep-tags ^82^ were performed using λ-Red recombineering based on pWRG717 and pWRG730 as described previously.^62^ Modifications of essential genes were performed using a pOB1-based strategy. For modification of the NB1325 and NB1330 strains, a modified derivative of pWRG730 carrying the *bla* gene encoding ampicillin resistance in place of the chloramphenicol resistance cassette was used to facilitate recombineering in chloramphenicol-resistant backgrounds (here named pWRG730_bla). Briefly, aph-I-SceI kanamycin-resistance cassettes were amplified from pWRG717 using primers carrying homology arms to the target locus. For modification of essential genes, *S. enterica* STM3441 ΔSPI2 strains carrying pWRG730 and pOB1 containing wild-type *rpoC* were grown in low-salt LB containing chloramphenicol (10 μg/mL) and hygromycin B (100 μg/mL) at 30°C to OD_600_ 0.4-0.6. λ-Red recombinase expression was induced by incubation at 42°C for 13 min followed by cooling on ice for 20 min. Electrocompetent cells were prepared by repeated washing in ice-cold water and electroporated with PCR products containing the desired modification. Recombinants were selected using the appropriate antibiotic combinations and confirmed by colony PCR and DNA sequencing. Temperature-sensitive plasmids were cured by overnight incubation at 42°C. For tagging of *rpoC*, a second recombination step introduced either a Twin-Strep or ALFA tag together with approximately 400 bp of flanking sequence. For non-essential loci, the same strategy was used without the pOB1 plasmid and without hygromycin B supplementation.

### Biomass production for whole-cell crosslinking

*Salmonella enterica* subsp. *enterica* serovar Typhimurium LT2 was grown overnight in 50 mL LB at 37°C with shaking. Overnight cultures were diluted into fresh LB to an OD_600_ of 0.025 and grown at 37°C with shaking to an OD_600_ of approximately 0.8. Cells were harvested by centrifugation at 4,000 × *g* for 15 min at 4°C. Supernatants were discarded and cell pellets were used for subsequent crosslinking and fractionation experiments.

### In-cell *S. enterica* DSSO crosslinking and proteome fractionation for whole cell proteome analysis

The following procedures were performed at 4°C unless otherwise stated. Cells were resuspended in cold PBS to achieve a concentration of 10 mg/mL of cells in a 50 mL conical. A 2x PBS stock solution of DSSO (2-8 mM final) was added and tubes were rotated at 20°C for 30 min. Crosslinking was quenched with addition of ammonium bicarbonate (50 mM final as a water stock) with rotation at RT for 20 minutes. Samples were then spun at 4,000 × *g* for 10 minutes and the supernatant was removed. The resulting pellet was resuspended in 50mL of cold Tico buffer (20 mM HEPES, 6 mM magnesium acetate, 30 mM potassium acetate, pH 7.6) with protease inhibitor, DNase, and lysozyme and rotated for 30 minutes. Cells were Dounce homogenized before being diluted with another 50mL of cold lysis buffer and lysed using an EmulsiFlex-C3 (Avestin, five passes at 15,000-20,000 psi). The resulting lysate was spun at 24,000xG for 20 minutes to yield pellet (‘Debris’) and supernatant. This supernatant was spun at 180,000xG for 16 hours as 3 mL solutions underlaid with 2 mL of Tico buffer containing 32% sucrose to yield pellets that were subsequently combined for digestion (‘Ribosome’). The resulting supernatants from this spin were combined and further clarified via centrifugation at 200,000xG for 90 minutes to yield supernatant (‘Soluble’) and pellet. This pellet was resuspended in cold Tico buffer to achieve a concentration of 8 mL/g and was Dounce homogenized to remove lumps. 1 mL of 10% DDM per gram of pellet was added to this solution and sample was agitated for two hours before being spun at 100,000xG for 30 minutes to yield pellet (‘Detergent Insoluble’) and supernatant (‘Membrane’).

The ‘Soluble’ fraction was concentrated using 100 kDa MWCO columns (Amicon) and spinning at 4,000xG for 20 minutes with intermittent inversion. The ‘Debris’ pellet was resuspended in 8 M urea with 100 mM ammonium bicarbonate and spun at 15,000xG for one minute and the supernatant was discarded. The resulting pellet was resuspended in 0.1% RapiGest and sonicated for one minute to yield the supernatant (‘Debris’). All fractions (except ‘Ribosome’) were precipitated with acetone (4x volume) for one hour at -20°C. Proteins were then spun at 15,000xG for 10 minutes and acetone was removed; protein pellets were allowed to air-dry before proceeding with LC-MS preparation.

### Offline peptide fractionation

Dried peptides were resuspended in 30% acetonitrile with 0.1% TFA, vortexed, and sonicated for one minute before injecting onto a Superdex 30 Increase 3.2/300 column (Cytiva) with a 20 µL injection loop using an Äkta pure micro system and eluting peptides at 4 °C as previously described ^83,84^. The resulting eluates were combined (depending on amount of material, typically every two fractions, or at least 50 µg) and strong cation exchange was used to enrich for crosslinked peptides as previously described ^23^.

### Preparation of crosslinked peptides for LC-MS or for further fractionation

Proteins were resuspended in an 8 M urea with 100 mM ammonium bicarbonate solution. A BCA assay was used to determine protein concentration, and samples were diluted to 1 mg/mL. For the DSSO-crosslinked samples, proteins were here incubated with Lys-C (1:200 protease:protein) for 4 hours at RT. Proteins were then reduced with dithiothreitol (“DTT”, 5 mM) for 30 minutes at RT with shaking. Solutions were incubated with iodoacetamide (15 mM) for 20 minutes at RT in the dark. Reactions were quenched with addition of DTT (5 mM) and urea concentration was diluted to < 1.5 M through addition of 100 mM ammonium bicarbonate. Samples were incubated with trypsin (1:20 protease:protein) overnight at 30 °C with shaking. The ‘Debris’ sample was incubated at 37 °C.

The following day, samples were acidified with addition of 10% TFA to pH 3 and a C18 StageTip ^85^ clean-up was performed for samples with < 100 µg of protein; for samples that had more protein, C18 clean-up was performed using a C18 HyperSep column. Stage tips were made in-house using Empore SPE Disks by packing three C18 pieces on top of one another in a 200 µL pipette tip. Stage tips were activated using 20 µL of methanol, and the methanol was washed out twice using 20 µL of 80% acetonitrile followed by 2 more washes of 0.1% TFA. All samples were loaded onto the stage tips and washed twice with 20 µL of 0.1% TFA. To elute samples from still-wet stage-tips, two elutions of 10 µL of 80% acetonitrile were performed. To elute samples from the dry stage tips, 10 µL of methanol was pushed almost all the way through the stage tip followed by two elutions of 10 µL of 80% acetonitrile, with the first elution pushed almost all the way through and the second all the way to complete dryness. Eluted peptides were collected in protein LoBind tubes and dried *in vacuo*. Stage tips were never allowed to go to full dryness unless storing washed, loaded sample at -20 °C.

### Crosslinking LC-MS data acquisition

Dried peptides were resuspended in 10 µL of 1.6% acetonitrile with 0.1% formic acid, vortexed, and sonicated for one minute before injecting 1 ug of peptide sample onto the Thermo Eclipse Orbitrap coupled to a Vanquish Neo HPLC system. Peptides were ionized using an EASY-Spray source and eluted over an EASY-Spray PepMap Neo 75 µm x 500 mm C18 column with LC-MS quality water or acetonitrile with 0.1% formic acid (mobile A and B, respectively) with the following gradients (%B): early peptide size-exclusion samples: 300 nL/min flow rate, 0-1 min. (1.6%), 1-10 min. (1.6 to 17.6%), 10-87 min. (17.6 to 32.0%), 87-92.5 min. (32.0 to 44.0%), 92.5-95 min. (44.0 to 76.0%), 400 nL/min flow rate, 95-100 min. (76.0%); middle peptide size-exclusion samples: 300 nL/min flow rate, 0-1 min. (1.6%), 1-10 min. (1.6 to 10.4%), 10-87 min. (10.4 to 32.8%), 87-92.5 min. (32.8 to 44.0%), 92.5-95 min. (44.0 to 76.0%), 400 nL/min flow rate, 95-100 min. (76.0%); late peptide size-exclusion samples: 300 nL/min flow rate, 0-1 min. (1.6%), 1-10 min. (1.6 to 7.2%), 10-87 min. (7.2 to 25.6%), 87-92.5 min. (25.6 to 44.0%), 92.5-95 min. (44.0 to 76.0%), 400 nL/min flow rate, 95-100 min. (76.0%).

Peptides were analyzed using the following MS global parameters: method duration of 95 minutes, infusion mode – liquid chromatography, expected LC peak widths – 30s, advanced peak determination checked, default charge state of 2, EASY-IC internal mass calibration, NSI ion source, static spray voltage at 2000 V in positive mode, static gas mode with a sweep gas setting of 2 and ITT temperature of 280°C. Samples were collected using the following shared scan parameters: Duty-cycle of 3 seconds, MS-OT at 240k resolution, normal mass range, quadrupole isolation checked, scan range of 380-2000, RF lens of 35%, a custom AGC target of 150% with a max injection time of 100 ms, 1 microscan in profile mode at positive polarity with a source fragmentation of 10 V, EASY-IC checked; subbranch MIPS – peptide; subbranch intensity – 2.5e4, subbranch charge state 3-7, subbranch dynamic exclusion of 1 time after 30 seconds with a mass tolerance of 10 ppm, exclude isotopes and dependent scan on single charge state checked; subbranch priority 1: subbranch A: charge state – 4, precursor selection range – 380-1800, subbranch B: charge state – 5, precursor selection range – 380-1350, subbranch C: charge state – 6-7, precursor selection range – 380-1000; rejoined subbranch: sort by intensity – most intense, subbranch ddMS2 OT HCD: isolation mode – quadrupole with a window of 1.4 m/z, stepped HCD (normalized) of 18, 26, and 30, detector type – orbitrap at 60k resolution from 150-2000 m/z, AGC target of 750% with a max injection time of 150 ms, 1 microscan, centroid data. Subbranch priority 2: subbranch: charge state – 3, precursor selection range – 380-2000, subbranch: sort by intensity – most intense, subbranch ddMS2 OT HCD: isolation mode – quadrupole with a window of 1.4 m/z, stepped HCD (normalized) of 18, 26, and 30, detector type – orbitrap at 60k resolution from 150-2000 m/z, AGC target of 750% with a max injection time of 150 ms, 1 microscan, centroid data.

Samples that contained at least 2 ug of peptides were subjected to multiple injections onto the MS using the above method with FAIMS at standard resolution at the following CVs (listed by priority): -55, -45/-65, and/or -40/-70. Alternatively, samples were acquired using the same method but with a narrowed MS1 precursor selection window of 650-905 m/z.

### Open Modification Search

FragPipe (https://github.com/Nesvilab/FragPipe, v. 21.1) was used in conjunction with MSFragger (v. 4.0), IonQuant (v. 1.10.12), Philosopher (v. 5.1.0), DIA-NN (v. 1.8.2_beta_8), and Python (v. 3.9.13) ^66-68^. ‘Open’^86^ workflow was loaded and run against selected raw files using the selected proteome database with reverse sequence incorporated by FragPipe.

### Database generation for DSSO search

The FASTA file used for *Salmonella enterica subsp. enterica serovar Typhimurium LT2* (taxonomy ID: 99287) was downloaded from UniProt. Protein identifications were generated using the FragPipe ‘HeLa’ workflow to search against raw files from the unenriched protein sample using this *S. enterica* database. Proteins were then filtered for at least 3 total combined spectral counts. For the RNA polymerase and ribosome SDA samples, the ‘HeLa’ workflow with MS1 Quant with top 3 N ions was enabled and proteins were filtered for an intensity of at least 1E7. Fasta files were generated by taking this list of protein UniProt IDs and mapping the proteins using UniProt’s online ID mapping tool.

### Crosslinked peptide identification workflow for DSSO

Raw files were processed using the preprocessing workflow described by the Rappsilber lab (https://github.com/Rappsilber-Laboratory/preprocessing). xiSEARCH^64^ (https://github.com/Rappsilber-Laboratory/XiSearch, v. 1.8) was used to perform the crosslinked peptide search. Recalibrated mgf files were searched against a fasta file of the select protein using the following global parameters: MS1 accuracy = 2 ppm; MS2 accuracy = 5 ppm; enzyme = trypsin, allowing up to three missed cleavages and two missing monoisotopic peaks; cross-linker = DSSO, with an assumed NHS-ester reaction specificity for lysines, serines, threonines, tyrosines, and protein N-termini (respectively prioritized as follows: 0, 0.2, 0.2, 0.2, 0; 158.0037648) with modifications for crosslinked peptides (“NH2”, 17.026549105; “loop”, 0); fixed modifications = cysteine carbamidomethylation (C, 160.03065, “Ccm”); variable modifications = methionine oxidation (M, 147.035395, “Mox”), hydrolyzed DSSO (K, 176.0143295); linear modifications = hydrolyzed DSSO (S/T/Y, 176.0143295) and deamidation (N, 0.984016). MS cleavage of DSSO cross-links was considered during searches (103.9932001 “S”, 85.9826354 “T”, 54.0105647 “A”).

After the search finished, peptide spectral matches were filtered for at least 1 doublet found and 3 total fragments for both peptides 1 and 2 (DSSO). Separately, custom scripts were used to filter for CSMs that contained at least 1 doublet from either peptide (DSSO). These filtered lists were imported along with the xiSEARCH config file and the fasta into xiFDR^65^ (https://github.com/Rappsilber-Laboratory/xiFDR, v. 2.3.2) and run with the following parameters: complete FDR selected, PSM: 100, Peptide Pair: 100, Protein Group: 100, Residue Pairs: 5, Protein Pairs: 2, min. pep. length of 5, no consecutive selected, boost separately selected, boost selected: protein pairs with 4 steps, ‘Betweens’ selected. The resulting mzid and csv files were exported and the mzid/CSM, mgf, and fasta files were uploaded to xiVIEW (https://github.com/Rappsilber-Laboratory/xiview) to visualize and aggregate DSSO crosslinking data over the five proteome fractions.

### AlphaFold model predictions

AlphaFold2-Multimer^47^ (v. 2.3.2) generated predicted protein-interaction structural models. Predictions were performed on one of the following nodes: Intel Xeon Gold 6150 processors (2.70 GHz) coupled to Nvidia P100 GPUs or Intel Xeon Gold 6242R or 6254 processors (3.10 GHz) coupled to Nvidia V100 GPUs. The following command-line statements were used for each search: model_preset=multimer, num_multimer_predictions_per_model=1, max_template_date=2020-05-14, and use_gpu_relax=true. Custom python scripts were utilized to generate PAE plots and to extract relevant model metrics. 675 binary protein pairs supported by the *S. enterica* DSSO crosslinking mass spectrometry dataset were screened using AlphaFold 3^48^ (AF3) run in a *S. enterica* container on a GPU cluster. Full-length sequences were obtained from the UniProt *Salmonella typhimurium* LT2 proteome (UP000001014; taxon identifier 99287), and each pair was modelled with one copy of each protein. Each job contained two protein chains, A and B, and used one random seed (seed 1), generating five structural samples per completed pair. Prediction outputs were analyzed with custom scripts. For each pair, ipTM scores were averaged across the top-3-scoring predictions. Custom scripts were used to map 3D distances of crosslinks on AF2 structures and determine whether at least three models had DSSO crosslinks within 30 Å in regions with a PAE of 15 Å.

### Protein-pair search against the PDB

Custom scripts were used to search protein pairs against the PDB (https://github.com/ElhabashyLab/3DPPIfinder). The BLAST search was performed with an “EVALUE”" of “1e-5” and an “IDENTITY_CUTOFF" of 40. For interface detection, “DISTANCE_CUTOFF" and “MIN_CONTACTS" were both set to 10.

### *In situ* crosslinking and purification of endogenous complexes for PhIX-MS

*S. enterica* strains (*yiaF*-TEV-ALFA, *yfgM*-TEV-ALFA, *rpoC*-TEV-ALFA, and Δ*yacL*-*rpoC*-TEV-ALFA) or *E. coli* strains (*nusG*-TEV-ALFA) were grown overnight in LB medium at 37°C with shaking. Overnight cultures were used to inoculate into LB medium at a 1:100 dilution and grown at 37°C with shaking to OD_600_ = 1.0. For membrane-associated targets (YiaF and YfgM), 12 L of culture were grown for each affinity-purification. For cytoplasmic targets (RpoC and NusG), 1 L of culture was grown for each affinity-purification experiment. Cells were harvested by centrifugation (4,000 × *g*, 15 min, 4°C), washed twice in PBS and resuspended at 50 mg of cell per ml of PBS. Cells were incubated with SDA crosslinker (8.8 mM; 2 mg/mL final concentration) for 20 min at room temperature in the dark. Excess crosslinker was quenched by addition of Tris.HCl (pH 7.4) to a final concentration of 50 mM and incubated for a further 5 min. Cells were subsequently irradiated with 365-nm UV light for 10 s using an LED Cube 100 IC chamber paired with an LED Spot 100 HP IC lamp (Hönle UV Technology) to activate the diazirine group. Cells were harvested by centrifugation and stored at −20°C until purification.

Cell pellets were thawed in ice water and resuspended in PBS supplemented with lysozyme, one EDTA-free protease inhibitor tablet, and 1 mM EDTA. Cells were disrupted by four passes through an Emulsiflex C5 homogenizer (Avestin). Cell lysates were clarified by centrifugation (15,000 rpm, 30 min, 4°C). Clarified lysates from cytoplasmic targets were used for affinity purification. For membrane-associated targets (YiaF and YfgM), membranes were subsequently collected by ultracentrifugation (200,000 × *g*, 1.5 h, 4°C). Membrane pellets were recovered and weighed. Membranes were resuspended in buffer (50 mM sodium phosphate pH 8.0, 150 mM NaCl, 0.5 mM EDTA, and one EDTA-free protease inhibitor tablet) at 8 ml buffer per gram of membrane pellet. DDM detergent was added at a final concentration of 1% (1 ml of 10% DDM per gram of membrane pellet) and the samples solubilized for 2 h at 4°C with gentle agitation. Insoluble material was removed by ultracentrifugation (100,000 × *g*, 30 min, 4°C). The clarified detergent extract was used for affinity purification.

The clarified lysates (for RpoC and NusG) or clarified detergent extract (for YiaF and YfgM) were incubated with 200 μL packed volume of NHS-coupled ALFA nanobody resin (NanoTag Biotechnologies). Prior to use, the resin was equilibrated by washing with PBS. Binding was performed for 1 h at 4°C on a rotary wheel in a 50 mL conical tube. The resin was allowed to settle by gravity and washed three times with 30 mL of either PBS (for cytoplasmic targets) or PBS supplemented with 0.02% DDM (for membrane-associated targets). The washed resin was transferred to a 2 mL microcentrifuge tube, allowed to settle, and residual wash buffer was removed.

Bound proteins were released by TEV protease cleavage. The resin was resuspended in 500 μL PBS containing 1 mM DTT and, for membrane associated targets, 0.02% DDM, and 10 μL AcTEV protease was added. Cleavage reactions were incubated overnight at 4°C. Following cleavage, the resin-protease mixture was incubated with 100 μL packed volume of PBS-equilibrated TALON resin for 1 h at 4C to remove the His-tagged TEV protease. The combined resin suspension was subsequently applied to a 0.22 μM cellulose spin-X filter, and the flow-through recovered by centrifugation (10,000 × *g*, 2 min, 4°C). The resulting material was used directly for PhIX-MS analysis.

### DDA proteomic analysis of PhIX-MS pull-downs

Linear DDA proteomics was performed and samples were analyzed for both non-crosslinked and in-cell, SDA-crosslinked peptide samples by LC-MS/MS and FragPipe/MSFragger workflows as previously described.^23^ After FragPipe analysis, outputs were analyzed using QProMS^69^ with the following parameters: MaxLFQ Intensity type, 80% in at least one group, VSN normalization, Mixed imputation with a down shift of 1.8, scale of 0.3, and a MAR/MNAR threshold of 0.75. Samples that identified less than 33% of the combined average number of valid protein identifications were removed before processing. Custom scripts were used to generate one-sided volcano plots depicting P-values with Benjamini-Hochberg correction (Q-values) versus enrichment for the compared conditions.

### Crosslinking MS analysis of PhIX-MS pull-downs

Crosslinked peptide samples were fractionated and acquired as described in **‘Offline peptide fractionation**’ and **‘Crosslinking LC-MS data acquisition**’ with the same global MS parameters with a stepped HCD with NCEs of 20, 26, and 30. Additional sample injections (when > 2 µg of material was available for acquisition) were acquired as previously described ^23^. Raw files were processed using the preprocessing workflow described by the Rappsilber lab (https://github.com/Rappsilber-Laboratory/preprocessing). xiSEARCH^64^ (https://github.com/Rappsilber-Laboratory/XiSearch, v. 1.8) was used to perform the crosslinked peptide search. Recalibrated mgf files were searched against a fasta file of the select protein using the following global parameters: MS1 accuracy = 2 ppm; MS2 accuracy = 5 ppm; enzyme = trypsin, allowing up to three missed cleavages and two missing monoisotopic peaks; cross-linker A = SDA, with an assumed NHS-ester reaction specificity for lysines, serines, threonines, tyrosines, and protein *N*-termini crosslinked to any amino acid for the diazirine (82.04186484); cross-linker B = SDACcm, with an assumed NHS-ester reaction specificity for lysines, serines, threonines, tyrosines, and protein *N*-termini crosslinked to cysteines (adjusted for the fixed modification mass for cysteines containing the carbamidomethyl modification; 25.02040084) for the diazirine; fixed modifications = Ccm; variable modifications = pyroglutamate on N-terminal glutamine (-17.026549105), Mox, hydrolyzed SDA (K/S/T/Y, 100.05243), loop-linked SDA (K/S/T/Y, 82.04186484), and unreacted SDA (K/S/T/Y, 110.04801284); linear modifications = deamidation (N, 0.984016). MS cleavage of SDA cross-links was considered during searches (0, “0” and 82.04186484, “S”). Peptide spectral matches were filtered for at least 3 crosslinker-containing and 5 total fragments for both peptides 1 and 2 ^83^This filtered list was imported along with the xiSEARCH config file and the fasta into xiFDR (https://github.com/Rappsilber-Laboratory/xiFDR, v. 2.3.2) and run with the following parameters: complete FDR selected, PSM: 100, Peptide Pair: 100, Protein Group: 100, Residue Pairs: 5 or 1 (depending on dataset), Protein Pairs: 100, min. pep. length of 6, boost separately selected, boost selected: residue pairs with 4 steps, ‘Betweens’ optionally selected (depending on dataset). The resulting mzid and csv files were exported and the mzid/CSM, mgf, and fasta files were uploaded to xiVIEW (https://github.com/Rappsilber-Laboratory/xiview) for visualization.

### Purification of endogenous *S. enterica* RNA polymerase complexes for cryo-EM

For purification of endogenous RNA polymerase, strains carrying chromosomally encoded ALFA- or Twin-Strep-tagged RpoC were grown in LB medium at 37°C to OD_600_ = 1.0 and harvested by centrifugation (5,000 × g, 10 min). For purifying a DSS-crosslinked polymerase, cells were resuspended in PBS (at ∼3 mg cells per mL PBS) and treated with DSS (0.28 mg/mL final concentration) for 20 min with stirring. Reactions were quenched by the addition of 50 mM Tris-HCl pH 8.0 and cells were collected by centrifugation. Cell pellets were resuspended in Buffer A (20 mM HEPES pH 7.4, 150 mM NaCl, 5% glycerol, 0.5 mM EDTA) supplemented with DNase I (30 μg/mL), lysozyme (500 μg/mL), and one cOmplete EDTA-free protease inhibitor tablet (Sigma). Suspensions were incubated for 30 min and lysed using an EmulsiFlex C5 homogenizer (Avestin) at 15,000 psi. Lysates were clarified by centrifugation (30,000 × *g*, 30 min).

For ALFA-tagged strains, clarified lysates were incubated with 0.5 mL ALFA Selector ST resin (NanoTag Biotechnologies). Resin was washed with 30 mL Buffer A and proteins were released by overnight TEV protease cleavage (20 μL TEV protease at 1 mg/mLin 500 μL total volume) at 4°C. Resin was removed using a 0.22 μm cellulose acetate Spin-X column. For Twin-Strep tagged strains, clarified lysates were loaded onto a 1 mL Streptactin XT 4Flow column (IBA Lifesciences), washed with 30 mL Buffer A, and eluted using Buffer A supplemented with 50 mM D-biotin. Samples were further purified by size-exclusion chromatography on a Superose 6 Increase 10/300 GL column (Cytiva) equilibrated in Buffer B (20 mM HEPES pH 7.4, 100 mM NaCl, 0.5 mM EDTA). Peak fractions were collected and concentrated using 100-kDa MWCO Vivaspin centrifugal concentrators (Cytiva). For cryo-EM analyses, purified complexes were crosslinked with 0.1% glutaraldehyde for 20 min at 4°C. Crosslinking reactions were quenched using 1 M Tris-HCl pH 8.0 to a final concentration of 50 mM. Samples were concentrated to A₂₈₀ ≈ 0.6–0.7 for grid preparation.

### Purification of endogenous NusG-YacL RNA polymerase complexes

The *S. enterica rpoC*_ALFA *yacL*_His6 strain, carrying chromosomally encoded ALFA-tagged RpoC and C-terminally His_6_-tagged YacL, was grown in 12 L LB medium at 37°C with shaking to OD600 = 1.0. Cells were harvested by centrifugation (5,000 × *g*, 10 min) and resuspended in Buffer A (20 mM HEPES pH 7.4, 150 mM NaCl, 5% glycerol, 0.5 mM EDTA) supplemented with DNase I (30 μg/mL), lysozyme (500 μg/mL), and one cOmplete EDTA-free Protease Inhibitor Cocktail tablet (Sigma). Cell suspensions were incubated for 30 min and lysed using an EmulsiFlex C5 homogenizer (Avestin) at 15,000 psi. Lysates were clarified by centrifugation at 30,000 × *g* for 30 min.

Clarified lysates were incubated with 0.5 mL ALFA Selector ST resin (NanoTag Biotechnologies). Following binding, the resin was washed with 30 mL Buffer A and proteins were released by overnight TEV protease cleavage (20 μL TEV protease, 1 mg/mL) at 4°C in a total reaction volume of 1 mL. The resin slurry was transferred to a 0.22 μm cellulose acetate Spin-X column and centrifuged to remove the resin while retaining the eluate.

The eluate was adjusted to 2 mM imidazole and incubated with 0.3 mL cOmplete His-tag purification resin (Roche) to capture YacL-containing complexes. The resin was washed with 10 mL Buffer A supplemented with 2 mM imidazole and proteins were eluted using 4 mL Buffer A containing 200 mM imidazole. Eluted complexes were crosslinked with 0.1% glutaraldehyde for 20 min at 4°C. Crosslinking reactions were quenched by addition of 1 M Tris-HCl pH 8.0 to a final concentration of 30 mM. Samples were subsequently loaded onto a Superose 6 Increase 10/300 GL size-exclusion column (Cytiva) equilibrated in Buffer B (20 mM HEPES pH 7.4, 100 mM NaCl, 0.5 mM EDTA). Fractions corresponding to the NusG-YacL RNA polymerase complex were identified by UV absorbance, pooled, and concentrated using a 100-kDa MWCO Vivaspin centrifugal concentrator (GE Healthcare) to a final concentration of A280nm = 0.7. Concentrated samples were used directly for cryo-EM grid preparation.

### Expression and purification of recombinant proteins

Full-length *S. enterica* YifE was overexpressed in *E. coli* BL21(DE3) as N-terminal His₆-SUMO fusion proteins. Cultures were grown in LB medium supplemented with kanamycin (50 μg/mL) at 37°C with shaking to an OD₆₀₀ of 0.6–0.8. Protein expression was induced by the addition of IPTG to a final concentration of 1 mM, and cultures were incubated for an additional 12 h at 18°C with shaking. Cells were harvested by centrifugation (5,000 × *g*, 10 min) and resuspended in Buffer C (50 mM Tris-HCl pH 8.0, 500 mM NaCl, 1 mM EDTA, 2 mM imidazole) supplemented with DNase I (30 μg/mL), lysozyme (500 μg/mL), and one cOmplete EDTA-free Protease Inhibitor Cocktail tablet (Sigma). Cell suspensions were incubated for 30 min and lysed using an EmulsiFlex C5 homogenizer (Avestin) operated at 15,000 psi. Cell lysates were clarified by centrifugation at 30,000 × *g* for 40 min and the supernatant was applied to 5 mL cOmplete His-tag purification resin (Roche). The resin was washed with 40 column volumes of Buffer C and bound proteins were eluted with 6 column volumes of Buffer D (50 mM Tris-HCl pH 8.0, 150 mM NaCl, 1 mM EDTA, 200 mM imidazole). Eluted proteins were dialyzed into Buffer E (20 mM HEPES pH 7.4, 150 mM NaCl, 1 mM EDTA) using SnakeSkin dialysis tubing (3,500 Da MWCO; Thermo Scientific). Samples were concentrated using 10-kDa MWCO Vivaspin centrifugal concentrators (GE Healthcare) and loaded onto a Superdex 75 16/600 size-exclusion column equilibrated in Buffer E. Peak fractions corresponding to monodisperse protein were pooled, flash frozen in liquid nitrogen, and stored at −80°C.

### Reconstitution and crosslinking of the RNA polymerase-YifE complex

Purified His_6_-SUMO-YifE (0.5 mL, A_280_ = 3.9) was incubated with *Saccharomyces cerevisiae* ubiquitin-like-specific protease 1 (Ulp1; 10 μL, 1 mg/mL) at 4°C for 12 h to remove the N-terminal His_6_-SUMO affinity tag. Following cleavage, the resulting YifE/Ulp1/His₆-SUMO mixture (0.5 mL) was combined with purified endogenous *S. enterica* RNA polymerase complex (0.5 mL, A_280_ = 1.7) and incubated overnight on ice to allow formation of the RNA polymerase-YifE complex. Freshly prepared sulfo-SDA was dissolved in Buffer E (20 mM HEPES pH 7.4, 150 mM NaCl, 1 mM EDTA) at 3.5 mg/mL. Sulfo-SDA solution (0.35 mL) was added to 0.125 mL of the assembled RNA polymerase-YifE mixture and incubated on ice in the dark for 20 min to allow reaction of the NHS-ester group with accessible protein side chains. Following NHS-ester coupling, the sample was transferred into a 96-well plate in 100 μL aliquots and exposed to 365-nm light for 10 s using a UV illumination source to activate the diazirine moiety and induce crosslink formation. Residual NHS-ester activity was quenched by addition of 1 M Tris-HCl pH 8.0 to a final concentration of 50 mM. Crosslinked complexes were purified by size-exclusion chromatography using a Superose 6 Increase 10/300 GL column (Cytiva) equilibrated in Buffer E. Fractions corresponding to the RNA polymerase-YifE complex were identified by UV absorbance, pooled, and concentrated using a 100-kDa MWCO Vivaspin centrifugal concentrator (GE Healthcare) to a final concentration of A280nm = 0.6. Concentrated samples were used immediately for cryo-EM grid preparation.

### Cryo-EM sample preparation and imaging

Purified endogenous *S. enterica* RNA polymerase (A_280nm_ = 0.6, 4 μL), DSS-crosslinked endogenous *S. enterica* RNA polymerase (A280nm = 0.6, 4 μL), purified endogenous NusG-YacL RNA polymerase complex (A280nm = 0.7, 4 μL), or the reconstituted RNA polymerase-YifE complex (A280nm = 0.6, 4 μL) were applied to glow-discharged holey carbon grids (Quantifoil Au 300 mesh R1.2/1.3). Grids were glow discharged for 60 s at 30 mA prior to sample application. After sample adsorption, grids were blotted for 3 s at 100% humidity and 4°C using a Vitrobot Mark IV (FEI) and plunge-frozen into liquid ethane. Cryo-EM data were collected in counted mode on a Titan Krios G4 transmission electron microscope (Thermo Fisher Scientific) operated at 300 kV and equipped with a Selectris X energy filter (Thermo Fisher Scientific) using a slit width of 10 eV. Movies were recorded on a Falcon 4i direct electron detector (Thermo Fisher Scientific) at a nominal magnification of 165,000×, corresponding to a calibrated pixel size of 0.732 Å. For endogenous RNA polymerase, DSS-treated endogenous RNA polymerase, endogenous NusG-YacL RNA polymerase complexes, and reconstituted RNA polymerase-YifE complexes, movies were collected with total accumulated electron doses ranging from 51.8 to 58.4 e⁻ Å⁻². The RNA polymerase-YifE dataset was collected at a total dose of 52.4 e⁻ Å⁻².

### Cryo-EM data processing

Patched motion correction, CTF estimation, particle picking, particle extraction, and initial two-dimensional (2D) classification were performed using SIMPLE 3.0 ^71^. All subsequent image processing was performed using cryoSPARC ^72^ and RELION-4.0 ^87,88^, with particle metadata transferred between packages using the csparc2star.py utility within UCSF pyem ^73^. Global resolution was estimated from gold-standard Fourier shell correlation (FSC) curves using the FSC = 0.143 criterion. Local resolution was estimated in cryoSPARC using an FSC threshold of 0.5 or within RELION as indicated.

The image-processing workflow for endogenous *S. enterica* RNA polymerase is shown in Figure S3. Following reference-free 2D classification (k = 200), 1,011,885 particles were selected and subjected to multi-class *ab initio* reconstruction using a maximum resolution cutoff of 6 Å, generating three volumes. A total of 530,636 particles from the most highly populated and structurally defined class were selected and subjected to non-uniform refinement, producing a 3.0 Å reconstruction. Particles were subsequently Bayesian polished in RELION and refined in cryoSPARC to generate a 2.5 Å reconstruction. Three-dimensional classification using a mask encompassing the NusG/σ-factor binding region resolved six classes corresponding to an RNA polymerase initiation complex containing σ factor and operator DNA, three classes containing weak density attributable to σ factor and operator DNA, a core RNA polymerase class (RpoA, RpoB, RpoC, and RpoZ), and a NusG-YacL RNA polymerase complex. Non-uniform refinement of these classes yielded reconstructions between 2.8 and 2.9 Å resolution.

The processing workflow for DSS-treated endogenous RNA polymerase is shown in Figure S4. Following independent 2D classification of two datasets (k = 200), selected particles were combined (2,096,845 particles) and subjected to multi-class *ab initio* reconstruction with a maximum resolution cutoff of 6 Å, generating three volumes. A total of 1,153,756 particles from the most highly populated class were selected and refined, producing a 3.0 Å reconstruction. After Bayesian polishing in RELION and additional non-uniform refinement in cryoSPARC, a 2.3 Å reconstruction was obtained and used for model building ("average RNA polymerase"). Focused three-dimensional classification using a mask encompassing the NusG/σ-factor binding region identified a class containing density corresponding to an RNA polymerase initiation complex, including σ factor and promoter DNA. Non-uniform refinement of this class produced a 2.6 Å reconstruction used for model building. The remaining five classes were refined independently and contained weaker densities attributable to σ factor and DNA.

The processing workflow for the endogenous NusG-YacL RNA polymerase complex is shown in Figure S5. Following reference-free 2D classification (k = 200), particles from two datasets were combined (2,580,109 particles) and subjected to multi-class *ab initio* reconstruction with a 6 Å resolution cutoff, generating three volumes. A total of 1,840,331 particles from the most structurally defined class were refined to produce a 3.0 Å reconstruction. Following Bayesian polishing in RELION and an additional round of cryoSPARC 2D classification (k = 200), 1,728,941 particles were retained for final refinement. Non-uniform refinement yielded a 2.6 Å reconstruction of the endogenous NusG-YacL RNA polymerase complex.

The processing workflow for the reconstituted RNA polymerase-YifE complex is shown in Figure S9. Particles from dataset 1 were subjected to reference-free 2D classification (k = 200), and a subset of 611,488 particles was selected for multi-class *ab initio* reconstruction using a maximum resolution cutoff of 12 Å. Four initial volumes were generated. A total of 420,335 particles from the most highly populated and structurally defined class were selected and refined, yielding a 3.1 Å reconstruction. Focused three-dimensional classification using a mask centered on the predicted YifE-binding site identified from XL-MS experiments revealed a class containing additional density attributable to YifE, which refined to 3.5 Å resolution. Dataset 2 was processed in the same manner and yielded an independent 3.1 Å reconstruction. Particles from both datasets were subsequently combined, Bayesian polished in RELION, and subjected to an additional round of cryoSPARC 2D classification. A total of 222,287 particles were retained for final processing, and non-uniform refinement yielded a 2.9 Å reconstruction that was used for model building.

### Cryo-EM model building and refinement

Atomic models were built into their respective cryo-EM volumes in Coot^74^. Models were further refined in real-space using PHENIX^75^ with rotamer, Ramachandran restraints, and secondary structure restraints (where necessary) against the deepEMhancer maps ^89^, yielding the model described in Table S5. All models were validated using MolProbity ^90^ within PHENIX. Figures were prepared using UCSF ChimeraX ^91^ and Adobe Illustrator.

### Growth of cells for RNET-seq

RNET-seq libraries were generated from derivatives of NB1325 (*rpoC*-His) and NB1330 (*rpoC*-His, *nusG* depletion), as indicated in the Key Resources Table. Strains were streaked onto LB agar plates containing the appropriate antibiotic selection and incubated overnight at 37°C. Single colonies were used to inoculate 4 mL LB medium containing the same antibiotic selection and grown overnight at 37°C with shaking. For biomass production, overnight cultures were diluted into 250 mL pre-warmed LB medium and grown at 37°C with aeration. NB1325, NB1330, Δ*yacL*, and Δ*yifE* strains were typically inoculated at a 1:100 dilution. Arabinose was added at inoculation where indicated, with final concentrations of 1% (w/v). For NusG depletion experiments, NB1330-derived strains were initially grown for 1 h at 37°C before arabinose was added to a final concentration of 1% (w/v) to induce dCas9-mediated depletion of NusG. Strains carrying Δ*yacL* or Δ*yifE* alleles retained kanamycin-resistance cassettes and were maintained under kanamycin selection during the starter-culture stage. No antibiotics were added during biomass production unless required for depletion constructs. Cultures were harvested during mid-exponential growth at OD₆₀₀ values between 0.4 and 0.5 and processed immediately for RNET-seq library preparation.

### Isolation of native transcription elongation complexes for RNET-seq

Cells expressing endogenous His-tagged RpoC were harvested by rapid mixing with an equal volume of frozen slurry consisting of 2× RNET buffer (20 mM Tris-HCl pH 7.5, 10 mM EDTA, 400 mM NaCl, 1 M urea, 25 mM NaN_3_, 2 mM β-mercaptoethanol, 10% ethanol, 1 mM PMSF, and 2% NP-40) as described previously ^54,61^. Rapid cooling combined with membrane disruption halted transcription by promoting diffusion of NTPs and Mg²⁺ from the cytoplasm and allowing entry of EDTA. Cell cultures were mixed continuously with the frozen slurry for approximately 1 min until all ice had melted. Cells were collected by centrifugation (14,000 rpm, 5 min, 4°C), resuspended in 1× RNET buffer, transferred to microcentrifuge tubes, pelleted again, and stored at −80°C.

For nucleoid isolation, cell pellets derived from 125 mL late-exponential-phase cultures were resuspended in 550 μL TESL buffer (10 mM Tris-HCl pH 7.5, 1 mM EDTA, 1 mM spermine, 0.1% Triton X-100, 100 mM NaCl, 2.5% PEG8000, 25 μg/mL xylene cyanol, and 1× cOmplete Mini protease inhibitor cocktail (Roche). PMSF was added to a final amount of 4 μL of a 100 mM stock solution and cells were dispersed by vortexing. A lysis mixture consisting of 4 μL ReadyLyze lysozyme (37,800 U/μL; Epicentre), 4 μL RNase I (100 U/μL; Invitrogen), and 4 μL calf intestinal alkaline phosphatase (10 U/μL; New England Biolabs) diluted into 100 μL TESL buffer was added. Samples were vortexed briefly and incubated without shaking for 10 min at 23°C.

Lysates were carefully layered onto 1 mL ice-cold Cushion Buffer (10 mM Tris-HCl pH 7.5, 1 mM EDTA, 1 mM spermine, 0.1% Triton X-100, 500 mM CsCl, 8% PEG8000, 6.5% sucrose, 0.5× protease inhibitor cocktail, and 0.5 mM β-mercaptoethanol) in 2-mL centrifuge tubes. Mixing between layers was avoided. Nucleoids together with associated RNA polymerase and nascent RNA were recovered by centrifugation (14,000 rpm, 30 min, 4°C). Following centrifugation, the blue-colored crude lysate and underlying cushion layer were removed carefully by pipetting, leaving the compact nucleoid pellet intact.

Nucleoid pellets were resuspended in 700 μL nuclease mixture consisting of 605 μL TES buffer (10 mM Tris-HCl pH 7.5, 1 mM EDTA, 100 mM NaCl, 0.1% Triton X-100), supplemented with 3 μL 1 M MgCl₂, 3 μL 1 M CaCl₂, 3 μL RNase I (100 U/μL), 3 μL Turbo DNase (2 U/μL), 10 μL DNase I (20 U/μL; Roche), 7 μL BSA (10 mg/mL), and 70 μL 10× protease inhibitor cocktail. Samples were vortexed at 23°C for 10 min. Residual chromosomal DNA aggregates were dispersed by pipetting where necessary. Insoluble material was removed by centrifugation (14,000 rpm, 3 min, 4°C), yielding approximately 750 μL clarified lysate.

### Purification of transcription elongation complexes

Ni-NTA agarose (300 μL of a 50% slurry) was washed twice with Binding Buffer (20 mM Tris-HCl pH 7.8, 500 mM NaCl, 5% glycerol, 0.1% Triton X-100, 5 mM imidazole, 2 mM β-mercaptoethanol). Following the final wash, 150 μL Binding Buffer and 1 μL heparin (100 mg/mL) were added to the resin. Prior to complex immobilization, excess buffer was removed while ensuring that the resin remained covered with liquid at all times.

Clarified nucleoid lysate was supplemented with 3.5 μL 1 M imidazole, 3.5 μL heparin (100 mg/mL), 1.4 μL 1 M β-mercaptoethanol, and 32 μL 1 M sodium citrate. Thirty microliters of lysate were reserved for SDS-PAGE analysis and the remainder incubated with Ni-NTA agarose for 1 h at 4°C with shaking (1200 rpm). Beads were collected by brief centrifugation and the supernatant retained for SDS-PAGE analysis. Immobilized transcription elongation complexes were washed twice with 1 mL Wash Buffer (20 mM Tris-HCl pH 7.8, 1 M NaCl, 5% glycerol, 2 mM β-mercaptoethanol, 10 mM imidazole) supplemented with 0.1 mg/mL heparin, twice with Wash Buffer alone, and twice with Pre-elution Buffer 1 (20 mM Tris-HCl pH 7.9, 40 mM KCl, 0.3 mM MgCl₂, 5% glycerol, 10 mM imidazole, 2 mM β-mercaptoethanol). Bound complexes were treated with 1 μL RNase I (100 U/μL), 1 μL Turbo DNase (2 U/μL), 4 μL DNase I (20 U/μL), and 3 μL BSA (10 mg/mL) diluted into 150 μL Pre-elution Buffer 1 and incubated for 30 min at 23°C with shaking (600 rpm).

Following nuclease digestion, beads were washed twice with Wash Buffer 2 (20 mM Tris-HCl pH 7.8, 0.2 M ammonium sulfate, 0.2 M sodium citrate, 5% glycerol, 2 mM β-mercaptoethanol, 15 mM imidazole) and once with Wash Buffer. Beads were transferred to Ultra free centrifugal filter units (Millipore) and transcription elongation complexes were eluted sequentially with 120 μL 0.5 M imidazole in Wash Buffer and 140 μL 0.2 M imidazole in Wash Buffer, each for 10 min at 4°C with shaking at 1000 rpm. Eluates were combined to yield approximately 320 μL purified transcription elongation complexes.

### Recovery of nascent RNA

Nucleic acids associated with purified transcription elongation complexes were extracted with phenol-chloroform followed by chloroform and precipitated with isopropanol in the presence of GlycoBlue (15 mg/mL). Pellets were resuspended in 16 μL RNase-free water. Residual DNA was removed by treatment with Turbo DNase, DNase I, and Superase Inhibitor (Thermo Fisher Scientific) in a 25 μL reaction for 15 min at 37°C. DNase-treated samples were re-extracted with phenol-chloroform, precipitated with isopropanol and GlycoBlue, and resuspended in 2.5 μL RNase-free water.

### Adapter ligation

Sequencing libraries were prepared using published NET-seq protocols with modifications. Purified nascent RNA was ligated to a 5′-adenylated barcode DNA linker (AppN6A). Ligation reactions (10 μL total volume) contained 2.5 μL purified nascent RNA, 10 pmol AppN6A barcode linker, 5 μL 50% PEG8000, 5 U SuperaseIn (Thermo Fisher Scientific), and 100 U truncated T4 RNA ligase 2 (New England Biolabs) in 1× T4 RNA ligase buffer. A ligation control containing 1.5 μM oGAB11 control RNA oligonucleotide was processed in parallel. Ligation reactions were incubated overnight at 16°C using an Eppendorf Thermomixer Tube Shaker at 300 rpm. Following ligation, samples were sequentially extracted with phenol-chloroform and chloroform and precipitated with isopropanol. Purified RNA-DNA chimeras were resuspended in 5 μL RNase-free water.

### Reverse transcription and cDNA purification

Reverse transcription reactions (8.4 μL total volume) contained 5 μL purified RNA-DNA chimeras, 0.5 mM dNTPs, 3 μM 5′-phosphorylated primer oRTay7, 5 mM dithiothreitol, 0.6 U/μL SuperaseIn (Thermo Fisher Scientific), and 10 U/μL PrimeScript Reverse Transcriptase in 1× PrimeScript buffer. A positive reverse-transcription control consisting of linker-ligated oGAB11 RNA oligonucleotide was included in parallel. Reverse transcription was performed in 0.2 mL thin-walled PCR tubes using a thermocycler and incubated at 50°C for 30 min. Following cDNA synthesis, 0.4 μL RNase H (5 U/μL; New England Biolabs) was added to each reaction and samples were incubated at 37°C for 15 min to degrade the RNA template. Ten microliters of urea loading buffer was added to each reaction prior to fractionation on precast 10% Urea-TBE polyacrylamide gels.

Samples were electrophoresed alongside reverse-transcription products generated from linker-ligated oGAB11 control RNA for 120 min at 200 V. Gels were stained with SYBR Gold (Life Technologies), and bands corresponding to products of the expected size were excised. Excised gel slices were transferred to 200 μL DEPC-treated water and incubated at 70°C with shaking at 1200 rpm for 10 min to elute DNA. Eluates were supplemented with 50 μL 3 M sodium acetate and 2 μL GlycoBlue (15 mg/mL; Thermo Fisher Scientific), and cDNA was recovered by precipitation with 750 μL isopropanol. Purified single-stranded cDNA was resuspended in 6 μL RNase-free water for subsequent circularization.

### DNA circularization

Single-stranded cDNA was circularized using CircLigase (Epicentre). Circularization reactions (10 μL total volume) contained 6 μL gel-purified single-stranded cDNA, 50 μM ATP, 2.5 mM MnCl₂, and 50 U CircLigase in 1× CircLigase reaction buffer. Circularization controls were performed using either 6 μL of 0.5 μM primer oRTay7 or 6 μL gel-purified oGAB11-derived cDNA. Reactions were assembled in 0.2 mL thin-walled PCR tubes and incubated for 4 h at 60°C in a thermocycler. Following circularization, samples were transferred to 1.5 mL microcentrifuge tubes, stored at −20°C, and used directly as templates for PCR amplification.

### Library amplification and purification

Sequencing libraries were generated by PCR amplification of circularized cDNA templates followed by purification through native polyacrylamide gels. The optimal number of PCR cycles was determined independently for each library by testing multiple cycle numbers (typically 6, 9, and 12 cycles). PCR reactions (30 μL total volume) contained 0.6 μL circularized cDNA directly from the circularization reaction, 0.25 μM i7 adapter primer, and 0.25 μM i5 adapter primer in 1× PrimeSTAR Max DNA Polymerase mix (Takara Bio). Twelve i7 adapters and eight i5 adapters incorporating Illumina barcode sequences were generated for multiplexed sequencing. Each reaction was divided into three 10 μL aliquots and amplified using the planned number of PCR cycles in 0.2 mL thin-walled PCR tubes. PCR cycling consisted of denaturation at 98°C for 10 s, annealing at 60°C for 5 s, and extension at 72°C for 5 s. Control reactions containing circularized oRTay7 primer or circularized oGAB11 cDNA were amplified for six cycles. To evaluate amplification efficiency, 2 μL of each PCR reaction was mixed with 8 μL DNA loading dye (1.4 M urea, 10 mM EDTA pH 8.0, and 0.5 mgmL bromophenol blue) and analyzed on 8% TBE polyacrylamide gels at 200 V for 45 min. Gels were stained with SYBR Gold (Life Technologies) and visualized under UV illumination. The PCR cycle number producing unsaturated amplification without substantial multimer formation was selected for preparative amplification.

Preparative PCR reactions (10 μL) were performed using the optimized cycle number determined for each library. Amplified DNA was purified using the QIAquick PCR Purification Kit (Qiagen), which removes dNTPs and reaction buffer components while retaining adapter-containing library molecules. Libraries were eluted twice with 25 μL Elution Buffer, with the second elution performed after incubation for 10 min at 37°C.

For final size selection, 17 μL purified DNA was mixed with 0.5 μL bromophenol blue (10 mg/mL) and 3.2 μL loading buffer (7 M urea, 50 mM EDTA pH 8.0) and fractionated on 8% TBE polyacrylamide gels at 200 V for 45 min. Gels were stained with SYBR Gold and visualized under UV light. Gel slices corresponding to the desired library products were excised and mechanically disrupted.

DNA was recovered from gel fragments by incubation in 600 μL TE buffer supplemented with 300 mM NaCl at either 55°C for 2 h or overnight at room temperature with shaking at 1250 rpm. Gel debris was removed using Spin-X filter columns (Corning). Recovered DNA was supplemented with 2 μL glycogen (20 mg/mL) and precipitated with 600 μL isopropanol. Dried DNA pellets were resuspended in 15 μL TE buffer. Library recovery was monitored by electrophoresis on 8% TBE gels run at 200 V for 30 min followed by SYBR Gold staining. DNA was visualized under UV light and quantified using ImageQuant software. Final library quality and concentration were assessed using a High Sensitivity DNA chip on a Bioanalyzer instrument (Agilent Technologies) and by quantitative PCR. Typical final library concentrations ranged from 15 to 35 nM.

### RNAseq cell growth and sample processing

Individual colonies were streaked onto LB agar plates and incubated overnight at 37°C. *E. coli* strains were grown overnight in LB medium supplemented with chloramphenicol (10 μg/mL) and, where appropriate, kanamycin (50 μg/mL) for the Δ*yacL* and Δ*yifE* strains. Cultures were diluted 1:100 into 10 mL LB medium without antibiotics and grown at 37°C with shaking to OD_600_ of 0.6. To arrest transcription and preserve the *in vivo* transcriptome, cultures were mixed 1:1 with ice-cold killing buffer consisting of 10 mM Tris-HCl (pH 7.2), 5 mM MgCl₂, 25 mM sodium azide, 12.5% (v/v) ethanol, and chloramphenicol (500 μg/mL). Killing buffer was pre-chilled at −20°C prior to use. Cells were immediately harvested by centrifugation (4,000 × *g*, 5 min, 4°C). Cell pellets were resuspended in 1 mL of a 2:1 mixture of RNAprotect Bacteria Reagent (Qiagen) and TE buffer and incubated on ice for 10 min. Cells were subsequently collected by centrifugation (4,000 × *g*, 5 min, 4°C), and pellets were stored at −80°C until RNA extraction and library preparation. Cell pellets preserved for RNA-seq analysis were thawed on ice and resuspended in 700 μL Buffer RLT (Qiagen) supplemented with β-mercaptoethanol (10 μL per mL Buffer RLT). Samples were vortexed for 10 s and transferred to 2 mL

Safe-Lock tubes containing acid-washed glass beads (MP Biomedicals, D1031-05). Cells were disrupted using a FastPrep-24 bead mill (MP Biomedicals) for three cycles of 30 s, with incubation on ice between cycles. Lysates were centrifuged at maximum speed for 10 s, and 600 μL of clarified supernatant was transferred to a fresh tube. An equal volume (600 μL) of 70% ethanol was added and mixed thoroughly by pipetting. Up to 700 μL of the resulting lysate, including any precipitated material, was applied to an RNeasy spin column (Qiagen) and centrifuged for 15 s at ≥8,000 × *g*. The flow-through was discarded and the sample loaded in successive aliquots until the entire lysate had been applied. Columns were washed with 700 μL Buffer RW1 followed by centrifugation for 15 s at ≥8,000 × *g*. Membranes were then washed twice with 500 μL Buffer RPE, with centrifugation for 15 s after the first wash and 2 min after the second wash. Columns were subsequently transferred to fresh collection tubes and centrifuged at maximum speed for 1 min to remove residual wash buffer. RNA was eluted by applying 30 μL RNase-free water directly to the membrane and centrifuging for 1 min at ≥8,000 × *g*. Purified RNA was stored at −20°C prior to DNase I treatment, library preparation, and sequencing.

Purified RNA was treated with TURBO DNase (Thermo Fisher Scientific) to remove residual genomic DNA. Briefly, 10 μL of purified RNA was mixed with a master mix containing TURBO DNase I, 10× DNase buffer, and RiboLock RNase inhibitor such that each reaction contained 1 μL TURBO DNase I, 5 μL 10× DNase buffer, and 1 μL RiboLock RNase inhibitor in a final reaction volume of 50 μL. Reactions were mixed by pipetting and incubated at 37°C for 30 min. Following DNase treatment, samples were transferred to 1.5 mL low-binding tubes and diluted with 150 μL RNase-free water. RNA was extracted by addition of 200 μL acidic phenol-chloroform, followed by vortexing and centrifugation (13,000 × *g*, 15 min, 4°C). The aqueous phase was transferred to a fresh low-binding tube and RNA was precipitated by addition of 0.1 volume 3 M sodium acetate (pH 5.2) and 1 volume isopropanol. Samples were incubated at −80°C overnight. Precipitated RNA was recovered by centrifugation (21,000 × *g*, 15 min, 4°C). Pellets were washed with 600 μL 70% ethanol and centrifuged (21,000 × *g*, 1 min, 4°C). The supernatant was removed and RNA pellets were air-dried for 10 min before subsequent library preparation and sequencing.

### RNET-seq read processing and coverage generation

Reads were trimmed using Cutadapt v5.2^76^, removing six nucleotides from the 5′ end and the Illumina adapter sequence AGATCGGAAGAGC from the 3′ end (-u 6 -a AGATCGGAAGAGC -e 0.1 -O 8 -m 10). Trimmed reads were aligned to the *Escherichia coli* K-12 MG1655 reference genome (NC_000913.3; assembly GCF_000005845.2, ASM584v2) using Bowtie2 v2.5.4^77^ in end-to-end mode with the --very-sensitive preset. Alignments were coordinate-sorted using SAMtools v1.22.1.^78^ Low-quality and unmapped alignments were retained at this stage, and neither duplicate marking nor deduplication was performed. All quality filters were applied during downstream analyses and are specified in the relevant sections.

Sequencing-run information was obtained from read identifiers. All 35 libraries were sequenced on a single instrument (NovaSeq X Plus, instrument serial LH00360; Illumina, Inc., San Diego, CA, USA), across eight sequencing runs on eight flowcells. Per-library sequencing metadataare given in Table S6. RNET-seq libraries were reverse stranded, such that reads mapping to the reverse strand derive from plus-strand transcripts. Strand specificity was confirmed using the abundant plus-strand sRNA *gcvB* (b4443; 2,942,696–2,942,901), for which 98.23–99.97% of reads mapped to the reverse strand in every library. All strand-aware analyses were therefore performed in reverse-stranded mode.

Coverage was calculated as strand-specific per-nucleotide read depth rather than read-end counts. Each nucleotide position spanned by an aligned read contributed one count to the corresponding genomic position, producing signals whose width reflects the underlying read length. Unless otherwise stated, coverage analyses used alignments with MAPQ ≥ 30 after removal of unmapped, secondary, and supplementary records. Coverage was expressed as reads per million mapped reads (rpm), using identical filtering criteria in both the numerator and denominator. The MAPQ ≥ 30 threshold restricts analyses to uniquely mapped reads. Gene-level counting was performed through a separate featureCounts pipeline but applies the same MAPQ ≥ 30 threshold, as described below. The mean aligned read length ranged from 16.3 to 19.8 nt, corresponding to a genome-wide average depth of 3.5–4.3 rpm per nucleotide when summed across strands. Per-library retained-read counts are given in Table S6.

### Library quality control and inclusion criteria

Thirty-five RNET-seq libraries were generated. Library classification and inclusion criteria were determined directly from sequencing-derived measurements rather than sample annotations. Arabinose induction status, genotype at the engineered locus, and metabolic state were each verified using diagnostic genomic loci. Sample annotations disagreed with sequencing-derived arabinose status for seven libraries, all analyses therefore used the measured classifications reported in Table S6. Gene coordinates and strand assignments were obtained from the NC_000913.3 genome annotation. Coverage values represent MAPQ ≥ 30 strand-specific read depth expressed as reads per million per nucleotide (rpm/nt).

### Arabinose induction

Arabinose induction was assessed using occupancy across *araJ* (b0396; 411,297-412,481, minus strand). Library occupancies formed two non-overlapping groups. Libraries exceeding the geometric midpoint of 6.4 rpm/nt were classified as arabinose induced.

### Genotype verification

Genotype was verified independently in every library by comparing coverage within the engineered deletion interval to coverage across 2 kb of flanking sequence. Deletion intervals were 134,411-134,950 for *yacL* and 3,948,090-3,948,436 for *yifE* (*maoP*; b3764). Ratios were converted to deletion penetrance by scaling between the medians of the deleted and non-deleted populations. Libraries intended to carry a deletion were required to exceed 90% penetrance. Four D*yacL* libraries showed intermediate penetrance and were excluded as mixed populations. No D*yifE* library was excluded. Per-library ratios and penetrance are given in Table S6

### Metabolic-state filtering

Metabolic state was assessed using occupancy across the *trpEDCBA* operon (1,316,416-1,322,946; minus strand). Library occupancies formed two discrete populations. Four libraries exceeding the geometric midpoint of 2.1 rpm/nt were excluded. Evidence that these libraries represent a tryptophan-limited state, and that the filter does not confound genotype is provided in Supplemental Note S1.

### NusG depletion

Because NusG depletion does not remove the *nusG* locus, depletion efficiency was assessed from coverage across the *nusG* gene body. Every depletion library showed a clear reduction in nusG occupancy relative to wild type, and none was excluded on this basis. Coverage of *nusG* reports transcript rather than protein level.

### Replicate agreement

Replicate consistency was evaluated within each genotype-by-condition group using gene-level occupancy profiles. Libraries were required to achieve a Spearman correlation coefficient of at least 0.5 with another library in the same group. Sequencing depth was not used as an inclusion criterion. Twenty-seven of the 35 libraries satisfied all inclusion criteria and were retained for downstream analyses. Four libraries were excluded on the basis of genotype verification and four on the basis of metabolic state. No library failed both criteria. Per-library quality-control measurements are reported in Table S6.

### Detection of genotype-specific polymerase accumulation

Genotype-specific polymerase accumulation sites were identified from nucleotide-resolution RNET-seq coverage on NC_000913.3, analyzed separately for each strand.

Site detection compared two Δ*yacL* libraries (L243 and L244) with three wild-type libraries (L193, L194, and L195), all collected under arabinose induction. Coverage tracks were normalized using a median-of-ratios size factor. Size factors were estimated from background positions only, defined as positions with non-zero median coverage across the five libraries and coverage at or below the 99th percentile of the genomic median distribution. Restricting normalization to background positions prevented a small number of highly enriched loci from influencing genome-wide scaling.

Site detection was performed using an edge-based approach in which every genomic position was considered a candidate transcript-end boundary and evaluated independently. For each position, a 17-nt upstream window in the direction of transcription was compared with both wild-type occupancy and a local downstream baseline. A position was called as a candidate site when three criteria were met:

1. The upstream window exhibited at least 25-fold greater occupancy in Δ*yacL* than in wild type.
2. The upstream window exhibited at least 5.4-fold greater occupancy than a 17-nt baseline window beginning 5 nt downstream of the candidate site.
3. Coverage was at least 1 rpm both at the candidate position and across the upstream window.

All fold changes were calculated using a pseudocount of 0.05 rpm per nucleotide. To ensure reproducibility across biological replicates, enrichment was computed using the minimum signal observed among Δ*yacL* libraries and the maximum signal observed among wild-type libraries. Consequently, a site was required to be present in every mutant replicate and absent from every wild-type replicate. Candidate sites within 25 nt of a stronger signal were merged, retaining only the most strongly enriched position. To distinguish localized accumulation from broader regional changes in occupancy, each candidate site was compared with its surrounding genomic neighborhood. Regional enrichment was calculated across a ±500-nt window excluding the central ±30 nt. Candidate sites were retained only if the local enrichment exceeded the regional enrichment by at least 12.6-fold.

Three site sets were generated by varying only the Δ*yacL* versus wild-type enrichment threshold. These are referred to throughout as the 25-fold set (86 sites), 40-fold set (62 sites), and 80-fold set (38 sites). The 25-fold set was used for all downstream analyses, including site classification, NusG-depletion comparisons, and genome-wide coverage visualization. The more stringent site sets are reported throughout as sensitivity analyses demonstrating that the biological conclusions are robust to threshold choice. In the deposited tables (Table S7), these sets are annotated as *loose* (25-fold), *main* (40-fold), and *tight* (80-fold), together with the enrichment threshold used for each site. Because each threshold is a separate calling run, in which candidate merging and the regional-enrichment test are re-evaluated, the three sets are not strictly nested. Membership of a set should therefore not be inferred by filtering the 25-fold set on its reported fold.

### Annotation of polymerase accumulation sites

Each accumulation site was compared with every available annotation of a transcript 3′ end on the transcribed strand, and assigned to one of three classes. A site was called an experimentally determined 3′ end if it lay within 5 nt of an end that had been mapped experimentally ^55^. A site was called a predicted 3′ end if no experimentally mapped end lay within 5 nt but the position coincided with a previously annotated feature from RegulonDB ^57^ or with a de novo prediction requiring a T-rich tract of at least five residues within an 8 nt window together with an upstream hairpin of minimum free energy ≤ −10 kcal mol⁻¹, folded with ViennaRNA ^79^. Sites meeting neither description were classified as unknown. The class of each site, and annotated position, are given in Table S8A. Sites lying within annotated small-RNA genes were recorded separately, together with the distance from the called edge to the nearest annotated 3′ end of that gene (Table S8B).

### Precision of RNAP-protected RNA 3′ ends at mapped transcript ends

For each anchor position, read 3′ ends were counted in a 25-nt window beginning at the anchor and extending in the direction of transcription, and the statistic was the fraction of those ends lying exactly on the anchor. Read 3′ ends were taken from the same nucleotide-resolution assignment used for pause detection, pooled within genotype across the three wild-type libraries (L193–L195) and the two ΔyacL libraries (L243 and L244). Three anchor sets were used. The first was the experimentally measured coordinate nearest each accumulation site, where one lay within 5 nt on the same strand, taken as the union of the remapped intrinsic-terminator and processing-site coordinates and the SEnd-seq termination sites. These coordinates were read from the peak table rather than from the reclassified site table, whose position column does not agree with the called edge for every site. The second and third anchor sets were the SEnd-seq intrinsic and Rho-dependent termination sites, in each case after removing every position within 5 nt of any of the 86 called sites, so that the two reference sets are independent of the accumulation sites. An anchor was measurable where at least 30 read 3′ ends lay in its window. Windows containing more than 300 ends were subsampled to 300 by a hypergeometric draw under a fixed seed, so that fractions are not compared across very different depths. Genotypes were compared by exact paired sign test across the anchors measurable in both, with tied pairs excluded; the number of anchors entering each test is given in the Figure 3 legend.

### Enrichment of accumulation sites at annotation

For sites assigned to no class, the distance to the nearest feature of any consulted annotation on the transcribed strand was recorded; the 16 unclassified sites lay a median of 653 nt from the nearest such feature, and none within 25 nt. Enrichment was assessed against 10,000 sets of 86 random positions, matched for strand composition and drawn from positions with a mean wild-type coverage of at least 0.5 rpm per nucleotide, which excludes the untranscribed genome in which a site could not have been called; p is the proportion of null sets reaching the observed count. Transcript 3′ ends, taken as the union of the SEnd-seq 3′ ends, the RegulonDB terminators and annotated gene 3′ ends, were enriched 57-fold, with 58 of the 86 sites lying within 5 nt of one against 1.0 expected (p < 10⁻⁴). Transcription start sites and gene 5′ ends were not enriched: 3 of 86 lay within 25 nt of an annotated start site against 2.5 expected (1.2-fold, p = 0.45), and 5 within 25 nt of a gene 5′ end against 3.9 expected (1.3-fold, p = 0.36).

### Flux past accumulation sites

To measure the fraction of elongating polymerase passing each site independently of how much polymerase was held there, coverage was averaged over an 80 nt window ending 200 nt before the 5′ boundary of the accumulation plateau, the arriving elongating body, and over 50 to 150 nt past the called edge, the body downstream; the ratio of the two is the fraction of arriving polymerase still present beyond the site. The 200 nt setback is required because the accumulation extends an upstream shoulder approximately 100 nt back from the plateau. The accumulation site itself lies in neither window, and because the ratio is formed within each library no size factors are needed. Sites were measurable where the arriving body reached 1 rpm per nucleotide in both genotypes, which 34 of the 86 did. Medians were 0.249 in wild type and 0.224 in Δ*yacL*, a 1.08-fold difference (95% confidence interval 0.71 to 1.39), lower in Δ*yacL* at 16 of 34 sites, paired Wilcoxon p = 0.75; the two genotypes are equivalent within 1.5-fold by two one-sided tests (p = 0.002).

### RNAP Occupancy across Δ*yacL* retention sites

To estimate the fraction of total RNA polymerase occupancy associated with Δ*yacL* retention sites, pooled coverage was summed within windows extending ±25 nt or ±50 nt around each site and divided by the corresponding genome-wide coverage total for the same genotype. Because coverage represents nucleotide-level polymerase occupancy, these sums estimate the fraction of total polymerase signal associated with a defined genomic feature. Overlapping windows were merged before summation to prevent double-counting. Analyses were performed separately for the 86 Δ*yacL* accumulation sites, the 1,540 SEnd-seq termination sites, and the union of both sets.

### Pause detection in NusG-depleted libraries

Because transcriptional pausing is reported by the position of the RNA polymerase active site, pausing analyses were performed using nascent RNA 3′ ends rather than read-depth coverage. For each +arabinose library, alignments were reduced to the single genomic position corresponding to the RNA 3′ end, assigned as described above. Counts were accumulated separately for each strand across the NC_000913.3 genome. Analyses included three wild-type libraries (L193–L195), two Δ*yacL* libraries (L243 and L244), three *nusG*-depletion libraries (L230–L232), and three Δ*yacL nusG*-depletion libraries (L239, L240, and L282). For each genomic position, a pause score was calculated following Yakhnin et al. (2023) as the number of RNA 3′ ends at that position divided by the mean count across a ±100-nt flanking region, excluding the central seven nucleotides. Significance was assessed using a one-sided binomial test followed by Benjamini-Hochberg correction. Because sequencing depth varied more than five-fold between libraries, all libraries were down-sampled by binomial sampling to a common depth of 13,353,000 RNA 3′ ends before pause scoring. At this depth, large numbers of positions achieve statistical significance because the distribution of RNA 3′ ends is intrinsically irregular. Consequently, comparisons focused on matched genomic positions rather than total counts of significant pauses.

Positions within rRNA, tRNA, and ncRNA loci, together with the 86 Δ*yacL* retention intervals (plus a 25-nt flanking margin), were excluded from analysis. The final mask covered 1.46% of the genome. Analyses were restricted to protein-coding regions on the transcribed strand and to positions supported by at least 50 flanking-background RNA 3′ ends in every library, yielding a common test set of 2,346,074 positions. A position was classified as a gained pause when all libraries of a genotype exceeded all wild-type libraries, the mean increase exceeded 1 log₂ unit, and the pause score reached at least 5. False-discovery rates were estimated empirically using label-swapped controls in which the complete pipeline was rerun on all genotype assignments preserving group size. Additional controls included leave-one-out analyses and evaluation of pause scores on label-swapped null sets. Sequence context was quantified as nucleotide frequencies from −15 to +5 relative to the RNA 3′ end. Read-length distributions were measured directly from alignments and compared against random genomic control positions matched within libraries. Neither sequence composition nor read length contributed to pause calling.

### NusG dependence of polymerase accumulation sites

Each of the 86 sites in the 25-fold set was scored in every genotype with the statistic that called it: the strand-aware 17-nt upstream window sum, taken as the minimum across that genotype’s replicates over the maximum across wild type, with the same pseudocount of 0.05 rpm per nucleotide. Size factors were estimated from the five derivation libraries alone, so that the depletion libraries could not influence the scale. Median enrichment over wild type was 50.2-fold in Δ*yacL* cells, 1.14-fold in NusG-depleted cells and 0.90-fold in Δ*yacL* NusG-depleted cells; all 86 sites reached the 25-fold calling threshold in Δ*yacL* and none did so in either depleted background (McNemar exact p = 1.3 × 10⁻²⁶ for each). Mean log₂ enrichment in both depleted backgrounds was statistically equivalent to wild type within ±1 log₂ unit (two one-sided tests, p = 1.2 × 10⁻⁶ for NusG depletion and 2.5 × 10⁻⁹ for the double). Because a site must be present in every replicate of a genotype and absent from every wild-type replicate, this rule is anti-conservative as evidence of absence; sites are therefore reported as not detected rather than absent, and the rule of three bounds the undetected rate at 3.5% of the set. The 40-fold and 80-fold sets gave the same result (Figure S8B).

To test whether the depleted backgrounds accumulate polymerase elsewhere instead, the complete calling procedure was repeated genome-wide at the same 25-fold threshold, with each depleted background as the test genotype against the same three wild-type libraries and with its own label-swap null obtained by exchanging the genotype labels. NusG depletion yielded 16 sites against a null of 14 (FDR 0.88, 95% confidence interval 0.48–1.47), and the Δ*yacL* NusG-depleted background 12 against 13 (FDR 1.08, 0.58–1.85). Neither is distinguishable from its null, and none of the positions called lay within 25 nt of one of the 86 accumulation sites (Figure S8C).

### Quantification of gene occupancy for analysis of Δ*yifE* effects

Gene-level occupancy was quantified using featureCounts v2.1.1 ^80^ against a SAF annotation derived from the NC_000913.3 genome annotation ^92^. Reads were assigned to the strand opposite the sequenced read (-s 2) and required a mapping quality of MAPQ ≥ 30 (-Q 30), the same threshold used for coverage and peak calling. Counting was performed simultaneously across 32 aligned libraries and 4,506 annotated genes. The Δ*yifE* comparison included 13 libraries comprising seven wild-type and six Δ*yifE* samples. Thirty-seven genes overlapped one or more accumulation intervals from the Δ*yacL* 25-fold site set (86 sites). For these genes, occupancy estimates were corrected to prevent localized polymerase accumulation from disproportionately influencing gene-level measurements. Each interval was defined by the accumulation region associated with a called site, clipped to the corresponding gene body. Correction was performed by interpolation. Coverage within the accumulation interval was replaced by the mean coverage of the same gene outside the interval, and gene counts were multiplied by the ratio of interpolated to observed occupancy. This procedure adjusted occupancy estimates without removing reads from the dataset. Genes with fewer than 10 reads summed across all 13 libraries were excluded from downstream analyses, leaving 4,431 of 4,506 genes for statistical testing.

### Differential occupancy between wild type and Δ*yifE*

Differential occupancy analysis was performed using PyDESeq2 v0.5.4 ^81^ with the design formula:

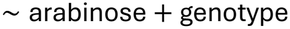

The effect of genotype was assessed using a Wald test comparing Δ*yifE* and wild-type samples, while arabinose induction was included as a blocking factor because it altered genome-wide occupancy and the experimental design was unbalanced for induction status. Adjusted p values were obtained using the Benjamini-Hochberg procedure.

### Separation of direct and indirect responses in Δ*yifE*

Regulatory interactions and transcription-unit membership were taken from RegulonDB ^57^. Each regulon was expanded by propagating the regulator assignment of every promoter through the TUSet transcription units, so that each gene of a transcription unit inherits the regulators of the promoters that drive it. Assignment by first gene alone undercounts, because most RegulonDB promoters are annotated against the first gene of their unit. Enrichment of each regulon was evaluated by one-sided Fisher exact test with Benjamini-Hochberg correction, separately against all 441 genes called up in the mutant and all 460 called down, in each case against every tested gene as background.

A regulator was treated as the source of a secondary response only if it encoded a DNA-binding transcription factor and its own gene moved in the same direction in the mutant (adjusted p < 0.05). Small-RNA regulators were excluded because they act after initiation and do not raise polymerase occupancy at a target promoter, and ppGpp was excluded because it is not a transcription factor. Four regulators met both conditions among the genes called up and four amongst those called down, each listed with its members and adjusted p value in Table S10A. MarA qualified on the un-propagated 60-gene regulon but not after propagation (14 of 90, adjusted p = 0.50) and is not treated as a source. The FlhDC was the only regulon that contained a subset of genes moving in the opposite direction in terms of polymerase occupancy placing 5 of its 100 tested members among the down-genes against 52 among the up-genes (Table S10A). Genes were classified as indirect if they belonged to one of these regulons and, if not, as proposed direct targets (Table S10B).

### Promoter strength in Δ*yifE* perturbed genes

Promoter annotations were obtained from RegulonDB ^57^ and, for this analysis, restricted to σ⁷⁰-dependent promoters carrying both annotated −10 and −35 elements (1,916 promoters, 1,438 gene units). Position weight matrices for the two hexamers were built from promoters with curated transcription start sites, with a pseudocount of 0.25 per nucleotide, and hexamers were scored as log-odds values against a uniform background.^93^ All promoters were rescored from sequence rather than from the annotated hexamer positions, because promoters with and without curated start sites are annotated by different procedures and have substantially different score distributions.

The two elements were scored on separate alignments, each anchored to the mapped start site, and were not chosen as a pair. The −10 score is that of the highest-scoring hexamer beginning 10 to 14 nt upstream of the start site, two nucleotides of slack about the canonical −12 to −7 register; the −35 score is obtained the same way on its own window. Each score was expressed as a percentile among all 1,916 promoters.

To remove any choice about which promoter represents a gene, the primary analysis uses only the 1,049 tested genes that carry a single annotated σ⁷⁰ promoter. Two further aggregations were run as controls. Taking all 1,818 promoters of all 1,372 tested genes that carry one and permuting genes rather than promoters, so that the promoters of a gene move together, 100,000 gene-clustered permutations give p = 2.2 × 10⁻⁴; assigning each gene its strongest promoter gives the same direction. The Spearman correlation between −10 percentile and fold change over all tested genes is a trend only (rho = −0.06, p = 0.045 unclustered and p = 0.080 after clustering by gene) and is therefore not presented as the result, 48.0, 48.5 and 40.4 for the rising, unchanged and falling sets, Mann-Whitney p = 0.042, a separation in the opposite direction to the −10 that does not survive correcting for the two elements tested (Figure S10B).

Sigma-class assignment. Each gene was given the sigma factors of every promoter that drives it, taken from the RegulonDB promoter annotation and propagated through the TUSet transcription units in the same way as regulon membership, so a gene driven by promoters of more than one class belongs to each. Fold changes were then compared between classes without a fold-change cut. The tested classes and their sizes are given in Table S10C.

### Whole-cell sample preparation for DIA proteomics

Biological replicates were grown as described for RNA-seq sample preparation. Briefly, five independent cultures of each strain were grown in LB medium to an OD of 0.6. For each replicate, 10 mL of culture was harvested by centrifugation (2,000 × *g*, 10 min, 4°C). Cell pellets were resuspended in 1 mL ice-cold PBS and transferred to microcentrifuge tubes. Cells were collected by centrifugation (5,000 × *g*, 1 min, 4°C), and the resulting pellets were weighed. Samples corresponding to 1.5 mg wet cell biomass were transferred to fresh tubes, harvested by centrifugation, and stored at −80°C until preparation for DIA mass spectrometry. Cell pellets corresponding to 1.5 mg wet cell biomass were resuspended in 100 μL lysis buffer consisting of 8 M urea, 50 mM HEPES, and 0.5% (w/v) sodium deoxycholate (N. Samples were vortexed briefly and lysed by sonication using a 120-W probe sonicator equipped with a small probe operated at 60% power for 3-5 s. Lysates were clarified by centrifugation (25,000 × *g*, 15 s), and samples were inspected to verify the absence of a visible pellet, indicating complete cell lysis and solubilization. Clarified lysates were subsequently processed for protein digestion and DIA mass spectrometry.

### Protein abundances by DIA mass spectrometry

Samples were acquired using an Evosep One coupled to a timsTOF HT mass spectrometer (Bruker) operated in positive-ion dia-PASEF mode. The Evosep 30-samples-per-day method used a 44 min acquisition period. The acquisition mass range was *m/z* 100 to 1700 and the ion mobility range was 1/K0 0.7 to 1.3 V s cm-2. TIMS accumulation and ramp times were both approximately 100 ms. Each cycle comprised one MS1 frame and eight dia-PASEF frames containing 21 isolation windows of 25 Th, spanning precursor *m/z* 475 to 1000, with a cycle time of approximately 0.96 s. Data were acquired with timsTOF software version 6.0.6.

Data from the *Escherichia coli* d*yacL*/d*yifE* dataset (*n=20*) and the *S. enterica* wild-type dataset (*n=5*) were processed separately with DIA-NN version 2.6.1^68^ using *in silico* predicted spectral libraries generated from UniProt reference proteomes. The *E. coli* K-12 library (taxon identifier 83333) comprised 593,948 precursors in 221,987 elution groups, covering 4,556 proteins and 4,519 genes. The *S. enterica* LT2 library (UP000001014; taxon identifier 99287) contained 1,321,749 precursors in 420,901 elution groups (targets and decoys), covering 4,528 proteins and 4,514 genes. Both analyses used *in silico* digestion with Trypsin/P, with N-terminal methionine excision enabled. Shared search parameters were as follows: maximum peptide length of 30 residues, precursor *m/z* 300 to 1800, precursor charge 1-4, and fragment *m/z* 200-1800. Carbamidomethylation of cysteine was specified as a fixed modification and methionine oxidation as a variable modification. MS1 and MS2 mass accuracies were fixed at 15 ppm, and the scan window was determined automatically. For *E. coli*, up to one missed cleavage was allowed, the minimum peptide length was seven residues, and at most one variable modification per precursor was permitted. Match-between-runs was disabled. For *S. enterica*, up to two missed cleavages were allowed, the minimum peptide length was six residues, and N-terminal acetylation (UniMod:1; site specification *n) was included as an additional variable modification, allowing at most two variable modifications per precursor. A first search generated a refined library retaining predicted spectra with empirically aligned retention times (*--rt-profiling*); the five *S. enterica* runs were then reanalyzed using this library with match-between-runs enabled.

*E. coli* quantification used MaxLFQ with retention-time-dependent cross-run normalization, whereas *S. enterica* quantification used QuantUMS with cross-run normalization. Output from both analyses was filtered at 1% FDR. For *E. coli*, the run-specific protein-group q-value threshold for exported quantitative matrices (*--matrix-spec-q*) was 0.001 (0.1%). For *S. enterica*, the exported precursor matrix applied 1% precursor and protein-group FDR filters; protein-group, gene-group, and proteotypic gene-level quantitative matrices were also exported.

### Comparative whole-cell proteome analysis

Whole-cell DIA proteomics data were obtained from the processed wild-type against D*yacL* comparison, which reports log₂-normalized protein intensities, moderated log₂ fold changes, and Benjamini-Hochberg adjusted p values for five wild-type and five Δ*yacL* biological replicates. Because the processed output reports fold changes as wild type relative to mutant, all fold changes were inverted such that positive values indicate increased abundance in Δ*yacL* cells. Proteins were considered quantifiable only if detected in at least four of five replicates in both genotypes. Proteins detected exclusively in one genotype were excluded because fold-change estimates from imputed values are not measured ratios. This filtering yielded a final dataset of 2,805 quantifiable proteins. Proteins were called ‘changed’ at an absolute fold change of at least 1.5 with an adjusted p below 0.05, which gives 223 changed proteins (Table S9A).

Whole-cell DIA proteomics of the Δ*yifE* (*maoP*) strain against wild type were taken from the processed wild-type against Δ*yifE* comparison, five biological replicates of each genotype, which reports log₂-normalized protein intensities, moderated log₂ fold changes and Benjamini-Hochberg adjusted p values. Fold changes are negated and proteins called quantifiable exactly as for the Δ*yacL* comparison above, giving 2,834 quantifiable proteins. 724 proteins change at least 1.5-fold at an adjusted p below 0.05, 308 up and 416 down, of 1,687 reaching that p without a fold criterion. The flagellar and chemotaxis block was defined by gene name, as the genes whose names begin *flg*, *fli*, *flh*, *mot* or *che* together with *tar*, *tsr*, *trg* and *aer*, and not as the FlhDC regulon, which also carries repressed and non-flagellar members; 41 of these proteins are quantified and all 41 rise (median log₂ +1.62, Mann-Whitney p = 2.6 × 10⁻^27^). Each changed protein was additionally scored against the RNET-seq differential by comparing the sign of its fold change with the sign of the same gene’s occupancy change, where that gene reaches an adjusted p below 0.05.

### Proteome comparison with the transcriptome

Proteomic measurements were compared directly with RNA-seq measurements obtained from the same biological samples (five biological replicates per genotype; DESeq2 analysis). Gene-level measurements were matched between datasets using locus identifiers. The direction of the RNA-seq contrast was verified using the deleted gene *yacL* (b0119). Gene-level correspondence was assessed by Spearman correlation and by concordance of direction, counting the differentially abundant proteins that change the same way in the RNA-seq against the number expected from the marginal counts; each regulon was additionally tested at RNA level for a directional shift, a tie-corrected Mann-Whitney test of its members’ fold changes against all other genes. Table S9B gives the gene-level comparison and Table S9C the accumulation-site genes against transcript abundance.

### Salt sensitivity assays using the Miles and Misra method^94^

Overnight cultures were diluted 1:100 into fresh Lennox LB medium and grown at 37°C with shaking to OD_600_ = 1.0. Cultures were subjected to ten-fold serial dilutions in PBS, and 5 μL of each dilution was spotted onto Lennox LB agar plates. Plates consisted either of standard Lennox LB agar or Lennox LB agar supplemented with NaCl to a final concentration of 1 M. Plates were incubated at 37°C and growth was assessed by comparing colony formation across the dilution series.

### Swimming motility assays

For swimming motility assays, *Salmonella enterica* serovar Typhimurium strain SJW1103 carrying pTrc99A-derived expression plasmids was used. *In trans* overexpression of the indicated proteins from pTrc99A ^63^ derivatives was performed as described previously ^95^. Cultures were grown overnight in LB medium supplemented with ampicillin (100 μg/mL) at 37°C with shaking. Overnight cultures were diluted 1:100 into fresh LB medium containing ampicillin (100 μg/mL) and grown at 37°C with shaking to OD₆₀₀ = 1.0. Two microliters of culture were inoculated into the center of soft-agar motility plates containing 10 g/L tryptone, 5 g/L NaCl, 0.3% agar, ampicillin (100 μg/mL), and IPTG (100 μM). Plates were incubated at 37°C for 4–6 h unless otherwise stated, and swimming motility was assessed from the diameter of bacterial migration from the point of inoculation.

### Immunoblotting

Cells were grown to OD_600_= 1.0 and harvested by centrifugation (10,000 × *g*, 5 min, 4°C). Cell pellets were resuspended directly in 2× Laemmli sample buffer and boiled for 8 min. A total of 4 μL of each sample was loaded onto SDS-polyacrylamide gels. Following SDS-PAGE, proteins were transferred to 0.2 μm nitrocellulose membranes.

Membranes were blocked in PBST containing 3% (w/v) bovine serum albumin (BSA) for 1 h at room temperature and subsequently incubated with polyclonal anti-Myc (1:1000) or anti-GroEL (1:80,000) antibodies, as indicated. Membranes were washed in PBST and incubated with the appropriate horseradish peroxidase-conjugated secondary antibodies. Bound antibodies were visualized by enhanced chemiluminescence (ECL) and imaged using a Bio-Rad chemiluminescence imaging system.

### Family census and taxonomic distribution

The taxonomic distributions of YacL, YifE (MaoP), HelD, RapA, and δ were determined using Pfam family assignments: PF06062 (YacL), PF04219 (YifE/MaoP), PF30804 (HelD), PF12137 (RapA_C), and PF05066 (d). Family members were retrieved from UniProtKB using Pfam cross-references and filtered by sequence length to exclude fragments and fusion proteins (YacL, 100–145 aa; YifE, 95–150 aa; HelD, 600–900 aa; RapA, 800–1,150 aa; δ, 130–260 aa, with at least 25% D+E in the last 60 residues). UniProt entries were reduced to unique organisms using NCBI taxonomic identifiers, and taxonomy was parsed at the phylum, class, and order levels. Organisms lacking order-level assignments were excluded. Family prevalence was calculated relative to a reference organism set defined independently for each order. This denominator comprised all organisms in the order carrying either an annotated RpoB protein (PF00562) or one of the five queried families. The union is needed because RpoB annotation is incomplete in some orders. Prevalence is reported as the fraction of UniProt-represented organisms within an order that encode a given family. Orders represented by fewer than ten organisms were excluded from graphical display and are listed separately in Table S11. The final dataset contained 63 bacterial orders. The taxonomic figure is presented as an NCBI taxonomy-based cladogram organized by phylum, class, and order. Branch lengths do not represent evolutionary distance. Partial PF06062 matches identified in Myxococcales, Neisseriales, Pseudanabaenales, and Oscillatoriales were excluded from the YacL census. These sequences exhibited low similarity to experimentally characterized YacL proteins (16.5–29.4% identity to *S. enterica* YacL) and failed to localize confidently to the experimentally defined binding site in AlphaFold3 co-folding analyses.

## QUANTIFICATION AND STATISTICAL ANALYSIS

### RNETseq false-discovery estimation

False-discovery rates were estimated empirically by repeating each analysis on label-swapped data. The rate was calculated as the ratio of null to observed sites, and 95% confidence intervals were estimated from the null counts using exact Poisson intervals.

