## Supplementary_Figures for "RNA polymerase occlusion factors restrict nucleic-acid engagement"

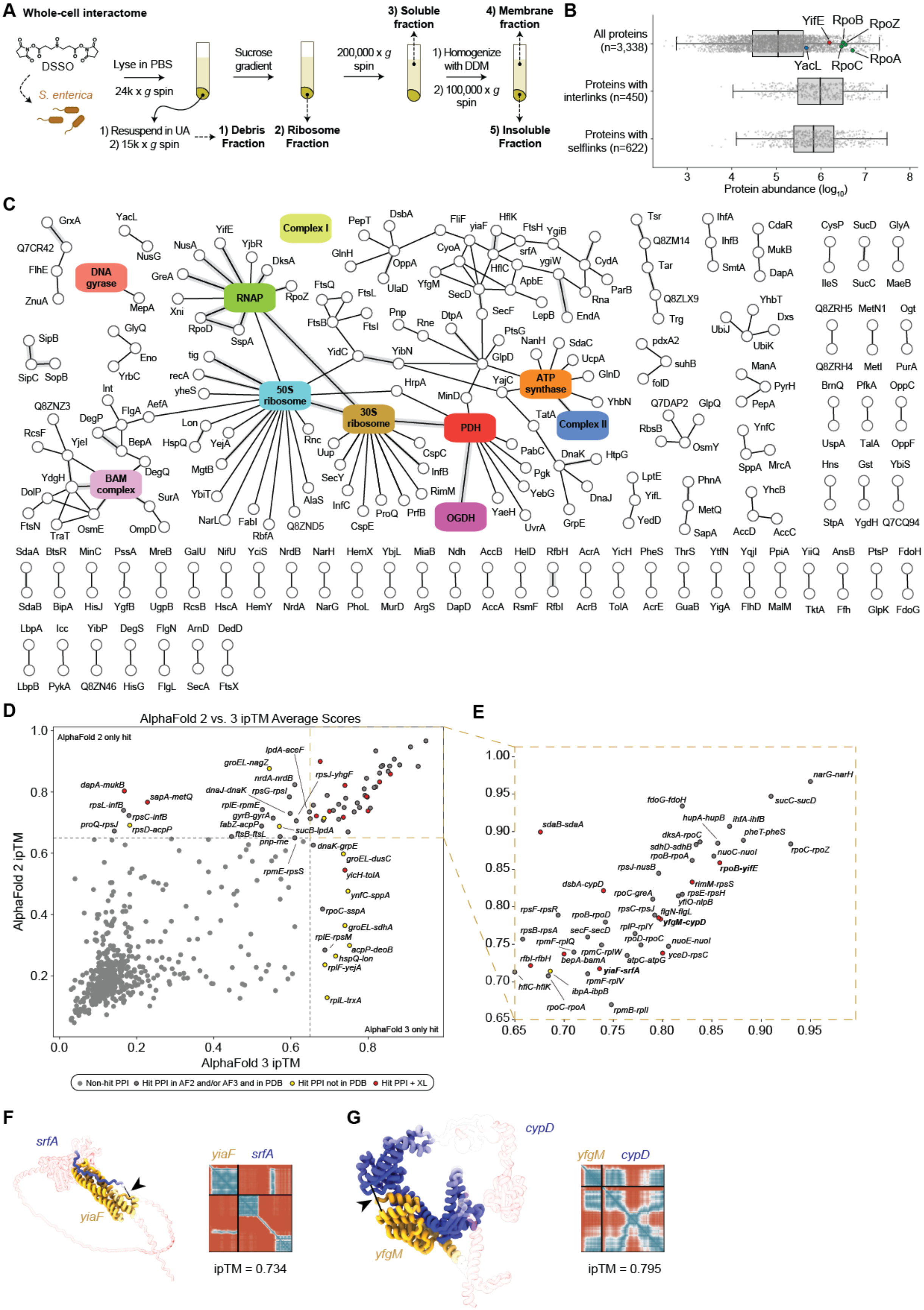

A
Whole-cell interactome
DSSO
S. enterica
Lyse in PBS
24k x g spin
1) Resuspend in UA
2) 15k x g spin
1) Debris Fraction
Sucrose gradient
2) Ribosome Fraction
200,000 x g spin
3) Soluble fraction
1) Homogenize with DDM
2) 100,000 x g spin
4) Membrane fraction
5) Insoluble Fraction
B
All proteins (n=3,338)
Proteins with interlinks (n=450)
Proteins with selflinks (n=622)
YifE
RpoB
RpoZ
YacL
RpoC
RpoA
3
4
5
6
7
8
Protein abundance ($log_{10}$)
C
GrxA
Q7CR42
FlhE
ZnuA
YacL
NusG
DNA gyrase
MepA
SipB
SipC
SopB
GlyQ
Eno
YrbC
Complex I
RNAP
YifE
NusA
YjbR
DksA
GreA
RpoZ
Xni
RpoD
SspA
50S ribosome
tig
recA
yheS
AefA
Lon
HspQ
YejA
MgtB
YbiT
NarL
FabI
RbfA
Q8ZND5
AlaS
Rnc
Int
FlgA
DegP
BepA
DegQ
Q8ZNZ3
RcsF
YjeI
YdgH
BAM complex
DolP
FtsN
TraT
OsmE
SurA
OmpD
30S ribosome
Uup
SecY
InfC
CspE
ProQ
PrfB
RimM
InfB
CspC
FtsQ
FtsL
FtsB
FtsI
YidC
YibN
HrpA
PepT
DsbA
GlnH
OppA
UlaD
FliF
yiaF
CyoA
YfgM
SecD
HflK
FtsH
srfA
HflC
YgiB
ygiW
ApbE
CydA
ParB
Rna
LepB
EndA
SecF
Pnp
Rne
DtpA
PtsG
GlpD
MinD
YajC
NanH
SdaC
UcpA
GlnD
YhbN
ATP synthase
Complex II
TatA
PDH
OGDH
PabC
Pgk
YebG
YaeH
UvrA
DnaK
HtpG
DnaJ
GrpE
Tsr
Q8ZM14
Tar
Q8ZLX9
Trg
IhfA
IhfB
SmtA
CdaR
MukB
DapA
YhbT
UbiJ
Dxs
UbiK
pdxA2
suhB
folD
ManA
PyrH
PepA
Q7DAP2
GlpQ
RbsB
OsmY
YnfC
SppA
MrcA
LptE
YifL
YedD
PhnA
MetQ
SapA
YhcB
AccD
AccC
CysP
IleS
SucD
SucC
GlyA
MaeB
Q8ZRH5
Q8ZRH4
MetN1
MetI
Ogt
PurA
BrnQ
UspA
PfkA
TalA
OppC
OppF
Hns
StpA
Gst
YgdH
YbiS
Q7CQ94
SdaA
SdaB
BtsR
BipA
MinC
HisJ
PssA
YgfB
MreB
UgpB
GalU
RcsB
NifU
HscA
YciS
HemY
NrdB
NrdA
NarH
NarG
HemX
PhoL
YbjL
MurD
MiaB
ArgS
Ndh
DapD
AccB
AccA
HelD
RsmF
RfbH
RfbI
AcrA
AcrB
YicH
TolA
PheS
AcrE
ThrS
GuaB
YtfN
YigA
YqjI
FlhD
PpiA
MalM
YiiQ
TktA
AnsB
Ffh
PtsP
GlpK
FdoH
FdoG
LbpA
LbpB
Icc
PykA
YibP
Q8ZN46
DegS
HisG
FlgN
FlgL
ArnD
SecA
DedD
FtsX
D
AlphaFold 2 vs. 3 ipTM Average Scores
AlphaFold 2 ipTM
1.0
0.8
0.6
0.4
0.2
AlphaFold 2 only hit
dapA-mukB
sapA-metQ
rpsL-infB
rpsC-infB
proQ-rpsJ
rpsD-acpP
lpdA-aceF
groEL-nagZ
nrdA-nrdB
rpsJ-yhgF
dnaJ-dnaK
rpsG-rpsI
rplE-rpmE
gyrB-gyrA
fabZ-acpP
sucB-lpdA
ftsB-ftsL
pnp-rne
rpmE-rpsS
dnaK-grpE
groEL-dusC
yicH-tolA
ynfC-sppA
rpoC-sspA
groEL-sdhA
rplE-rpsM
acpP-deoB
hspQ-lon
rplF-yejA
rplL-trxA
AlphaFold 3 only hit
0.0
0.2
0.4
0.6
0.8
AlphaFold 3 ipTM
Non-hit PPI
Hit PPI in AF2 and/or AF3 and in PDB
Hit PPI not in PDB
Hit PPI + XL
E
1.00
0.95
0.90
0.85
0.80
0.75
0.70
0.65
narG-narH
sucC-sucD
fdoG-fdoH
hupA-hupB
ihfA-ihfB
sdaB-sdaA
dksA-rpoC
pheT-pheS
sdhD-sdhB
nuoC-nuoI
rpoC-rpoZ
rpoB-rpoA
rpoB-yifE
rpsJ-nusB
dsbA-cypD
rimM-rpsS
rpoC-greA
rpsE-rpsH
yfiO-nlpB
rpsF-rpsR
rpoB-rpoD
rpsC-rpsJ
flgN-flgL
yfgM-cypD
rpsB-rpsA
secF-secD
rplP-rplY
rpmF-rplQ
rpoD-rpoC
nuoE-nuoI
rpmC-rplW
rfbI-rfbH
bepA-bamA
atpC-atpG
yceD-rpsC
yiaF-srfA
hflC-hflK
rpmF-rplV
ibpA-ibpB
rpoC-rpoA
rpmB-rplI
0.65
0.70
0.75
0.80
0.85
0.90
0.95
F
srfA
yiaF
yiaF
srfA
ipTM = 0.734
G
cypD
yfgM
yfgM
cypD
ipTM = 0.795

**Figure S1. The DSSO crosslink interactome of S. enterica and an AlphaFold screen of the cross-linked protein pairs. Related to Figure 1.**

**(A)** Workflow schematic depicting the proteome fractionation of DSSO-crosslinked *S. enterica* to yield five primary fractions that were subsequently digested, fractionated further, and analyzed by XLMS.

**(B)** DIA protein abundance distributions ($\log_{10}$, n = 5) for *S. enterica* proteome, and subsets for proteins with inter- or intramolecular crosslinks. RNAP subunits, YifE, and YacL are highlighted.

**(C)** The DSSO crosslink interactome of *S. enterica*. Each node represents a protein. Edge width indicates the number of interprotein crosslinks. Selected complexes are grouped.

**(D, E)** Scatterplot for the average ipTM scores for both AlphaFold 2 (AF2, y-axis) and AlphaFold 3 (AF3, x-axis) for given binary protein pairs. PPIs with a top-3 model average ipTM above 0.65 for either AF2 or AF3 predictions are considered hits. PPIs without a corresponding PDB annotation are colored in yellow. Of these hits, those where at least three of the five AF2 models contain a crosslink that agrees with structure (< 30 Å Cα-Cα) and in a region of high confidence (< 15 Å PAE) are colored in red. PPIs predicted as hits using both AF2 and AF3 are highlighted within the golden plot. The boxed region in (D), enlarged in (E), shows pairs above the 0.65 ipTM threshold in both methods.

**(F,G)** Top-scoring AF2 models of YiaF–SrfA and YfgM–CypD, with satisfied DSSO restraints (< 30 Å Cα-Cα) marked in black by arrowheads. Chains are colored by increasing PAE (predicted alignment error) from blue or orange through white to red. PAE plots and ipTM scores appear below each model.

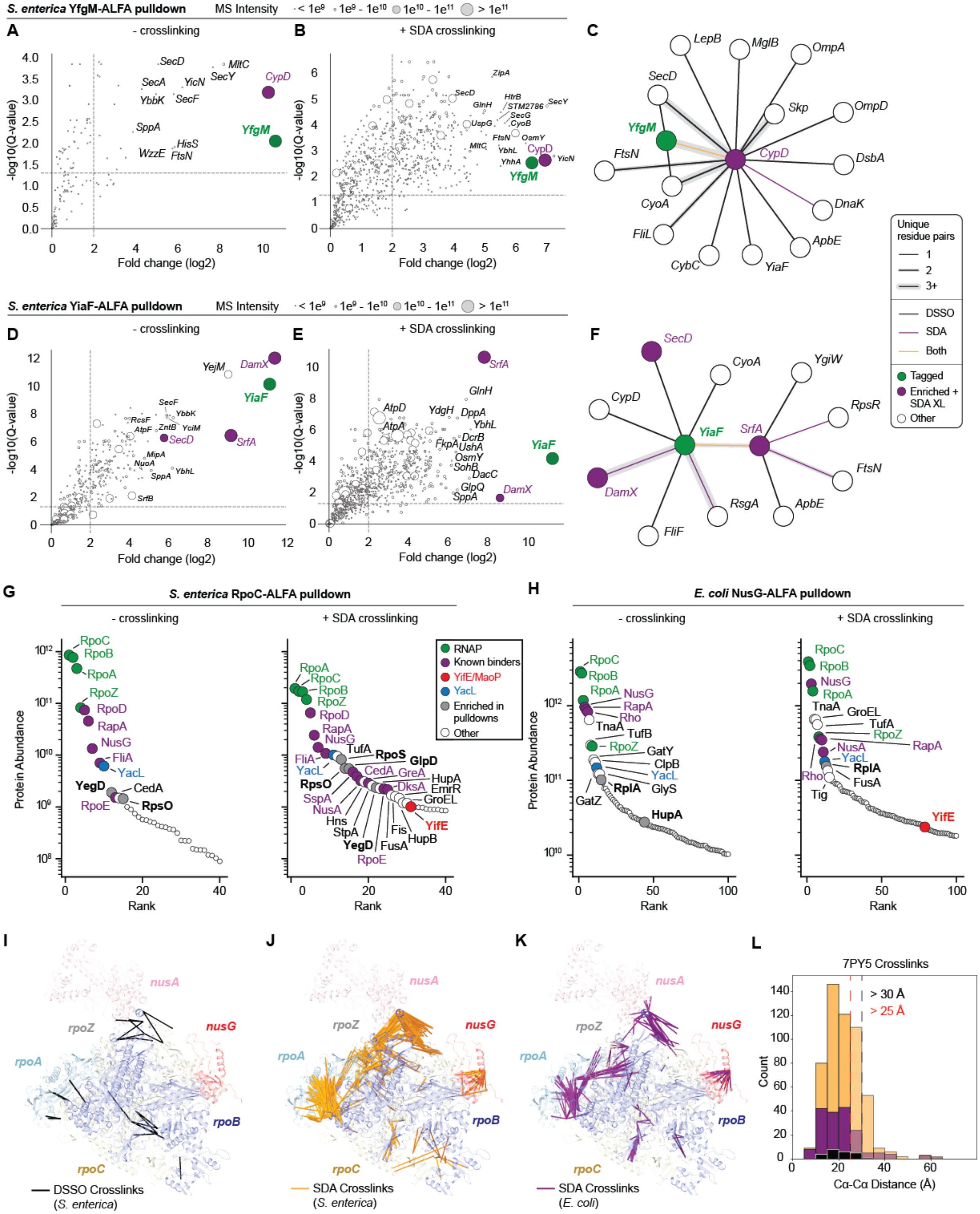


**Figure S2. Affinity pull-downs and crosslinking MS validate the RNAP and membrane-protein interactions. Related to Figure 1.**

**(A, B)** Protein enrichment in YfgM–ALFA pulldowns relative to untagged controls, without crosslinking (A) or after in-cell SDA crosslinking (B). Circle size indicates protein abundance. Green marks the bait, purple marks enriched proteins with SDA crosslinks, and white marks other proteins.

**(C)** Crosslinks involving YfgM or CypD. Edge width indicates crosslink count. Black marks DSSO-only links, purple marks PhIX-MS-only links, and gold marks links detected by both methods. CypD was enriched in both pulldowns and crosslinked to YfgM by both methods.

**(D-F)** Corresponding pulldowns and crosslink network for YiaF–ALFA. SrfA and DamX were enriched in both pulldowns. Both methods detected YiaF–SrfA crosslinks. PhIX-MS also detected YiaF–DamX crosslinks.

**(G, H)** Ranked abundances of the top 40 proteins in S. enterica RpoC–ALFA pulldowns (G) and the top 100 in E. coli NusG–ALFA pulldowns (H), without crosslinking (left) or after in-cell crosslinking (right). YifE was enriched only after in-cell crosslinking.

**(I-K)** Crosslinks mapped onto the NusA–NusG elongation complex (PDB 7PY5). Black, S. enterica DSSO. Orange, S. enterica SDA. Purple, E. coli SDA.

**(L)** $C\alpha$–$C\alpha$ distance distributions for the crosslinks in (I-K). Dashed lines mark the distance cutoffs for SDA (25 Å, red) and DSSO (30 Å, black).

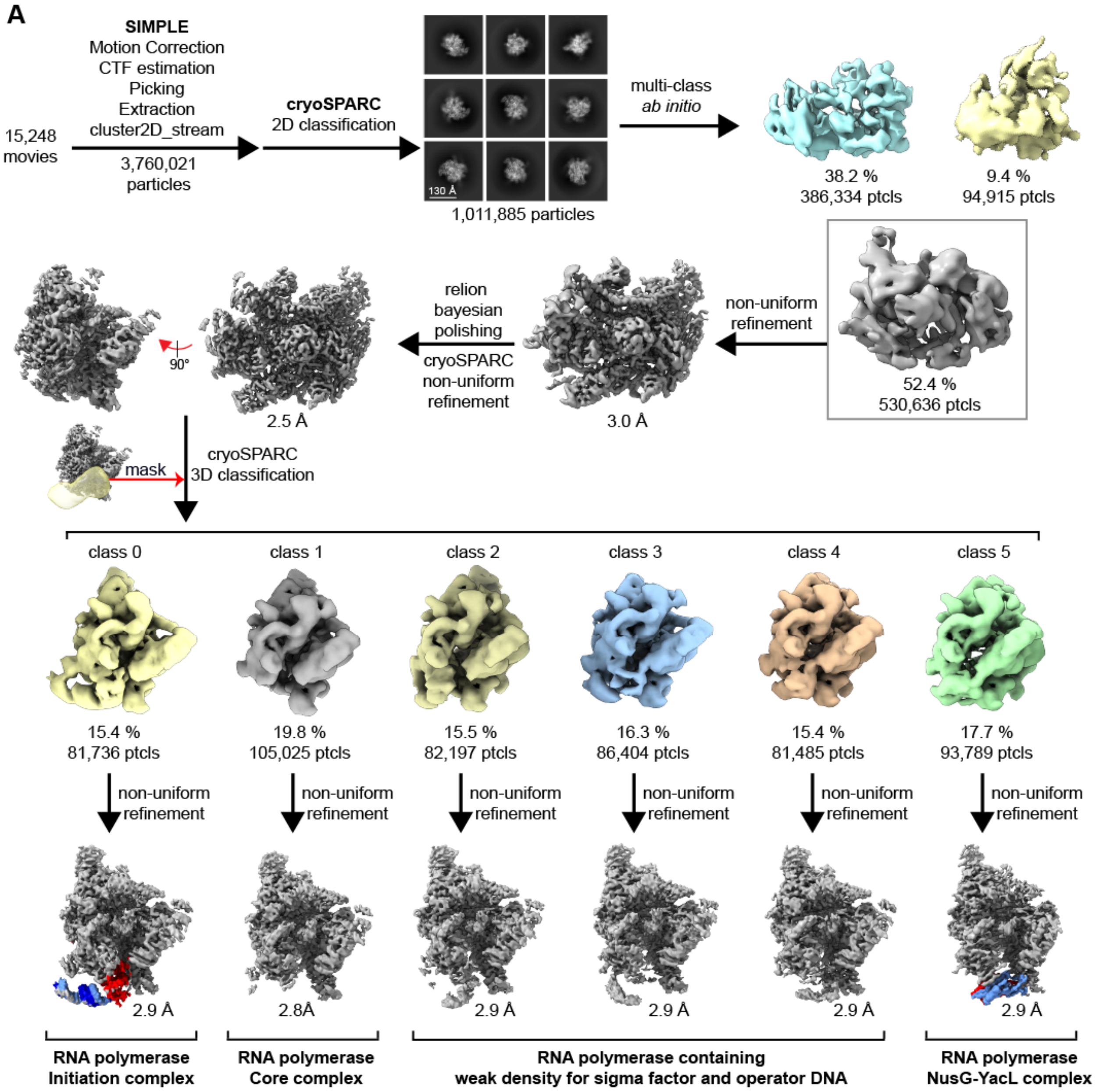



**Figure S3. Image-processing workflow used to resolve endogenous RNA polymerase complexes. Related to Figure 2.**

**(A)** A total of 15,248 movies were processed using SIMPLE for motion correction, CTF estimation, particle picking, and extraction, yielding 3,760,021 particles. Following cryoSPARC 2D classification, 1,011,885 particles were subjected to multi-class *ab initio* reconstruction. Particles belonging to the major RNA polymerase class were refined by cryoSPARC non-uniform refinement and RELION Bayesian polishing to generate a 2.5 Å reconstruction. Focused three-dimensional classification using a mask encompassing the nucleic-acid channel and associated factor-binding region separated six structural states: an RNA polymerase initiation complex (class 0; 15.4%), a core RNA polymerase complex (class 1; 19.8%), three classes containing weak density attributable to σ factor and operator DNA (classes 2-4; 15.4%, 16.3%, and 15.4%, respectively), and a NusG-YacL RNA polymerase complex (class 5; 17.7%). Final non-uniform refinement yielded reconstructions ranging from 2.8 Å to 2.9 Å resolution.

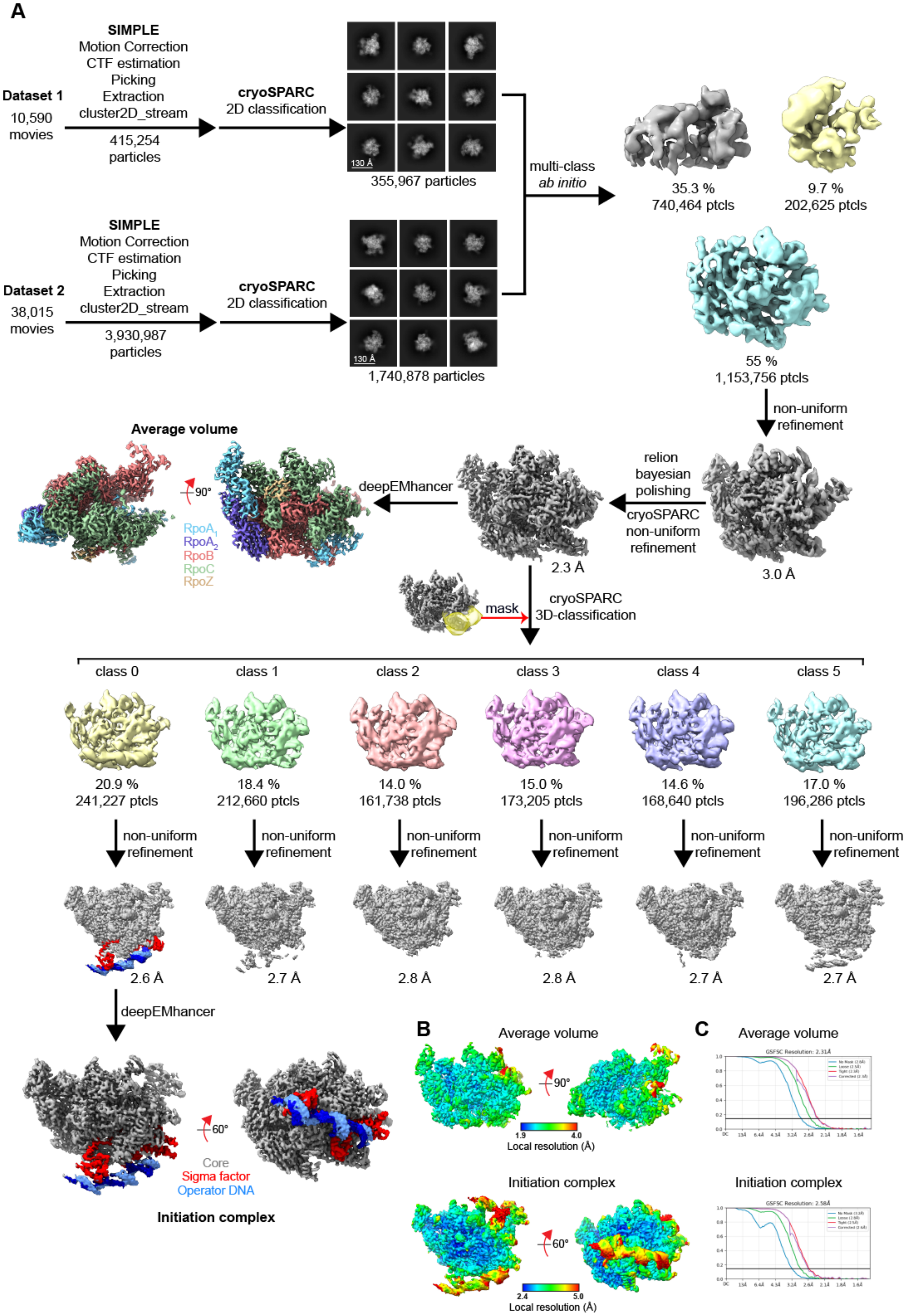

A
Dataset 1
10,590 movies
SIMPLE
Motion Correction
CTF estimation
Picking
Extraction
cluster2D_stream
415,254 particles
cryoSPARC
2D classification
130 Å
355,967 particles
Dataset 2
38,015 movies
SIMPLE
Motion Correction
CTF estimation
Picking
Extraction
cluster2D_stream
3,930,987 particles
cryoSPARC
2D classification
130 Å
1,740,878 particles
multi-class *ab initio*
35.3 %
740,464 ptcls
9.7 %
202,625 ptcls
55 %
1,153,756 ptcls
non-uniform refinement
3.0 Å
relion bayesian polishing
cryoSPARC non-uniform refinement
2.3 Å
deepEMhancer
Average volume
90°
$RpoA_1$
$RpoA_2$
RpoB
RpoC
RpoZ
mask
cryoSPARC 3D-classification
class 0
20.9 %
241,227 ptcls
non-uniform refinement
2.6 Å
class 1
18.4 %
212,660 ptcls
non-uniform refinement
2.7 Å
class 2
14.0 %
161,738 ptcls
non-uniform refinement
2.8 Å
class 3
15.0 %
173,205 ptcls
non-uniform refinement
2.8 Å
class 4
14.6 %
168,640 ptcls
non-uniform refinement
2.7 Å
class 5
17.0 %
196,286 ptcls
non-uniform refinement
2.7 Å
deepEMhancer
60°
Core
Sigma factor
Operator DNA
Initiation complex
B
Average volume
90°
1.9 4.0
Local resolution (Å)
Initiation complex
60°
2.4 5.0
Local resolution (Å)
C
Average volume
GSFSC Resolution: 2.31Å
No Mask (2.8Å)
Loose (2.5Å)
Tight (2.3Å)
Corrected (2.3Å)
1.0 0.8 0.6 0.4 0.2 0.0
DC 13Å 6.4Å 4.3Å 3.2Å 2.6Å 2.1Å 1.8Å 1.6Å
Initiation complex
GSFSC Resolution: 2.58Å
No Mask (3.2Å)
Loose (2.8Å)
Tight (2.5Å)
Corrected (2.6Å)
1.0 0.8 0.6 0.4 0.2 0.0
DC 13Å 6.4Å 4.3Å 3.2Å 2.6Å 2.1Å 1.8Å 1.6Å

**Figure S4. Cryo-EM image processing and refinement of the RNA polymerase initiation complex. Related to Figure 2.**

**(A)** Cryo-EM image-processing workflow used to resolve the RNA polymerase initiation complex. Two independent datasets comprising 48,605 movies were processed using SIMPLE for motion correction, CTF estimation, particle picking, and extraction. Following cryoSPARC 2D classification, particles were combined and subjected to *ab initio* reconstruction and heterogeneous refinement. The major RNA polymerase population was refined by cryoSPARC non-uniform refinement and RELION Bayesian polishing to generate a 2.3 Å consensus reconstruction. Focused three-dimensional classification using a mask encompassing promoter DNA- and σ-factor-associated density separated six structural states. Class 0 contained the RNA polymerase initiation complex and was refined to 2.6 Å resolution. Bottom panels show the final cryo-EM reconstruction of the initiation complex with σ factor (red) and promoter DNA (blue) highlighted.

**(B)** Local resolution estimation of the consensus RNA polymerase reconstruction (top) and the initiation complex reconstruction (bottom). Reconstructions are colored according to local resolution as indicated.

**(C)** Gold-standard Fourier shell correlation (FSC) curves for the consensus RNA polymerase reconstruction (top) and initiation complex reconstruction (bottom). Reported resolutions were determined using the FSC = 0.143 criterion.

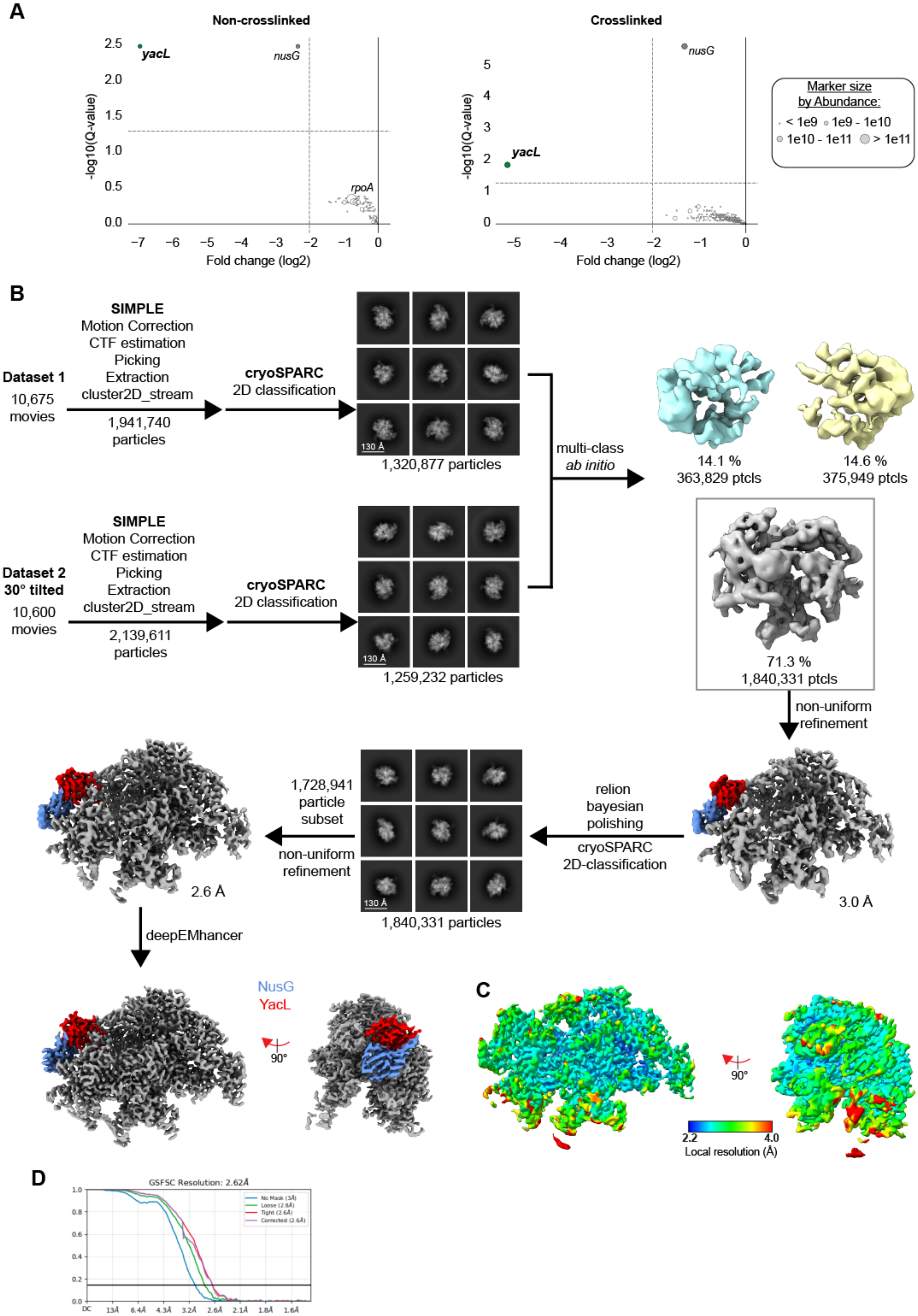


A
Non-crosslinked
-log10(Q-value)
2.5
2.0
1.5
1.0
0.5
0.0
yacL
nusG
rpoA
−7 −6 −5 −4 −3 −2 −1 0
Fold change (log2)
Crosslinked
-log10(Q-value)
5
4
3
2
1
0
nusG
yacL
−5 −4 −3 −2 −1 0
Fold change (log2)
Marker size by Abundance:
< 1e9
1e9 - 1e10
1e10 - 1e11
> 1e11
B
Dataset 1
10,675 movies
SIMPLE
Motion Correction
CTF estimation
Picking
Extraction
cluster2D_stream
1,941,740 particles
cryoSPARC
2D classification
130 Å
1,320,877 particles
Dataset 2
30° tilted
10,600 movies
SIMPLE
Motion Correction
CTF estimation
Picking
Extraction
cluster2D_stream
2,139,611 particles
cryoSPARC
2D classification
130 Å
1,259,232 particles
multi-class ab initio
14.1 %
363,829 ptcls
14.6 %
375,949 ptcls
71.3 %
1,840,331 ptcls
non-uniform refinement
3.0 Å
relion bayesian polishing
cryoSPARC 2D-classification
130 Å
1,840,331 particles
1,728,941 particle subset
non-uniform refinement
2.6 Å
deepEMhancer
NusG
YacL
90°
C
90°
2.2
4.0
Local resolution (Å)
D
GSFSC Resolution: 2.62Å
1.0
0.8
0.6
0.4
0.2
0.0
No Mask (3Å)
Loose (2.8Å)
Tight (2.6Å)
Corrected (2.6Å)
DC 13Å 6.4Å 4.3Å 3.2Å 2.6Å 2.1Å 1.8Å 1.6Å

**Figure S5. Cryo-EM image processing and refinement of the NusG-YacL RNA polymerase complex. Related to Figure 2.**

**(A)** Proteins that differ between RpoC-ALFA pulldowns from Δ*yacL* and wild-type *S. enterica*, without (left) and with (right) in-cell SDA crosslinking. Negative values: lower in Δ*yacL*. Apart from YacL itself, only NusG is significantly lower. The plots are one-sided.

**(B)** Image-processing workflow used to determine the structure of the NusG-YacL RNA polymerase complex. Untilted and 30°-tilted datasets comprising 21,275 movies were processed independently using SIMPLE for motion correction, CTF estimation, particle picking, and extraction. Following cryoSPARC 2D classification, particles were combined and subjected to *ab initio* reconstruction and heterogeneous refinement. The major RNA polymerase population was refined by cryoSPARC non-uniform refinement and RELION Bayesian polishing, yielding a 3.0 Å reconstruction. Subsequent particle selection and refinement produced a 2.6 Å map of the NusG-YacL complex. Bottom panels show the final reconstruction following DeepEMhancer sharpening, with NusG colored blue and YacL colored red.

**(C)** Local-resolution map of the final NusG-YacL reconstruction viewed from two orientations. Reconstructions are colored according to local resolution as indicated.

**(D)** Gold-standard Fourier shell correlation (FSC) curves for the final NusG-YacL reconstruction. The reported resolution was determined using the FSC = 0.143 criterion.

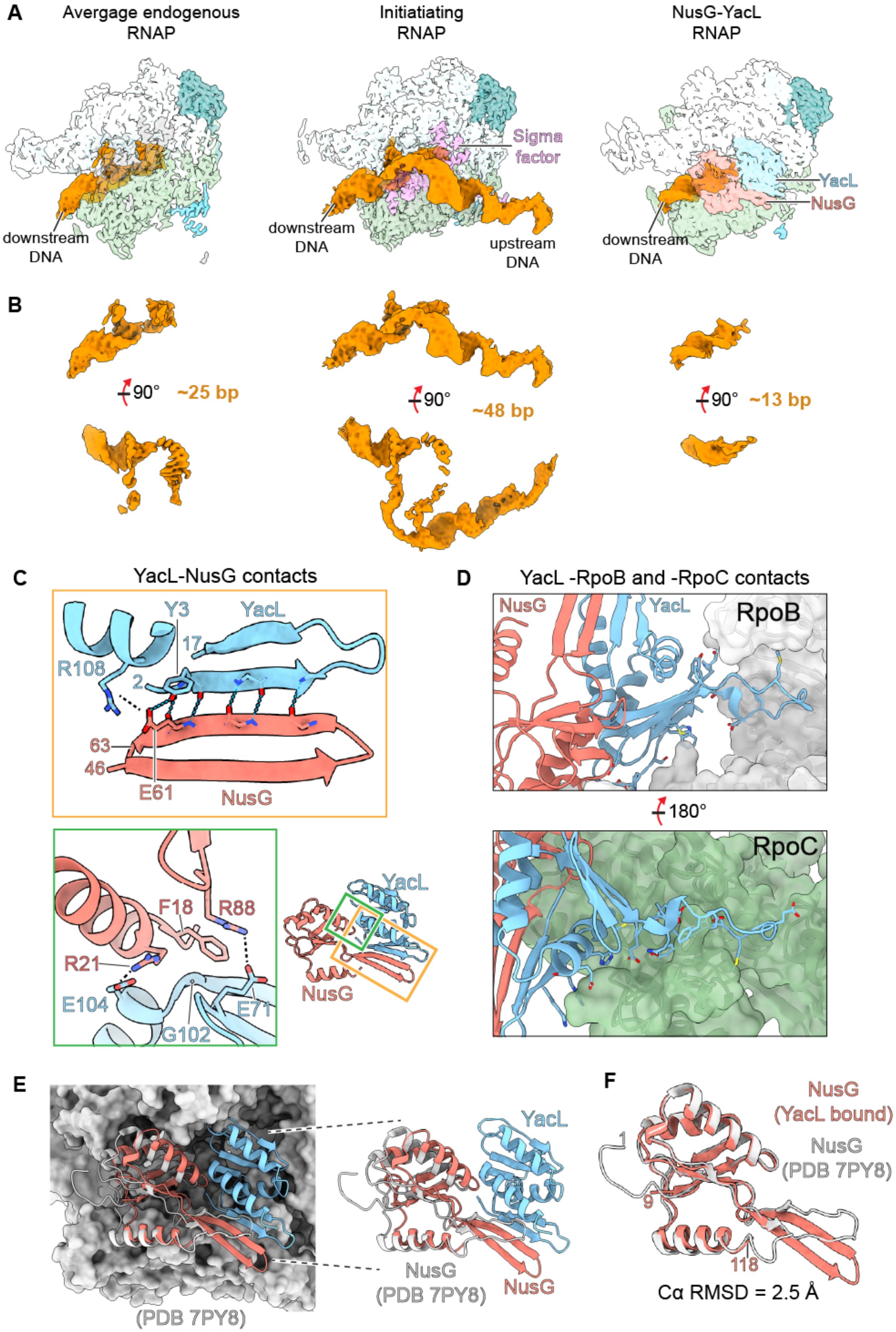

A
Avergage endogenous RNAP
downstream DNA
Initiatiating RNAP
Sigma factor
downstream DNA
upstream DNA
NusG-YacL RNAP
YacL
NusG
downstream DNA
B
90°
~25 bp
90°
~48 bp
90°
~13 bp
C
YacL-NusG contacts
Y3
YacL
17
R108
2
63
46
E61
NusG
F18
R88
R21
E104
E71
G102
YacL
NusG
D
YacL -RpoB and -RpoC contacts
NusG
YacL
RpoB
180°
RpoC
E
(PDB 7PY8)
YacL
NusG (PDB 7PY8)
NusG
F
NusG (YacL bound)
NusG (PDB 7PY8)
1
9
118
Cα RMSD = 2.5 Å

**Figure S6. Structural comparison of endogenous RNA polymerase states and the NusG-YacL interface. Related to Figure 2.**

**(A)** Comparison of cryo-EM reconstructions of the average endogenous RNA polymerase population, the initiation complex, and the NusG-YacL complex. RNA polymerase is shown as a transparent surface, endogenous or promoter DNA is colored orange, $\sigma^{70}$ is shown in purple, NusG in salmon, and YacL in blue. The NusG-YacL complex contains substantially less nucleic-acid density than either the average endogenous polymerase or the initiation complex.

**(B)** Segmented nucleic-acid density from the average endogenous RNA polymerase reconstruction, initiation complex, and NusG-YacL complex. Approximate lengths of modeled DNA density are indicated.

**(C)** Detailed views of the YacL-NusG interface. Top, β-strand complementation between YacL and the NusG N-terminal domain, highlighting residues involved in backbone-mediated interactions and the YacL Arg108-NusG Glu61 salt bridge. Bottom, auxiliary interface formed between YacL and NusG residues including Phe18 and Arg21.

**(D)** Contacts between YacL and RNA polymerase. Top, interaction surface formed between YacL, NusG, and RpoB. Bottom, extended surface contacts between YacL and RpoC. Contacting residues are shown as sticks.

**(E)** Structural comparison of the NusG-YacL complex with the previously determined *E. coli* NusG-containing elongation complex (PDB: 7PY8). Structures were aligned using the RNA polymerase core subunits (RpoA, RpoB, RpoC, and RpoZ). YacL is shown in blue and NusG in salmon. The comparison reveals a distinct orientation of NusG in the presence of YacL.

**(F)** Alignment of NusG from the NusG-YacL complex and the elongation complex (PDB: 7PY8) following alignment of the NusG N-terminal domains. YacL binding is associated with a swing of the NusG β-sheet that forms the YacL-interaction surface, producing a distinct NusG conformation relative to that observed in the elongation complex (Cα RMSD = 2.5 Å).

# RNET-seq coverage at the called sites - log2(1+rpm)   page 1/22

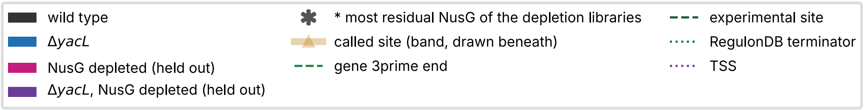


Color is GENOTYPE only. ONE SCALE PER PANEL, shared by every row. The libraries below the rule took no part in calling and are drawn in gray type, for correspondence.
PLUS strand above the axis, MINUS strand below; genomic coordinates. Annotation is drawn only in its own strand half.

**arcZ 3prime** 3,350,697 + strand fold 1520
RegulonDB rho-independent
+ arcZ 3prime +0, RDB term +0, THIS PEAK +0 | - arcB 3prime -8

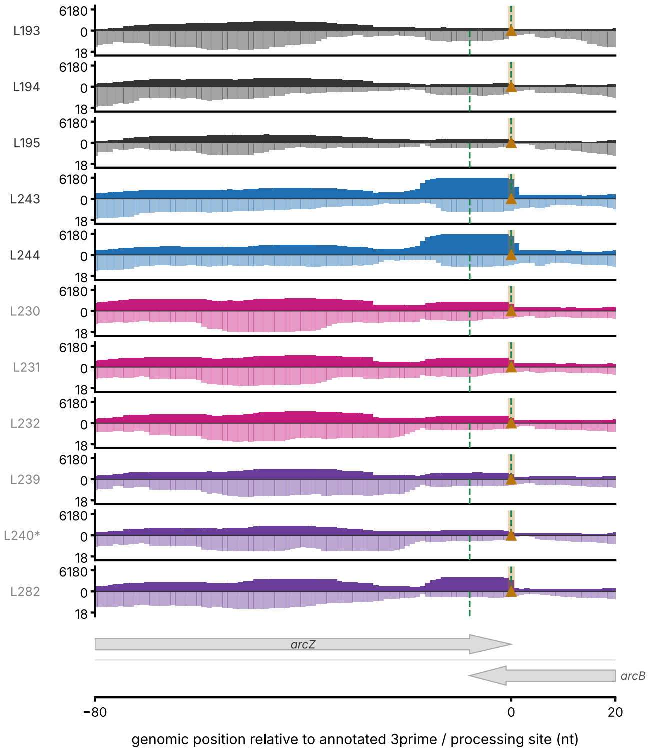


**mcaS 3prime** 1,405,658 - strand fold 962
annotated transcript 3prime end
+ abgR 3prime -9, RDB term +35 | - mcaS 3prime +0, S3 +0, THIS PEAK +0

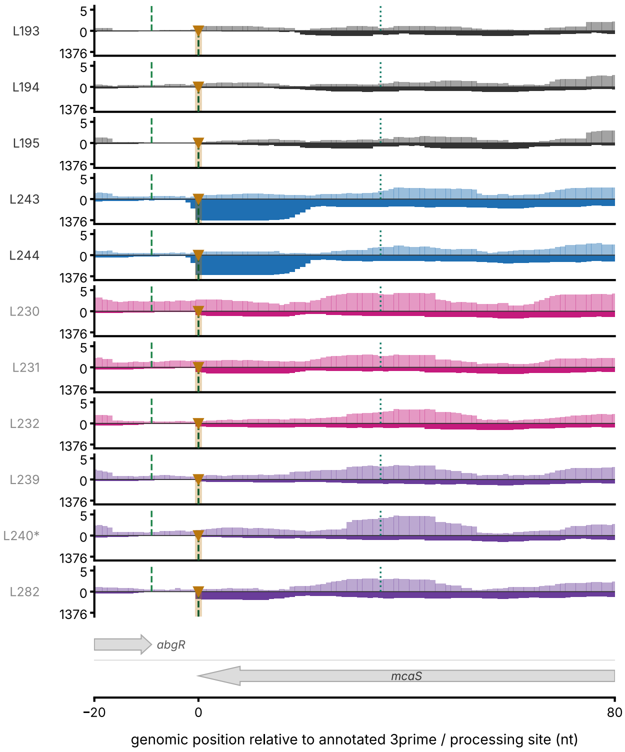


**yejK 3prime +125** 2,282,815 - strand fold 868
experimental S2 intrinsic terminator
+ rplY 3prime -15, RDB term +20, S2 +31 | - THIS PEAK -1, S2 +0

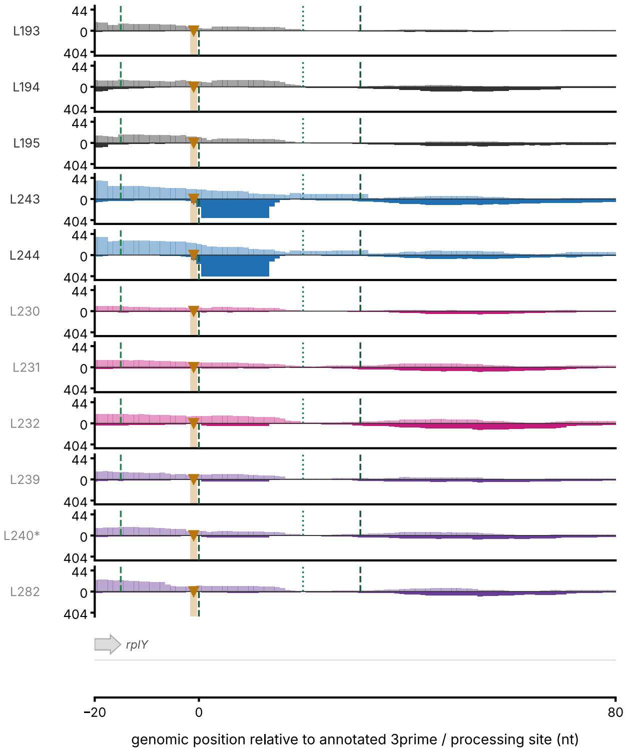


**ybaZ 3prime −473** 476,455 - strand fold 485
unannotated
+ TSS nan -56, TSS nan -33 | - THIS PEAK +0

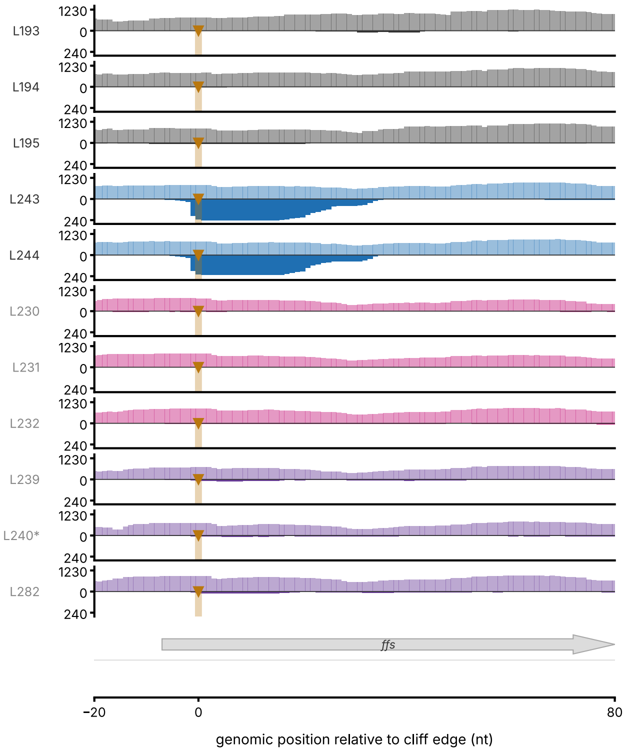

### RNET-seq coverage at the called sites - log2(1+rpm) page 2/22

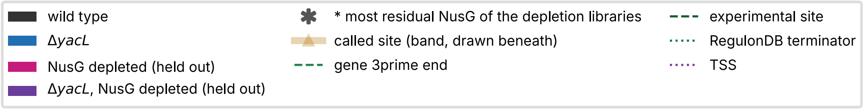


Color is GENOTYPE only. ONE SCALE PER PANEL, shared by every row. The libraries below the rule took no part in calling and are drawn in gray type, for correspondence.

PLUS strand above the axis, MINUS strand below; genomic coordinates. Annotation is drawn only in its own strand half.

**coaA 3prime −1874** 4,175,950 - strand fold 442
unannotated
- THIS PEAK +0

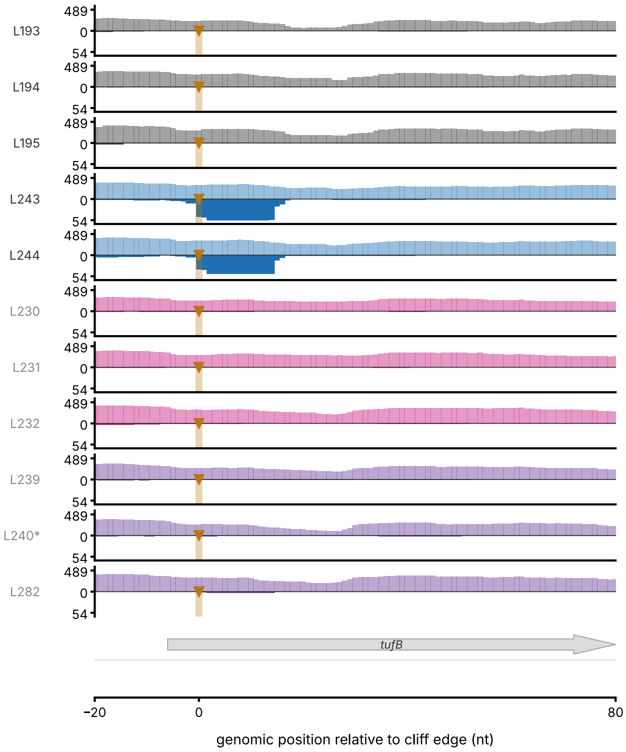


**rydC 3prime −1** 1,491,443 - strand fold 397
annotated transcript 3prime end
+ cybB 3prime -10 | - rydC 3prime +0, THIS PEAK +1, TSS rydC +64

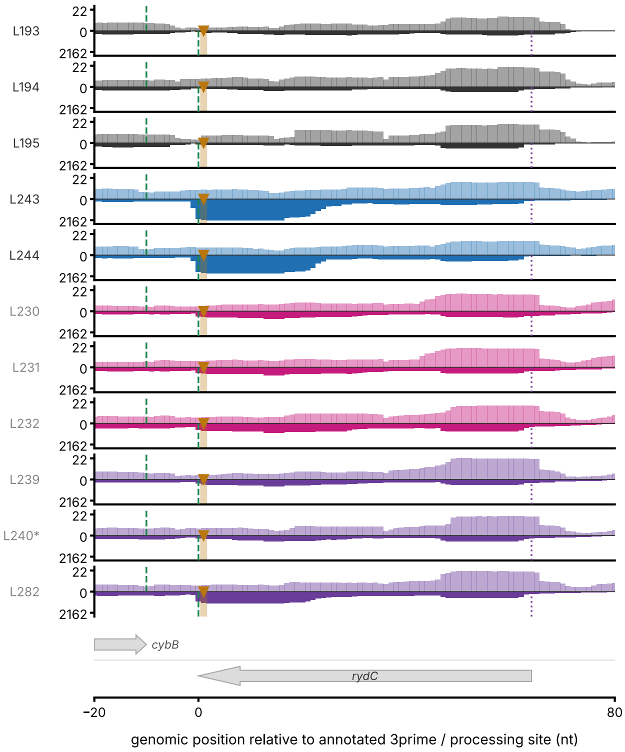


**oxyS 3prime** 4,158,278 - strand fold 321
experimental S2 intrinsic terminator
+ argH 3prime -56, S3 -7 | - oxyS 3prime -1, THIS PEAK -1, S2 +0

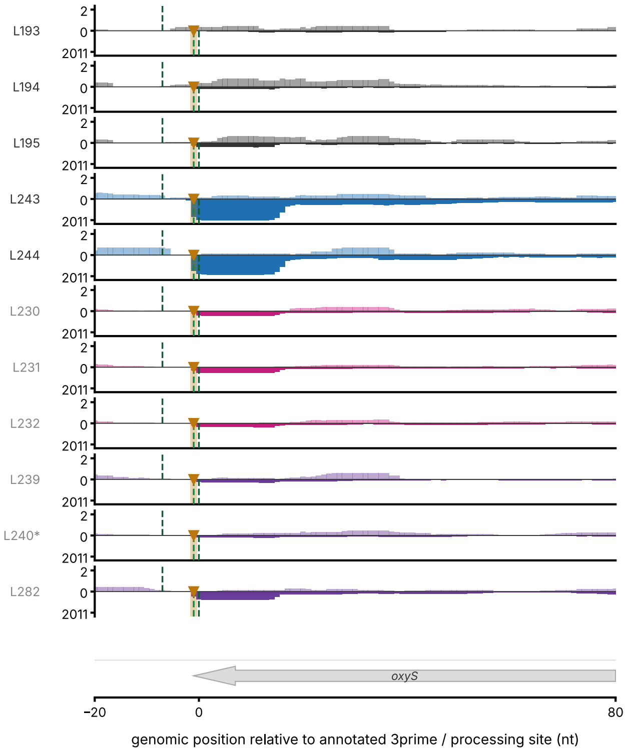


**sroC 3prime −1** 686,682 - strand fold 272
experimental S2 intrinsic terminator
- sroC 3prime -1, S2 +0, THIS PEAK +0

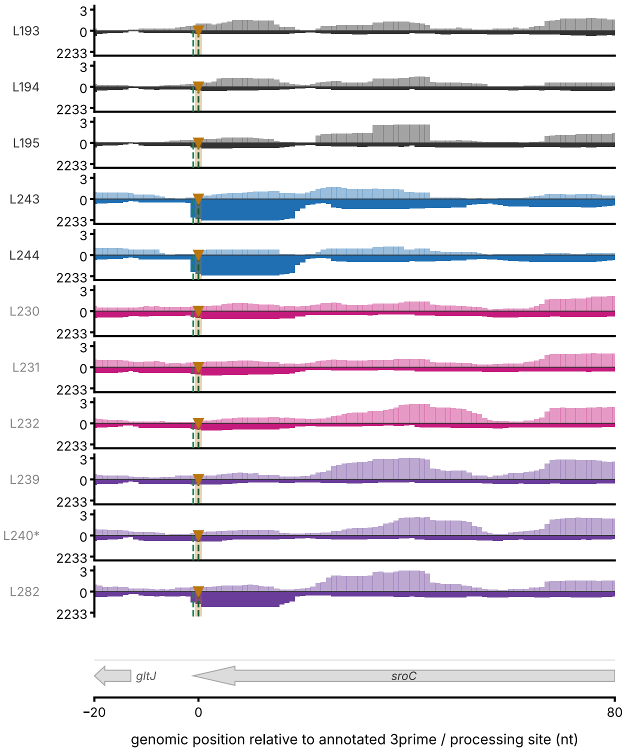

# RNET-seq coverage at the called sites - log2(1+rpm)   page 3/22

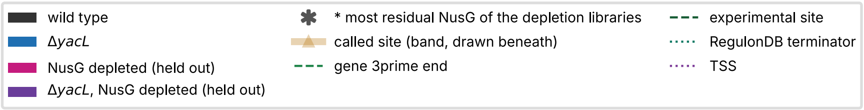


Color is GENOTYPE only. ONE SCALE PER PANEL, shared by every row. The libraries below the rule took no part in calling and are drawn in gray type, for correspondence.
PLUS strand above the axis, MINUS strand below; genomic coordinates. Annotation is drawn only in its own strand half.

**yodB 3prime +283** 2,043,181 + strand fold 269
predicted (U-tract + hairpin)
+ THIS PEAK +0

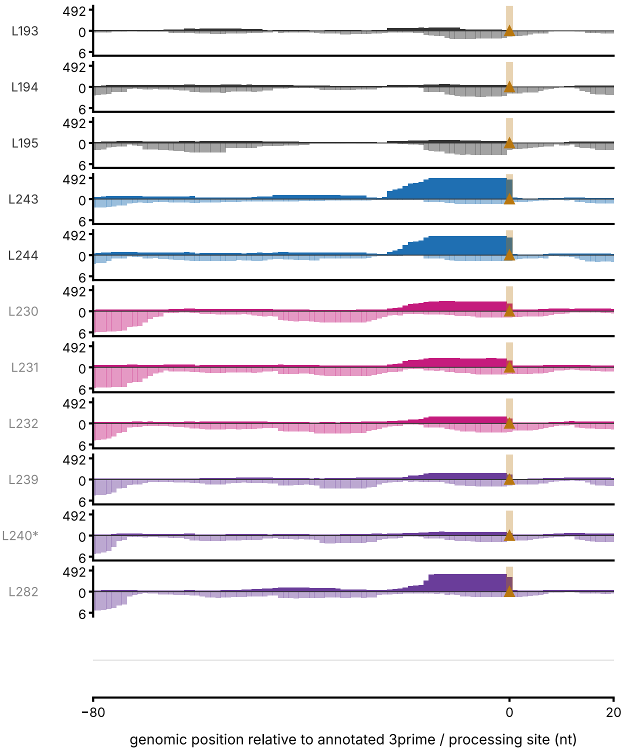


**zbiJ 3prime** 837,435 - strand fold 230
annotated transcript 3prime end
+ hcxB 3prime +1 | - zbiJ 3prime +0, THIS PEAK +0, S3 +1

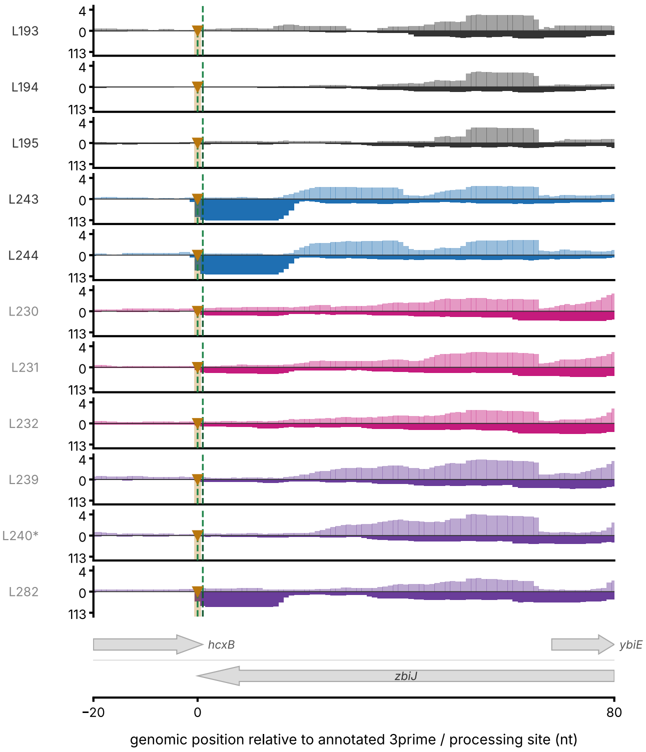


**narI 3prime +45** 1,286,571 + strand fold 229
predicted (U-tract + hairpin)
+ narI 3prime -45, THIS PEAK +0, RDB term +8

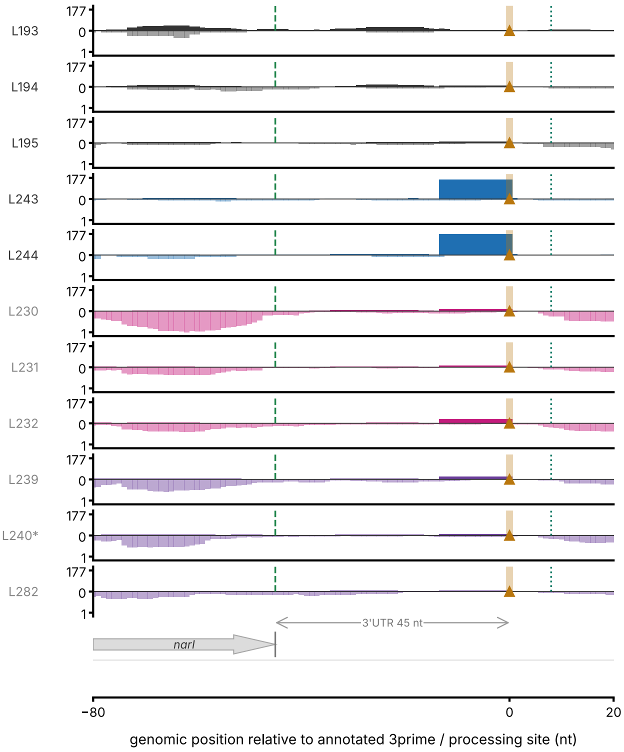


**mglB 3prime +36** 2,239,314 - strand fold 228
experimental S2 intrinsic terminator
- S2 +0, THIS PEAK +0, mglB 3prime +36, TSS mglA +77

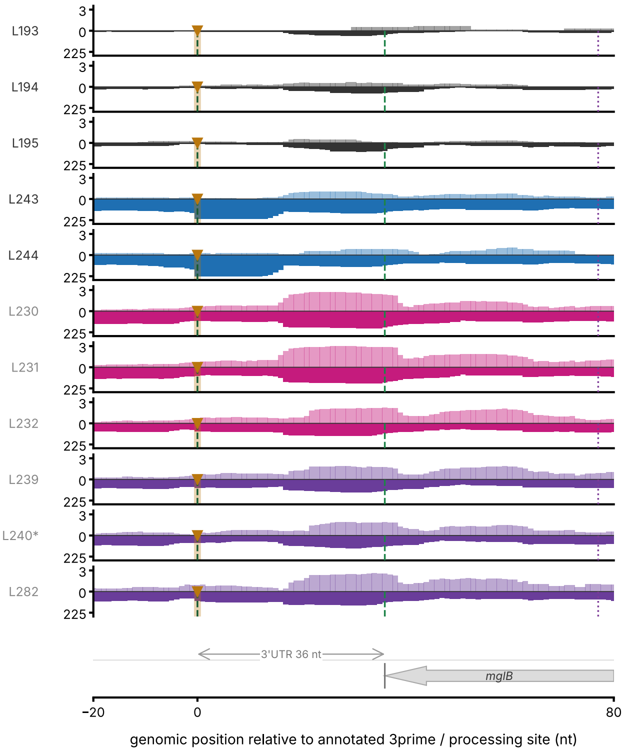

# RNET-seq coverage at the called sites - log2(1+rpm)   page 4/22

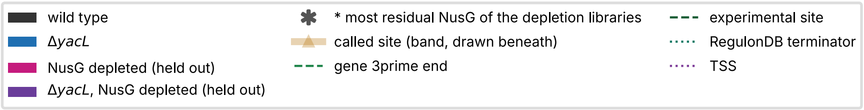


Color is GENOTYPE only. ONE SCALE PER PANEL, shared by every row. The libraries below the rule took no part in calling and are drawn in gray type, for correspondence.
PLUS strand above the axis, MINUS strand below; genomic coordinates. Annotation is drawn only in its own strand half.

**cof 3prime +40** 468,270 + strand fold 223
experimental S2 intrinsic terminator
+ cof 3prime -39, S2 +0, THIS PEAK +1

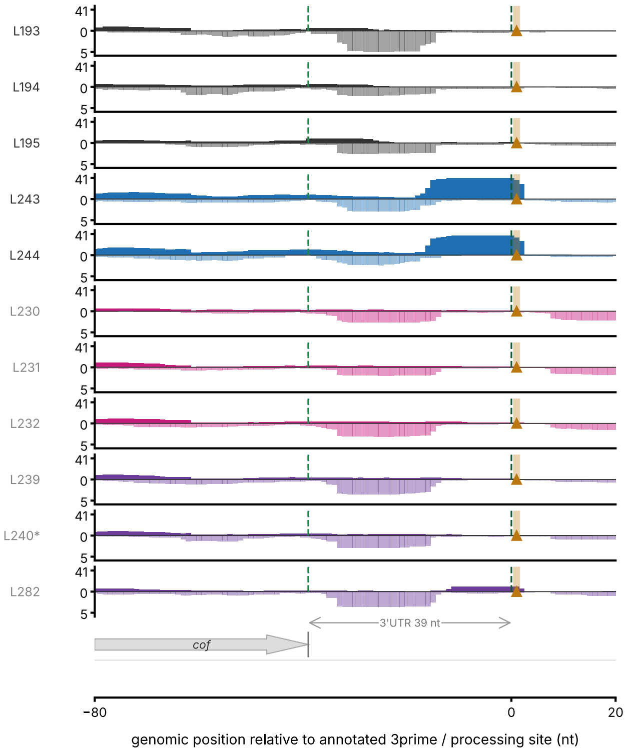


**tdcG 3prime +50** 3,258,235 - strand fold 203
experimental S2 intrinsic terminator
- S2 +0, THIS PEAK +0, tdcG 3prime +50

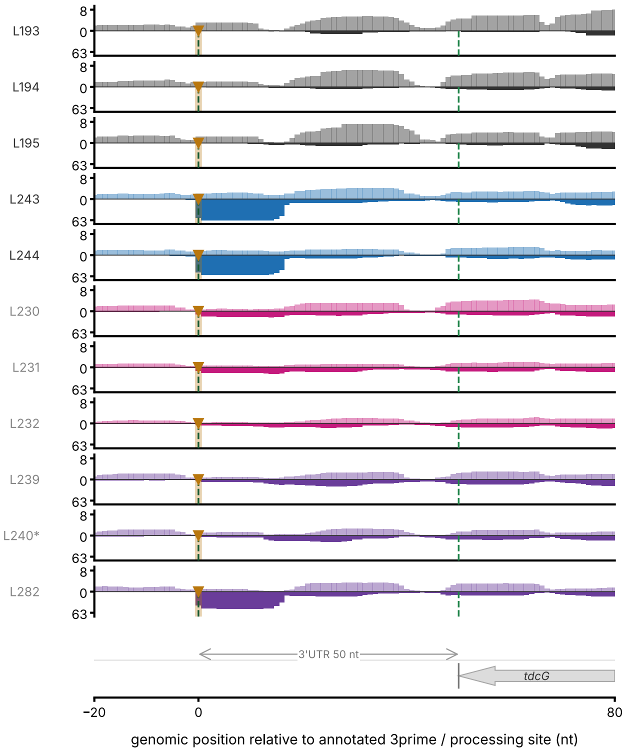


**rprA 3prime** 1,770,477 + strand fold 198
annotated transcript 3prime end
+ rprA 3prime +0, S3 +0, THIS PEAK +0

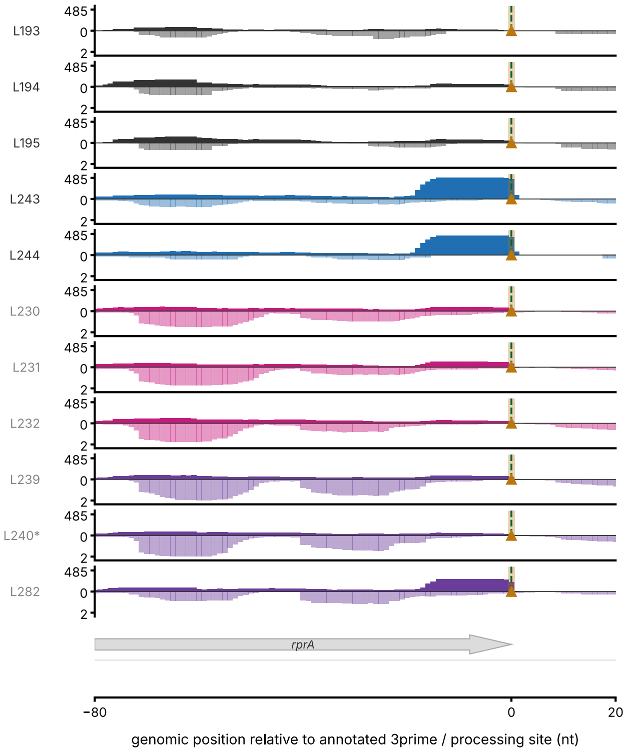


**ompA 3prime +44** 1,018,969 - strand fold 196
experimental S2 intrinsic terminator
+ matP 3prime -33 | - THIS PEAK -1, S2 +0, ompA 3prime +43

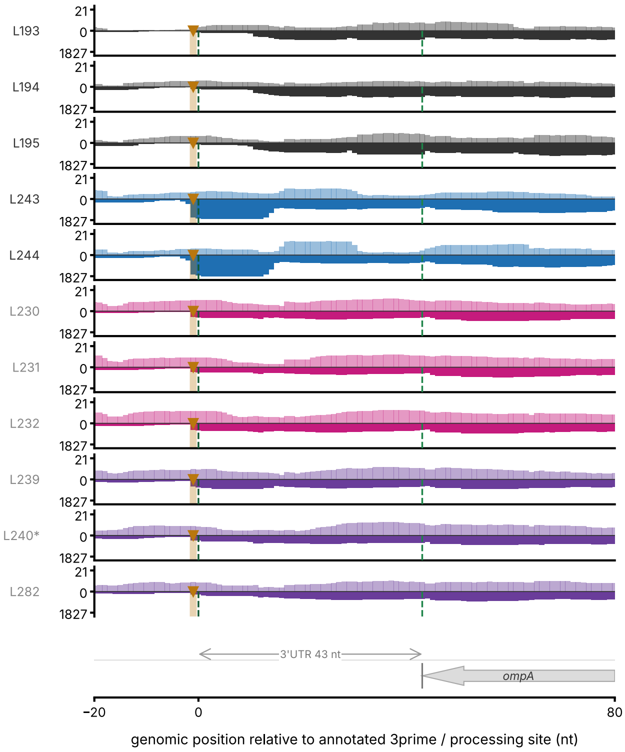

# RNET-seq coverage at the called sites - log2(1+rpm)   page 5/22

Legend:

- wild type
- Δ*yacL*
- NusG depleted (held out)
- Δ*yacL*, NusG depleted (held out)
- ✱ * most residual NusG of the depletion libraries
- called site (band, drawn beneath)
- gene 3prime end
- experimental site
- RegulonDB terminator
- TSS

Color is GENOTYPE only. ONE SCALE PER PANEL, shared by every row. The libraries below the rule took no part in calling and are drawn in gray type, for correspondence.
PLUS strand above the axis, MINUS strand below; genomic coordinates. Annotation is drawn only in its own strand half.

**cyaR 3prime −2** 2,167,198 + strand fold 177
RegulonDB rho-independent
+ THIS PEAK -2, S3 -1, cyaR 3prime +0, RDB term +0

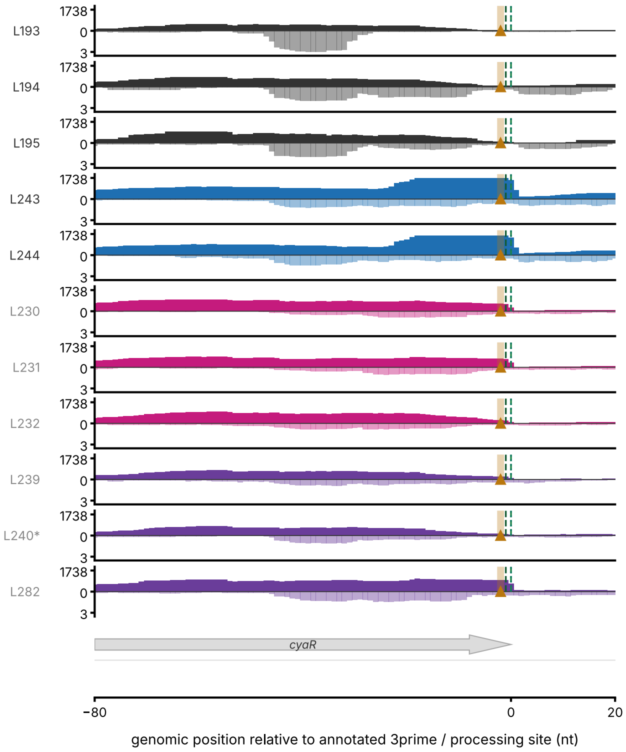



**aceK−int 3prime** 4,218,963 + strand fold 146
annotated transcript 3prime end
+ aceK-int 3prime +0, THIS PEAK +0

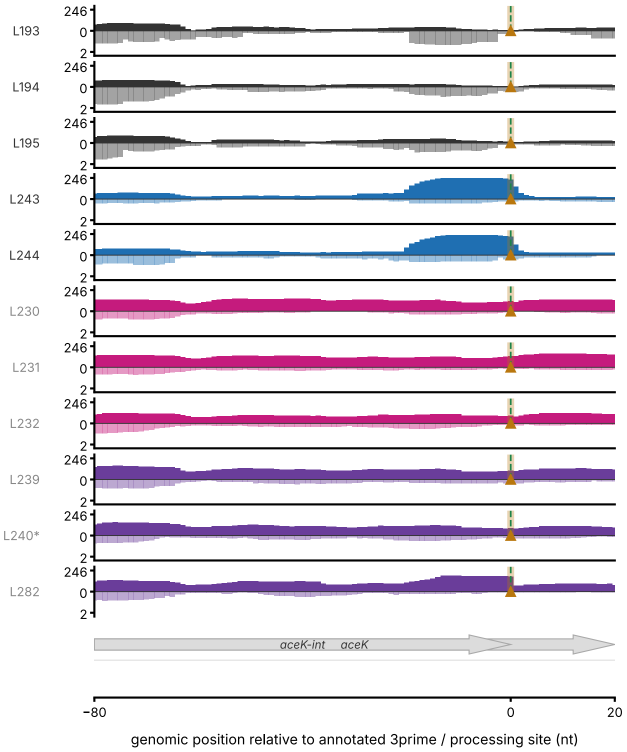



**ibpB 3prime +43** 3,866,426 - strand fold 135
predicted (U-tract + hairpin)
- TSS nan -36, THIS PEAK +0, S3 +1, ibpB 3prime +43

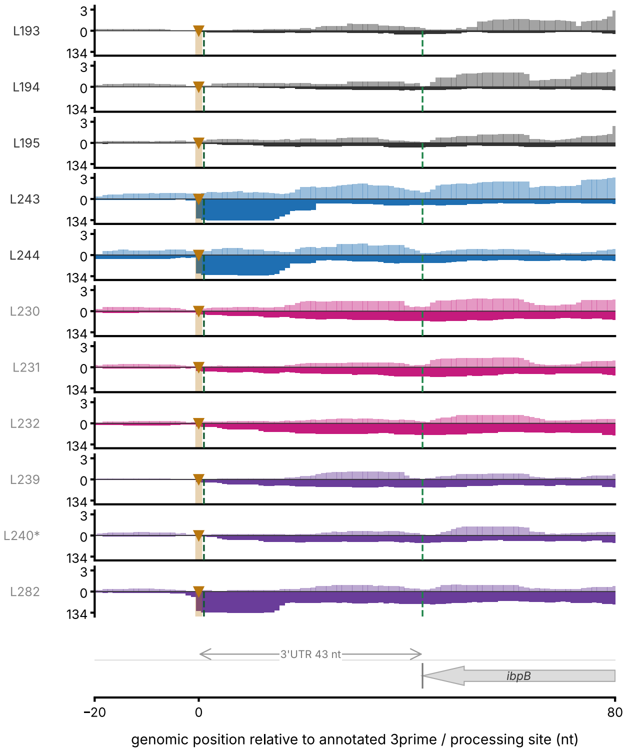



**gcvB 3prime** 2,942,901 + strand fold 132
annotated transcript 3prime end
+ gcvB 3prime +0, S3 +0, THIS PEAK +0 | - ygdI 3prime +17

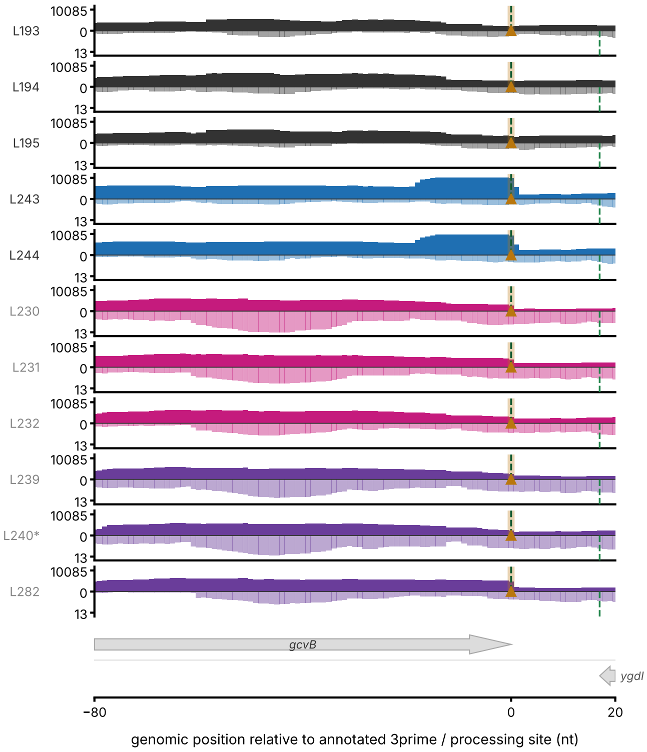

# RNET-seq coverage at the called sites - log2(1+rpm)   page 6/22

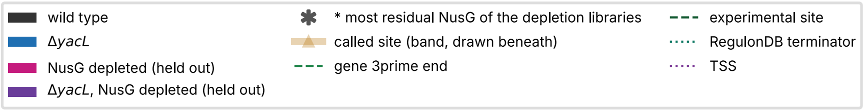


Color is GENOTYPE only. ONE SCALE PER PANEL, shared by every row. The libraries below the rule took no part in calling and are drawn in gray type, for correspondence.
PLUS strand above the axis, MINUS strand below; genomic coordinates. Annotation is drawn only in its own strand half.

**lpp 3prime +47** 1,757,704 + strand fold 108
experimental S2 intrinsic terminator
+ lpp 3prime -47, S2 +0, THIS PEAK +0 | - ldtE 3prime +17

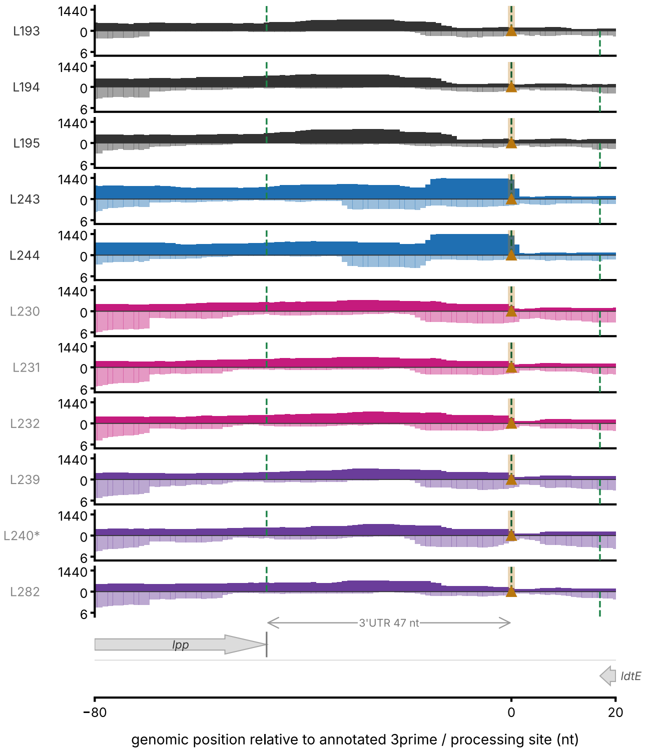


**mgrR 3prime** 1,622,817 - strand fold 105
experimental S2 intrinsic terminator
+ mgtS 3prime -77, RDB term -19, mgtT 3prime +27 | - mgrR 3prime -1, RDB term [illegible]

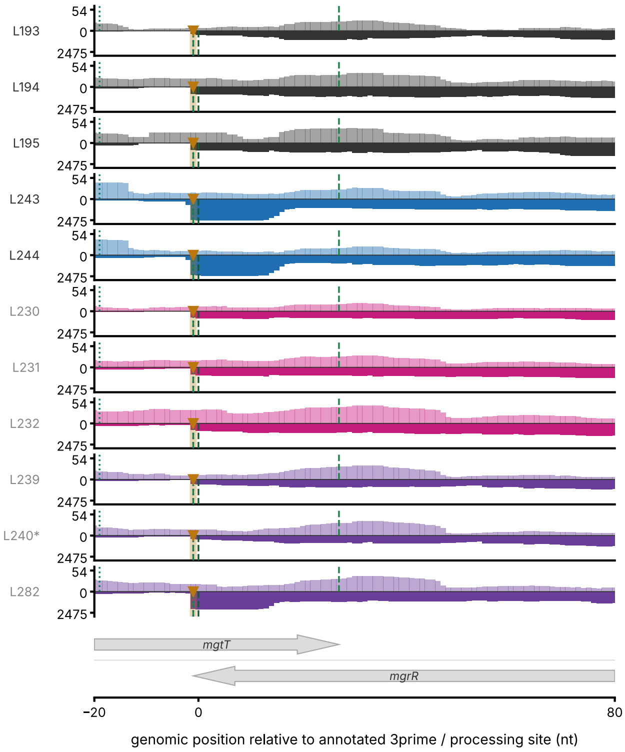


**dicF 3prime +5** 1,649,439 + strand fold 96
annotated transcript 3prime end
+ dicF 3prime +0, THIS PEAK +5

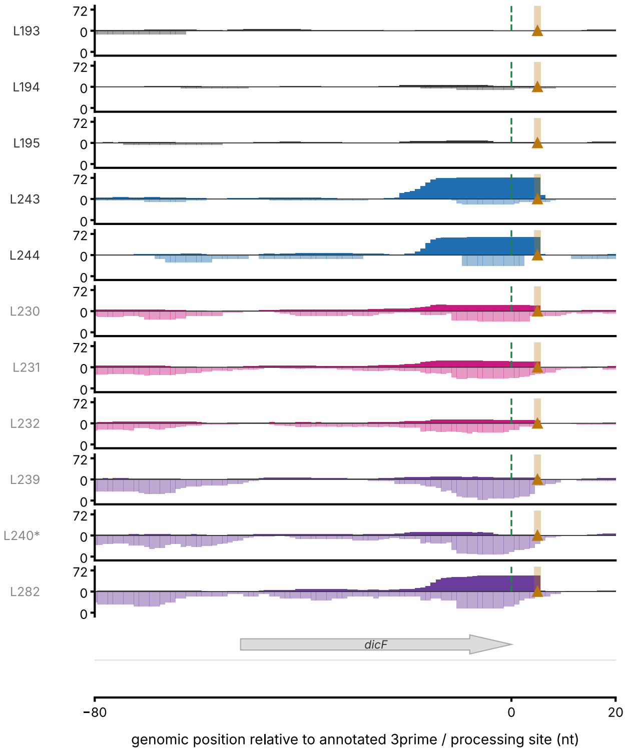


**ynaJ 3prime +663** 1,398,285 + strand fold 96
unannotated
+ THIS PEAK +0

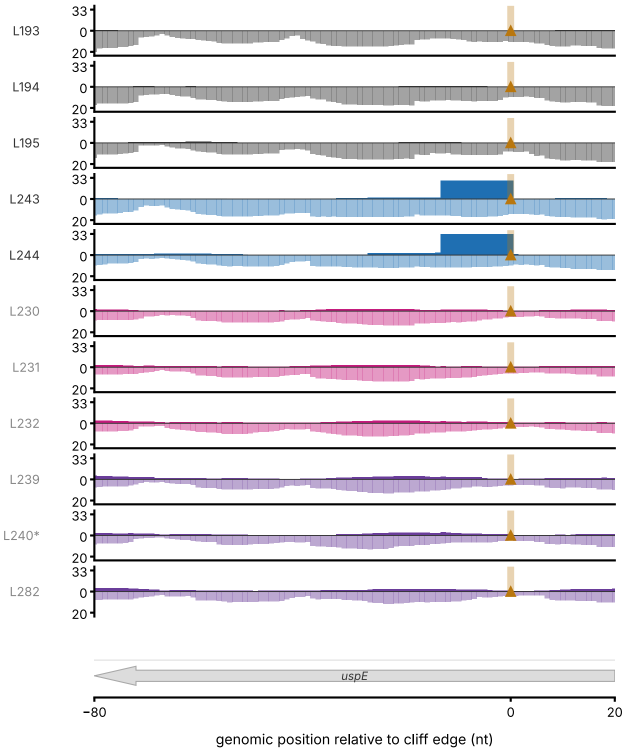

# RNET-seq coverage at the called sites - log2(1+rpm)   page 7/22

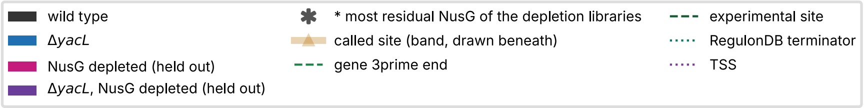


Color is GENOTYPE only. ONE SCALE PER PANEL, shared by every row. The libraries below the rule took no part in calling and are drawn in gray type, for correspondence.

PLUS strand above the axis, MINUS strand below; genomic coordinates. Annotation is drawn only in its own strand half.

**ymfH 3prime −126** 1,201,195 - strand fold 95
predicted (U-tract + hairpin)
- THIS PEAK +0

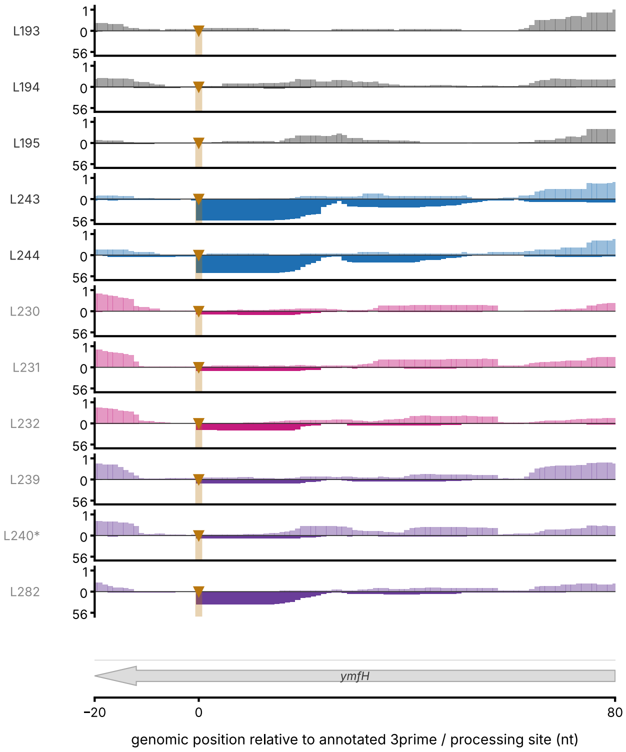


**ahpF 3prime +60** 641,378 + strand fold 92
experimental S2 intrinsic terminator
+ ahpF 3prime -60, S2 +0, THIS PEAK +0 | - S3 +9, uspG 3prime +61

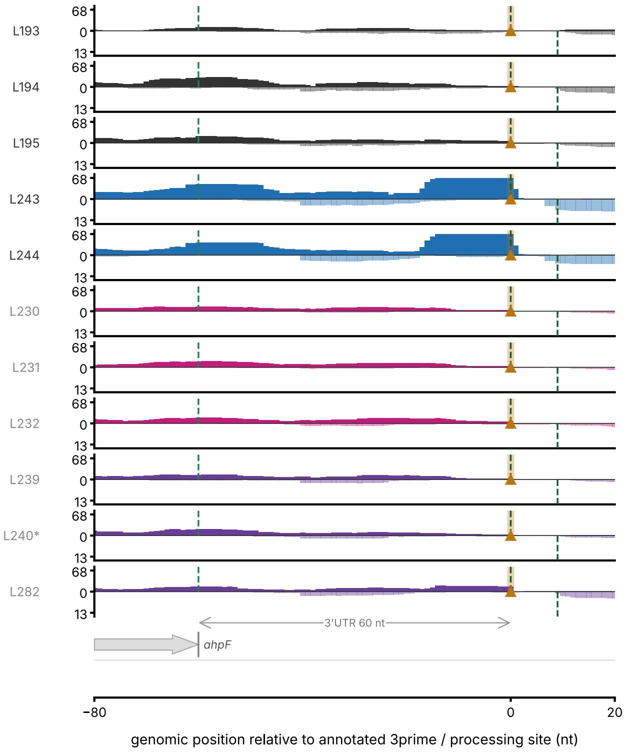


**rybB 3prime +2** 887,977 - strand fold 91
annotated transcript 3prime end
+ rcdA 3prime -20 | - S3 -2, THIS PEAK -2, rybB 3prime +0, TSS rybB +78

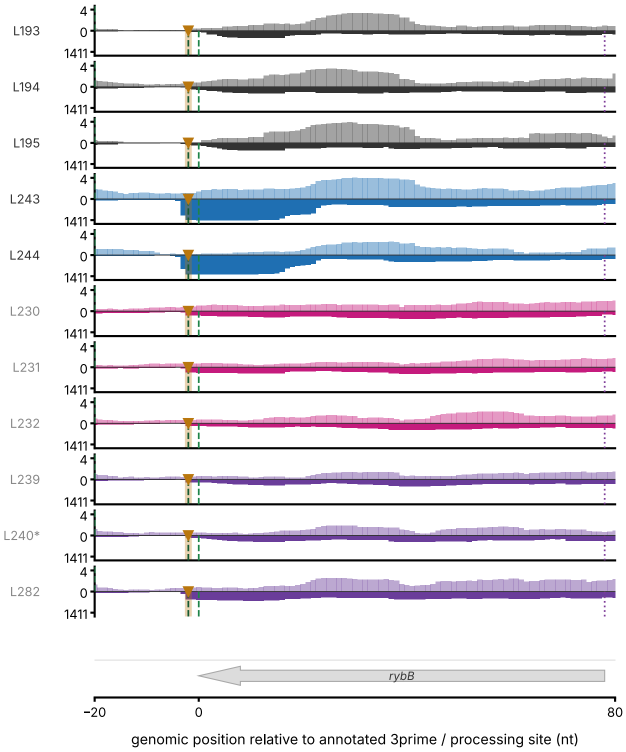


**cpxQ 3prime** 4,106,387 + strand fold 90
annotated transcript 3prime end
+ cpxP 3prime -67, RDB term -8, cpxQ 3prime +0, S3 +0, THIS PEAK +0, TSS nan +[illegible]

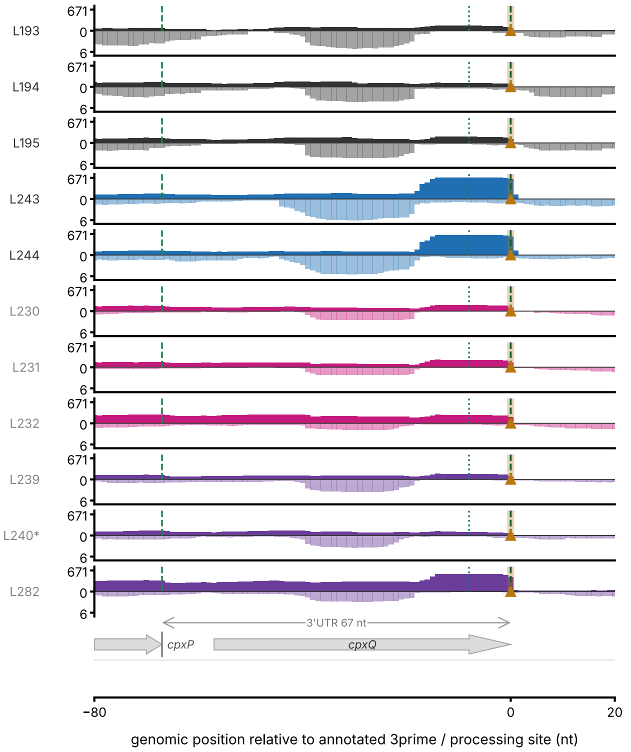

# RNET-seq coverage at the called sites - log2(1+rpm)   page 8/22

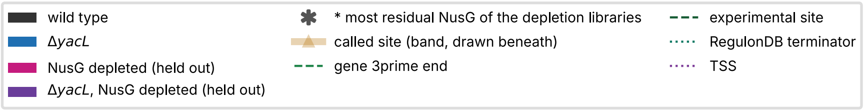



Color is GENOTYPE only. ONE SCALE PER PANEL, shared by every row. The libraries below the rule took no part in calling and are drawn in gray type, for correspondence.

PLUS strand above the axis, MINUS strand below; genomic coordinates. Annotation is drawn only in its own strand half.

**dsbA 3prime +47** 4,044,091 + strand fold 88
experimental S2 intrinsic terminator
+ dsbA 3prime -46, TSS nan -35, S2 +0, THIS PEAK +1, TSS nan +41

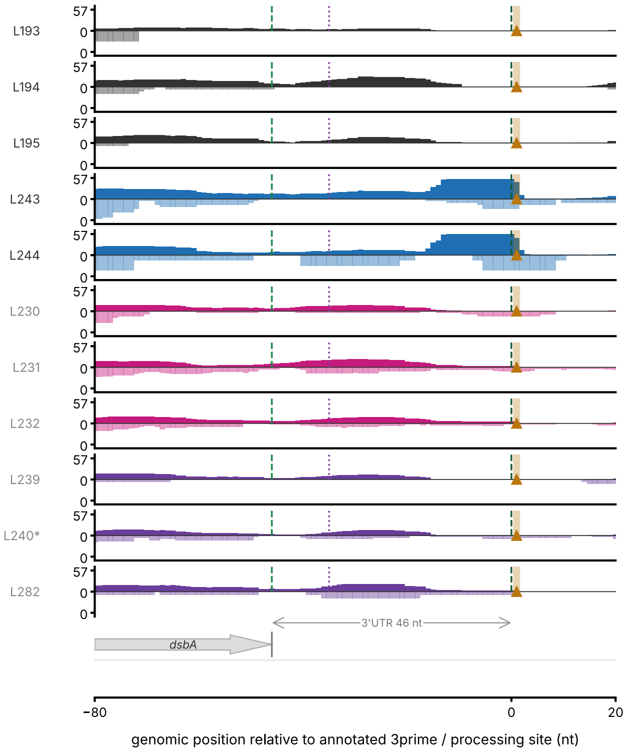



**lgoD 3prime +61** 4,597,073 + strand fold 85
predicted (U-tract + hairpin)
+ lgoD 3prime -61, THIS PEAK +0 | - opgB 3prime +77

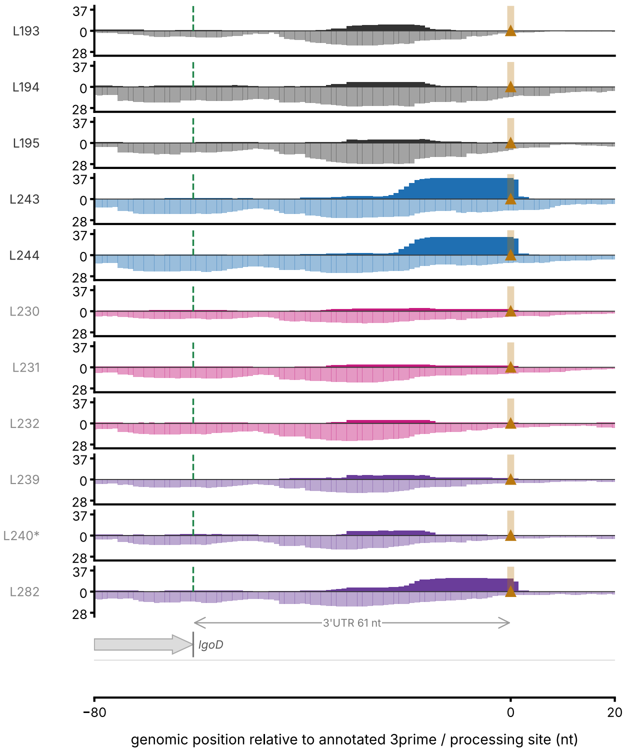



**uhpU 3prime −2** 3,845,732 - strand fold 85
annotated transcript 3prime end
+ adeD 3prime +0 | - uhpU 3prime +0, S3 +2, THIS PEAK +2, uhpT 3prime +46

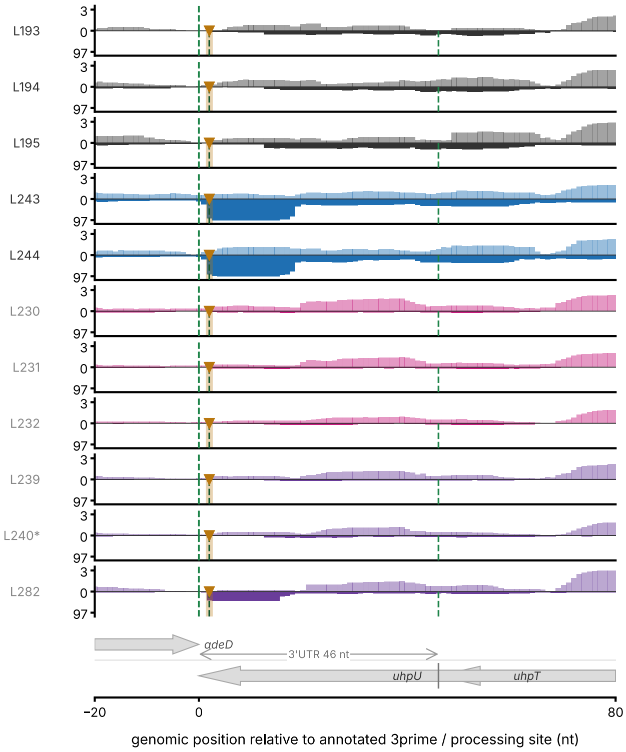



**ycfJ 3prime +56** 1,168,194 + strand fold 81
predicted (U-tract + hairpin)
+ ycfJ 3prime -56, S3 -1, THIS PEAK +0 | - comR 3prime +6

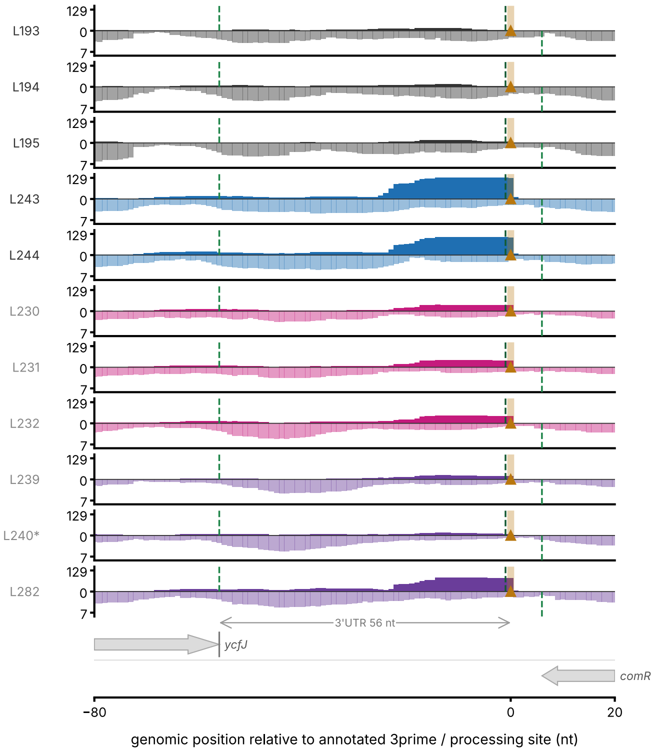

### RNET-seq coverage at the called sites - log2(1+rpm) page 9/22

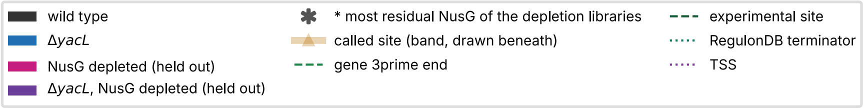



Color is GENOTYPE only. ONE SCALE PER PANEL, shared by every row. The libraries below the rule took no part in calling and are drawn in gray type, for correspondence.
PLUS strand above the axis, MINUS strand below; genomic coordinates. Annotation is drawn only in its own strand half.

**cyaR 3prime +630** 2,167,830 + strand fold 79
unannotated
+ THIS PEAK +0

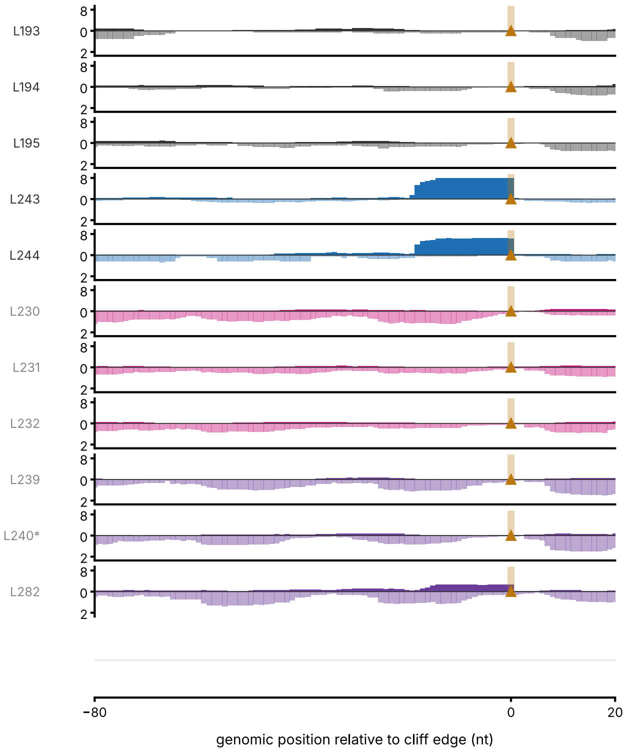



**ydaY 3prime −49** 1,425,931 + strand fold 77
unannotated
+ THIS PEAK +0, ydaY 3prime +49

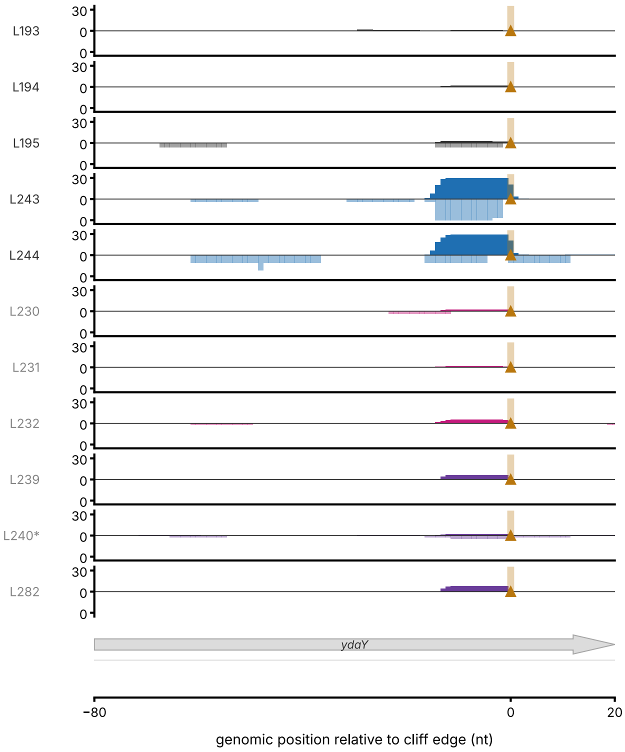



**dsrA 3prime** 2,025,223 - strand fold 74
annotated transcript 3prime end
+ yodD 3prime -10 | - dsrA 3prime +0, THIS PEAK +0

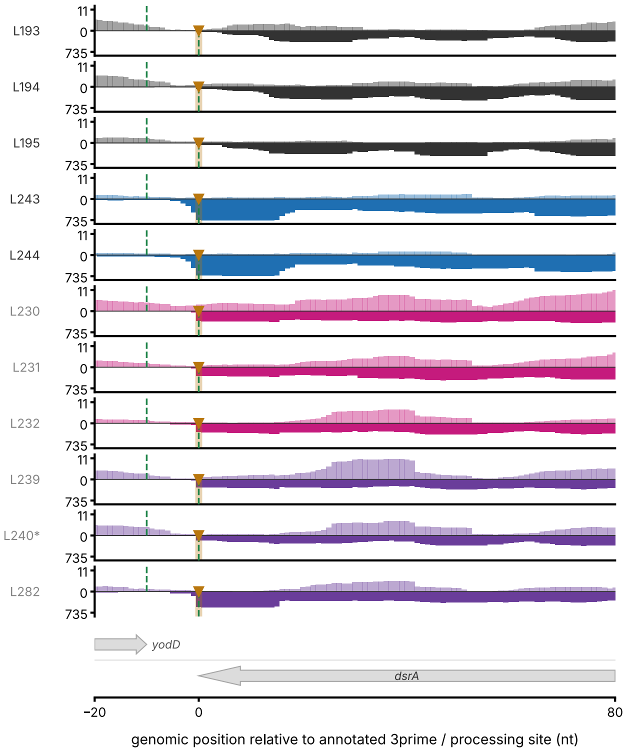



**micL 3prime** 1,958,441 - strand fold 65
experimental S2 intrinsic terminator
- micL 3prime +0, S2 +0, THIS PEAK +0, RDB term +6, cutC 3prime +79

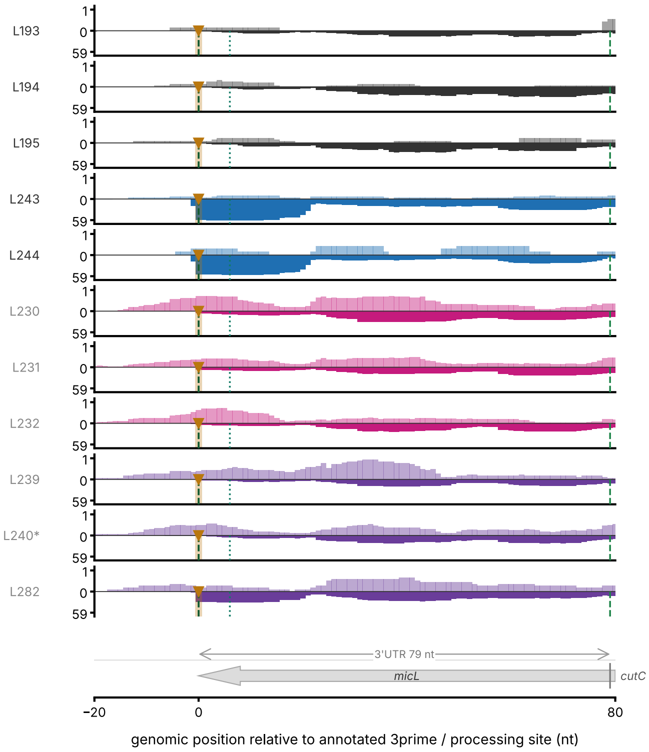

# RNET-seq coverage at the called sites - log2(1+rpm)   page 10/22

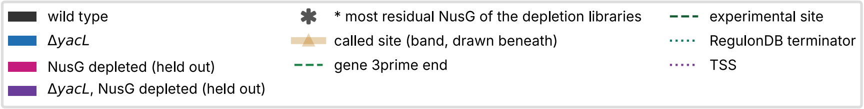



Color is GENOTYPE only. ONE SCALE PER PANEL, shared by every row. The libraries below the rule took no part in calling and are drawn in gray type, for correspondence.
PLUS strand above the axis, MINUS strand below; genomic coordinates. Annotation is drawn only in its own strand half.

**intergenic** 3,448,152 + strand fold 63
unannotated
+ THIS PEAK +0 | - TSS rplN +70

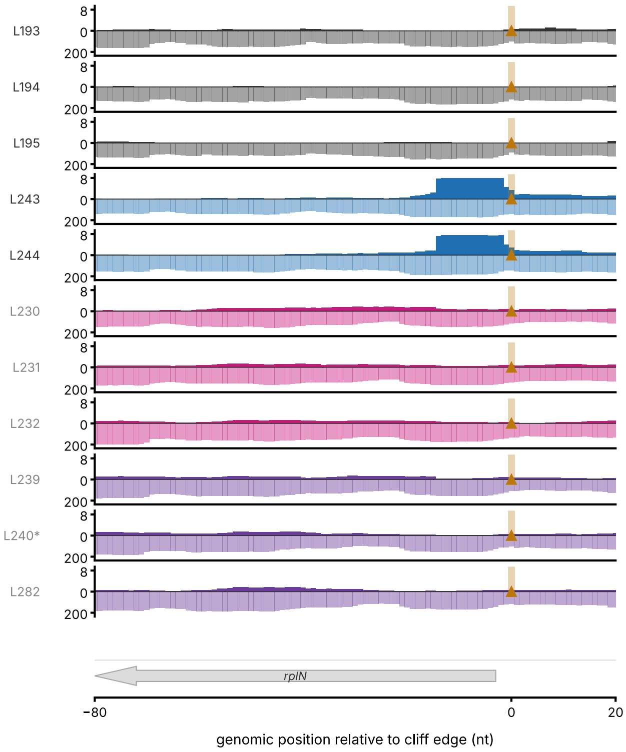



**queE 3prime +374** 2,904,373 - strand fold 60
unannotated
- THIS PEAK +0

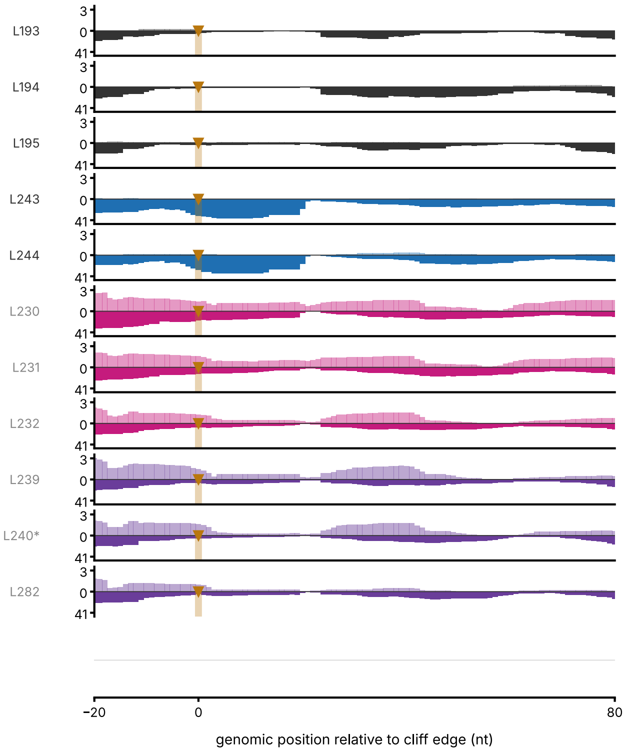



**allE 3prime +69** 543,192 - strand fold 59
experimental S2 intrinsic terminator
- THIS PEAK -1, S2 +0, allE 3prime +68

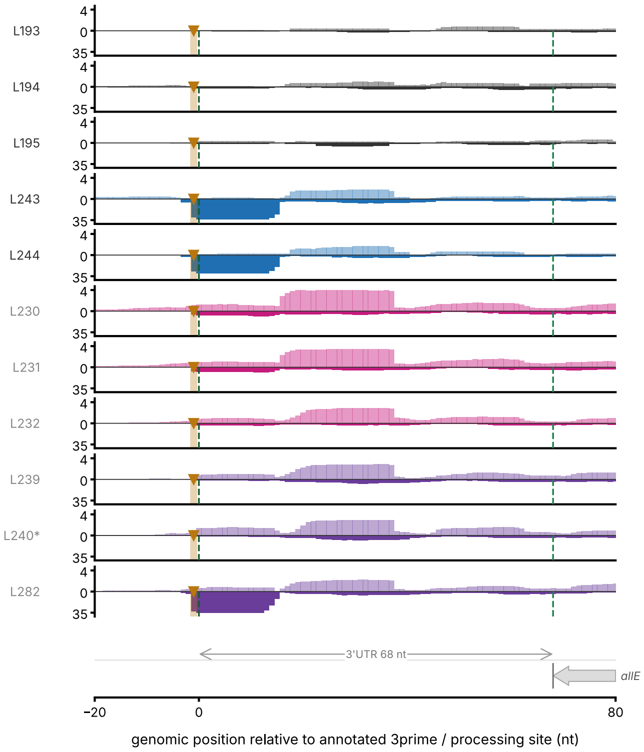



**yjgN 3prime −946** 4,479,980 + strand fold 58
unannotated
+ THIS PEAK +0

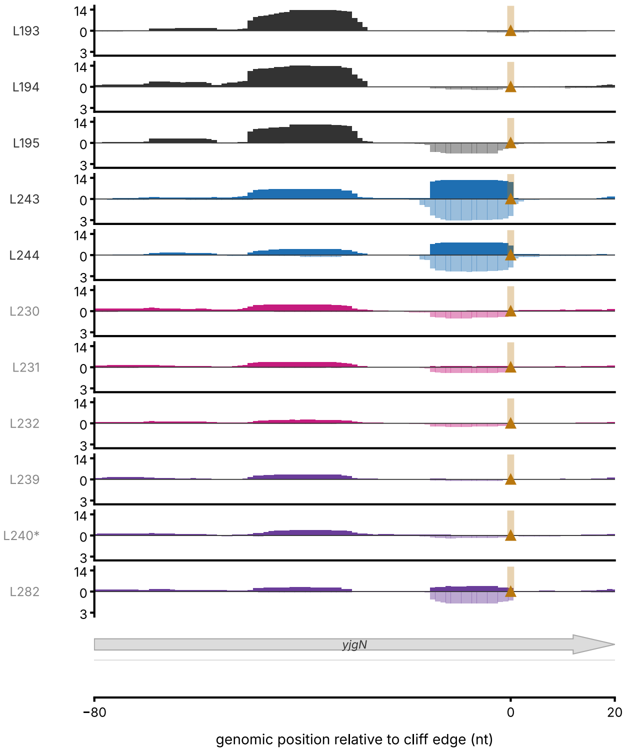

### RNET-seq coverage at the called sites - log2(1+rpm) page 11/22

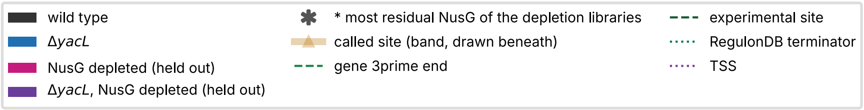


Color is GENOTYPE only. ONE SCALE PER PANEL, shared by every row. The libraries below the rule took no part in calling and are drawn in gray type, for correspondence.
PLUS strand above the axis, MINUS strand below; genomic coordinates. Annotation is drawn only in its own strand half.

**malM 3prime +59** 4,250,533 + strand fold 57
experimental S2 intrinsic terminator
\+ malM 3prime -59, S2 +0, THIS PEAK +0

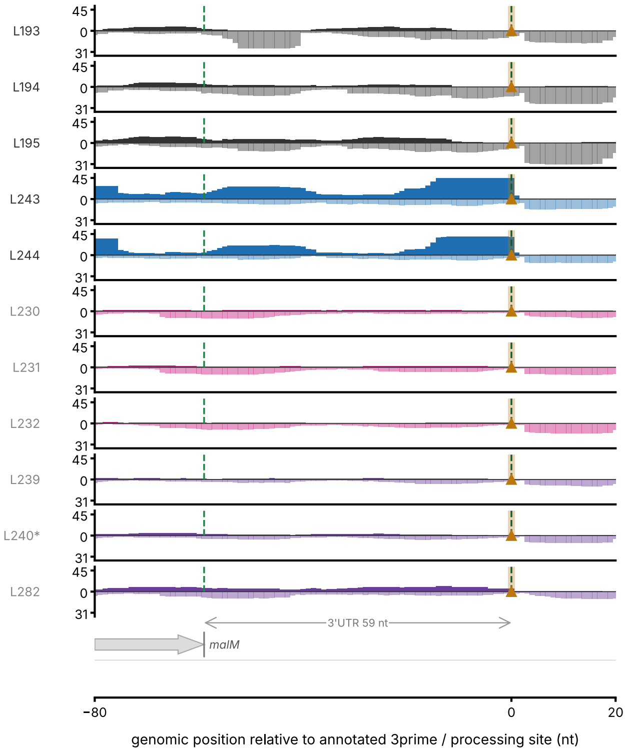


**ydiE 3prime +1299** 1,791,103 + strand fold 51
predicted (U-tract + hairpin)
\+ THIS PEAK +0

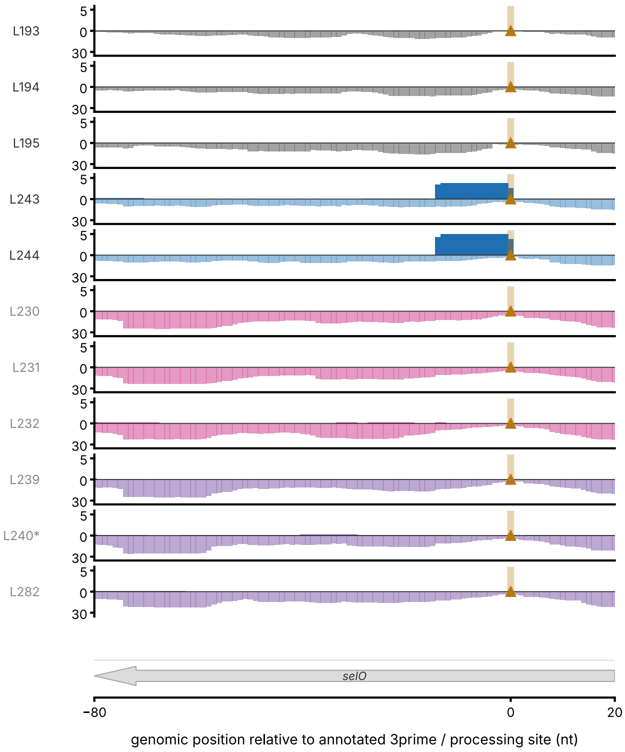


**micF 3prime** 2,313,176 + strand fold 51
annotated transcript 3prime end
\+ micF 3prime +0, THIS PEAK +0

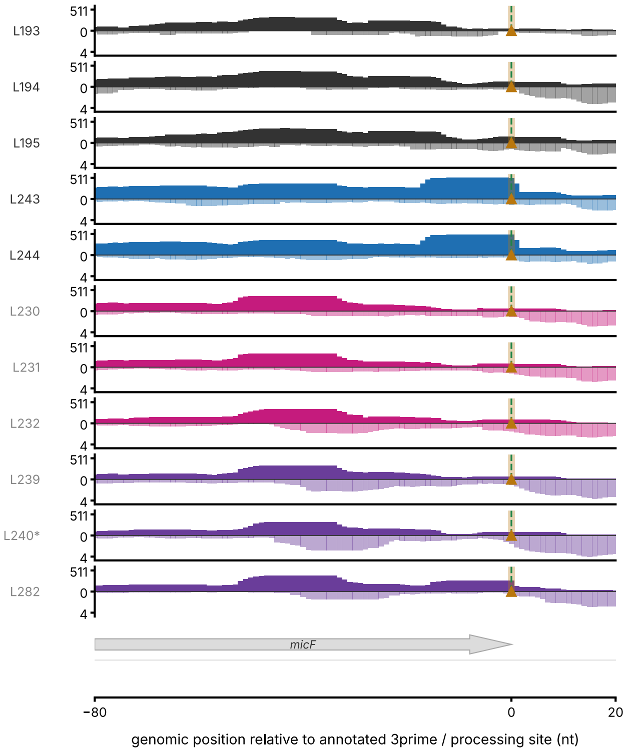


**chiX 3prime** 507,287 + strand fold 50
RegulonDB rho-independent
\+ chiX 3prime +0, RDB term +0, THIS PEAK +0 | - ybaP 3prime -1

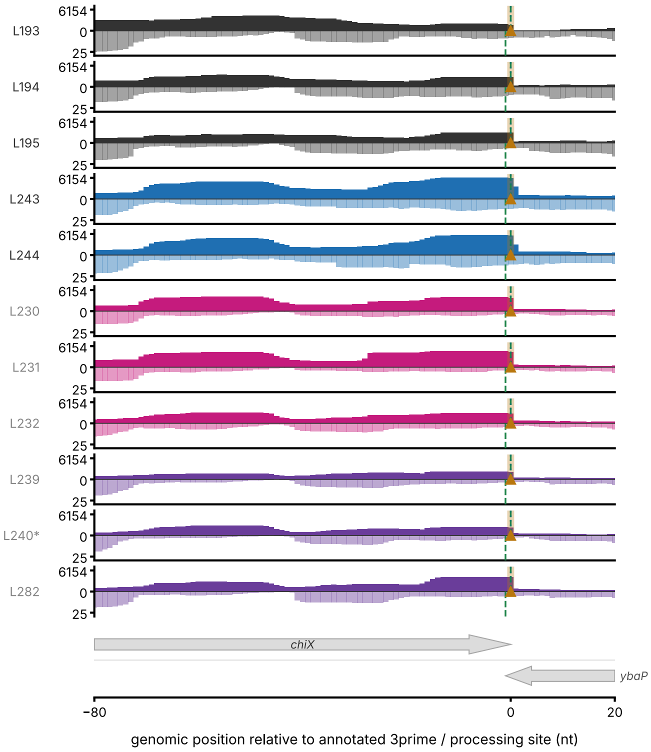

### RNET-seq coverage at the called sites - log2(1+rpm) page 12/22

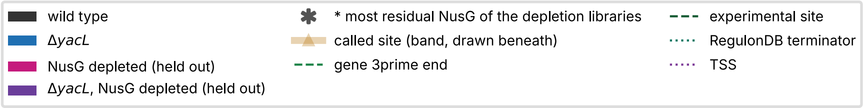


Color is GENOTYPE only. ONE SCALE PER PANEL, shared by every row. The libraries below the rule took no part in calling and are drawn in gray type, for correspondence.
PLUS strand above the axis, MINUS strand below; genomic coordinates. Annotation is drawn only in its own strand half.

**intergenic** 3,444,078 + strand fold 48
unannotated
+ THIS PEAK +0 | - rplO 3prime +27

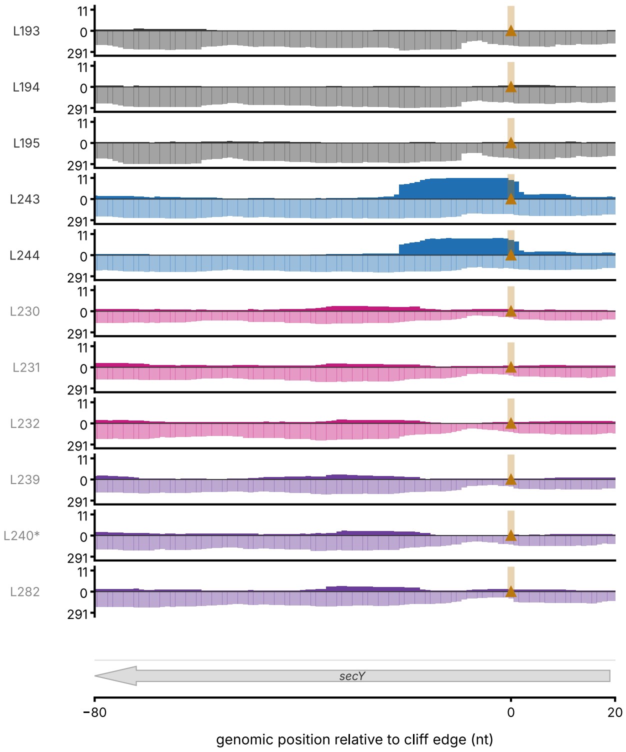


**htpX 3prime +48** 1,911,647 - strand fold 47
experimental S2 intrinsic terminator
+ yebQ 3prime +1 | - THIS PEAK -1, S2 +0, RDB term +4, htpX 3prime +47

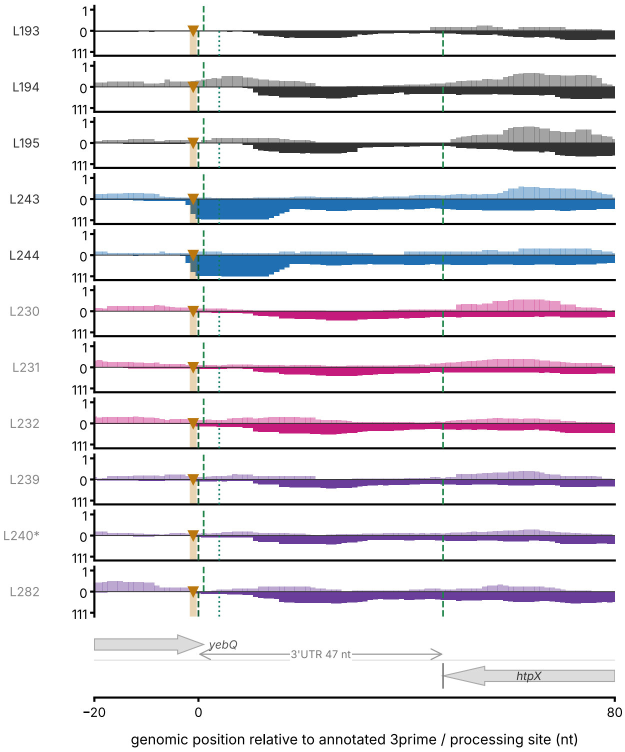


**xylZ 3prime −1** 3,729,387 - strand fold 47
annotated transcript 3prime end
- xylZ 3prime +0, THIS PEAK +1, xylA 3prime +57

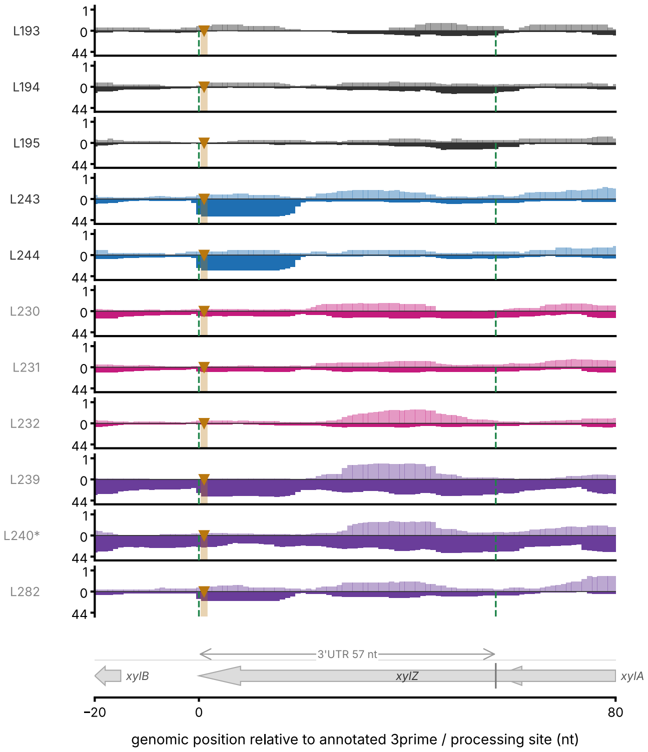


**ibsC 3prime +803** 3,056,087 - strand fold 47
unannotated
+ ssrS 3prime +78 | - THIS PEAK +0

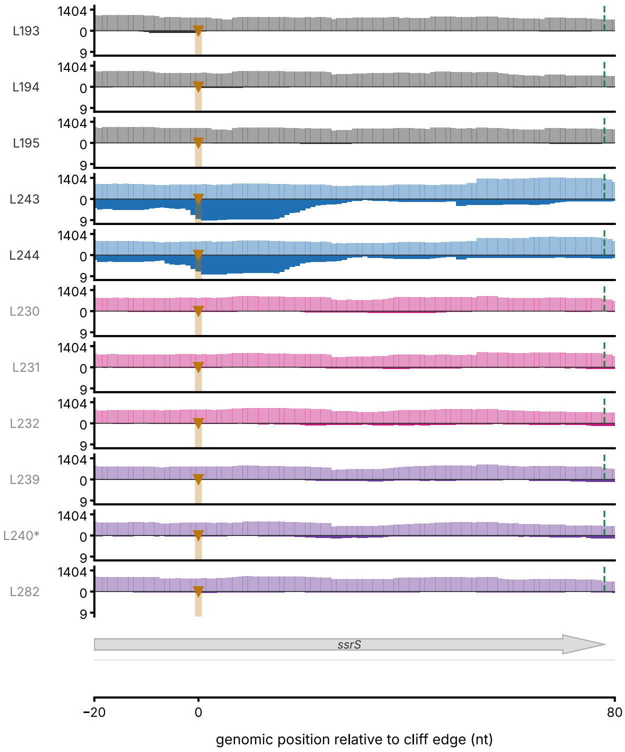

# RNET-seq coverage at the called sites - log2(1+rpm)   page 13/22

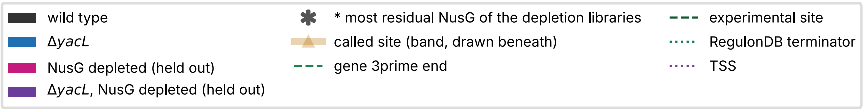


Color is GENOTYPE only. ONE SCALE PER PANEL, shared by every row. The libraries below the rule took no part in calling and are drawn in gray type, for correspondence.
PLUS strand above the axis, MINUS strand below; genomic coordinates. Annotation is drawn only in its own strand half.

**gapA 3prime +56** 1,863,822 + strand fold 45
experimental S2 intrinsic terminator
+ gapA 3prime -51, S2 +0, THIS PEAK +5

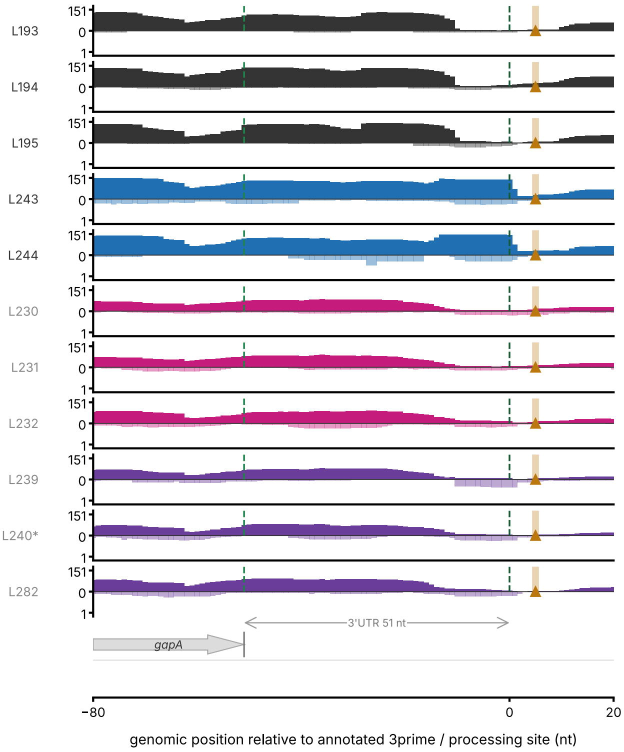


**hns 3prime +51** 1,292,458 - strand fold 44
experimental S2 intrinsic terminator
+ S2 -38 | - S3 -72, S2 +0, THIS PEAK +0, RDB term +3, hns 3prime +51

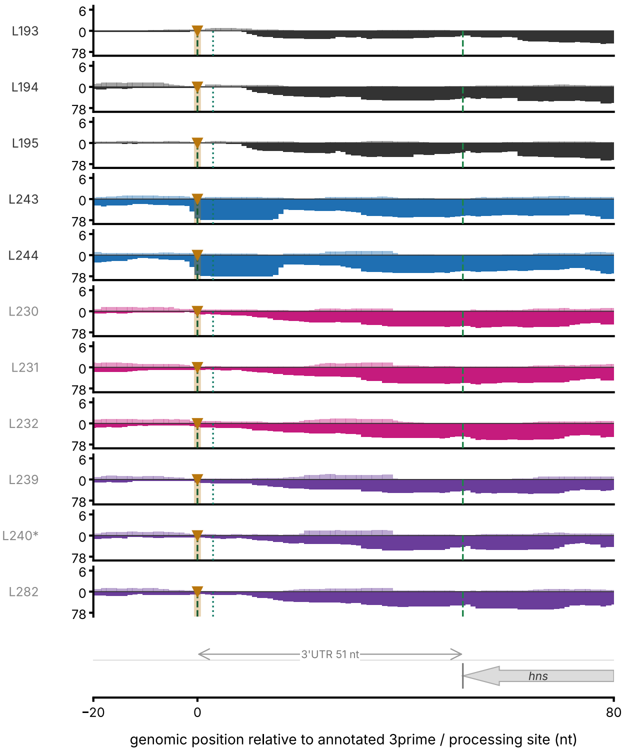


**yoaC 3prime +66** 1,894,498 + strand fold 44
predicted (U-tract + hairpin)
+ yoaC 3prime -66, THIS PEAK +0 | - yoaH 3prime +54

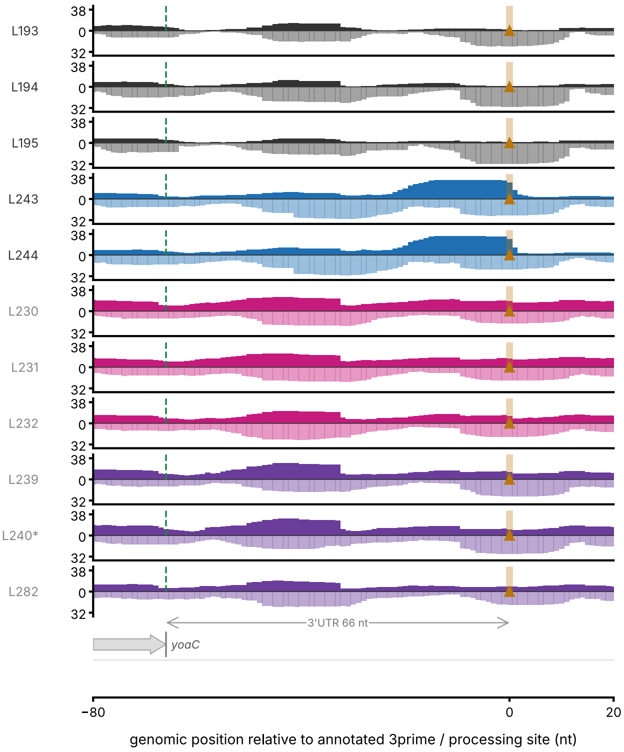


**cspE 3prime +48** 657,549 + strand fold 43
experimental S2 intrinsic terminator
+ cspE 3prime -47, S2 +0, THIS PEAK +1 | - S2 -29, crcB 3prime +7

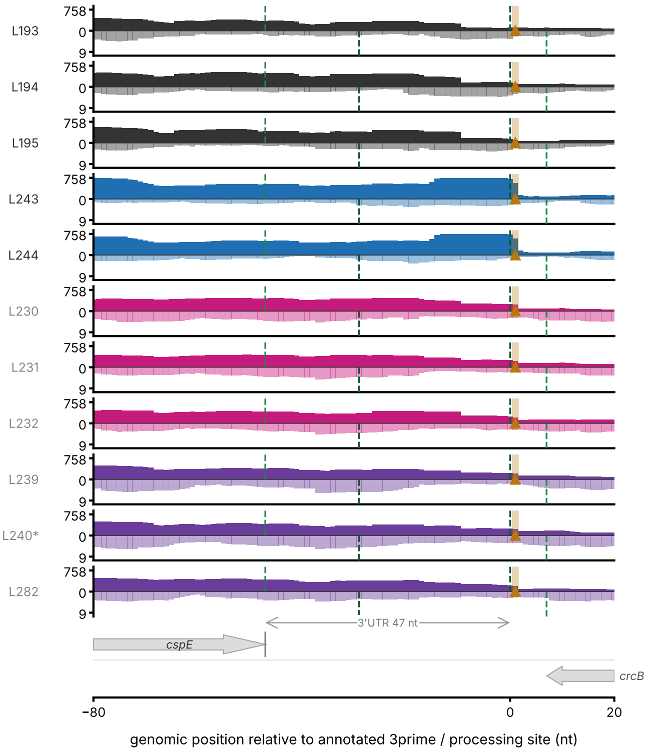

# RNET-seq coverage at the called sites - log2(1+rpm)   page 14/22

- wild type
- Δ*yacL*
- NusG depleted (held out)
- Δ*yacL*, NusG depleted (held out)
- ✱ * most residual NusG of the depletion libraries
- called site (band, drawn beneath)
- gene 3prime end
- experimental site
- RegulonDB terminator
- TSS

Color is GENOTYPE only. ONE SCALE PER PANEL, shared by every row. The libraries below the rule took no part in calling and are drawn in gray type, for correspondence.
PLUS strand above the axis, MINUS strand below; genomic coordinates. Annotation is drawn only in its own strand half.

**ryhB 3prime +5** 3,580,917 - strand fold 42
annotated transcript 3prime end
- TSS nan -63, THIS PEAK -5, ryhB 3prime +0

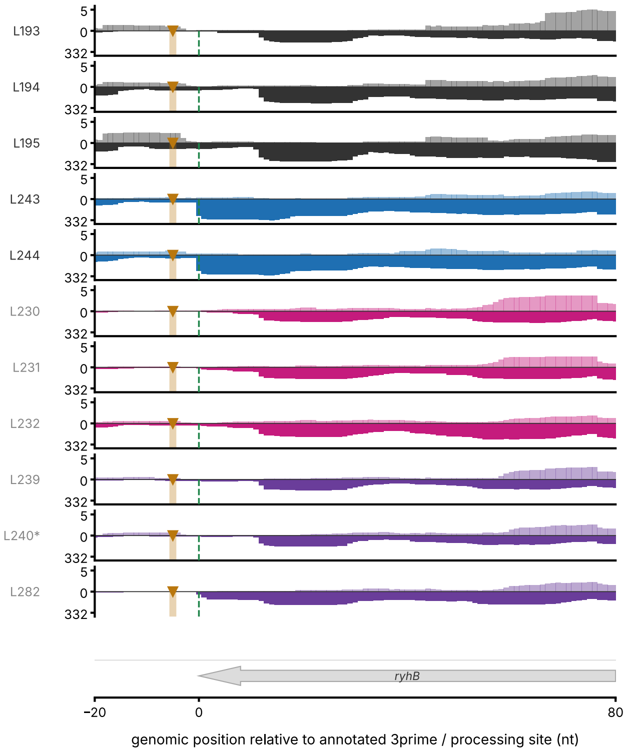



**ompF 3prime +55** 985,839 - strand fold 42
predicted (U-tract + hairpin)
- RDB term -8, S3 +0, THIS PEAK +0, ompF 3prime +55

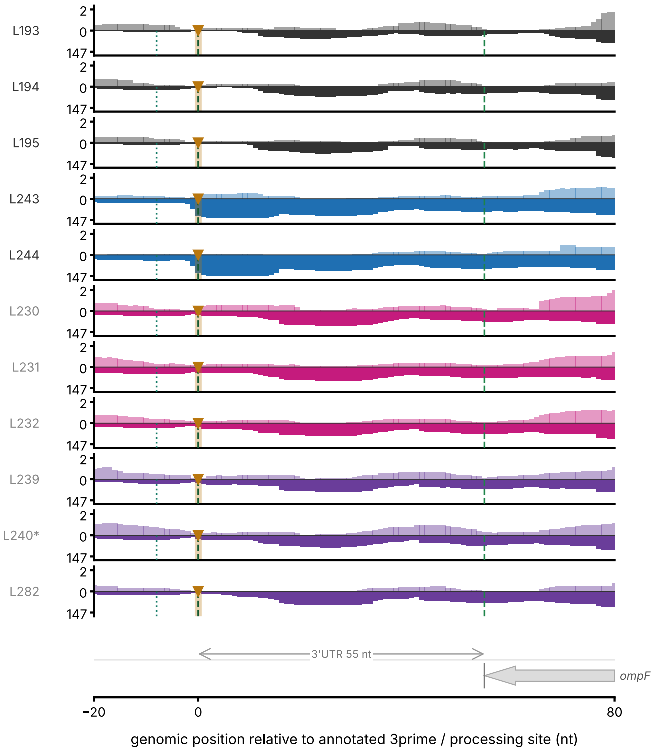



**yobI 3prime +96** 1,946,019 - strand fold 42
predicted (U-tract + hairpin)
- TSS ruvA -3, THIS PEAK +0, TSS ruvA +5

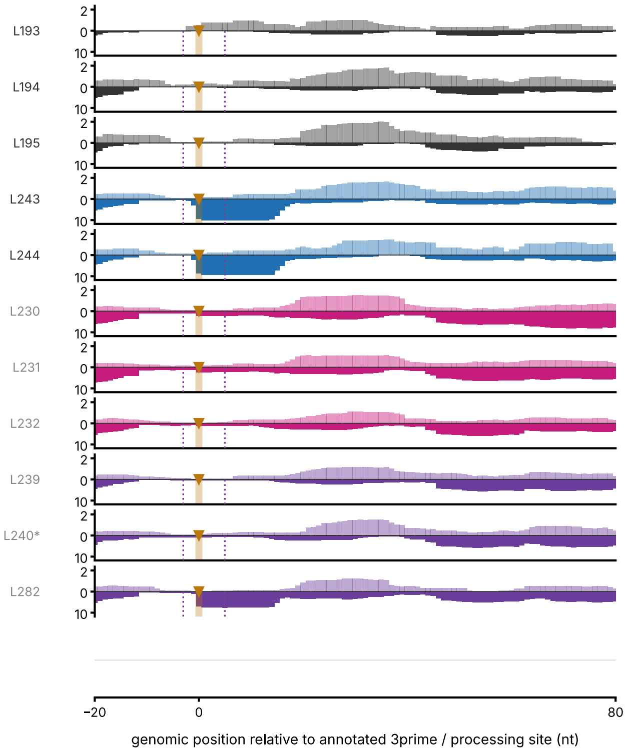



**araD 3prime +22** 65,833 - strand fold 41
predicted (U-tract + hairpin)
- RDB term -33, TSS polB -30, THIS PEAK +0, araD 3prime +22

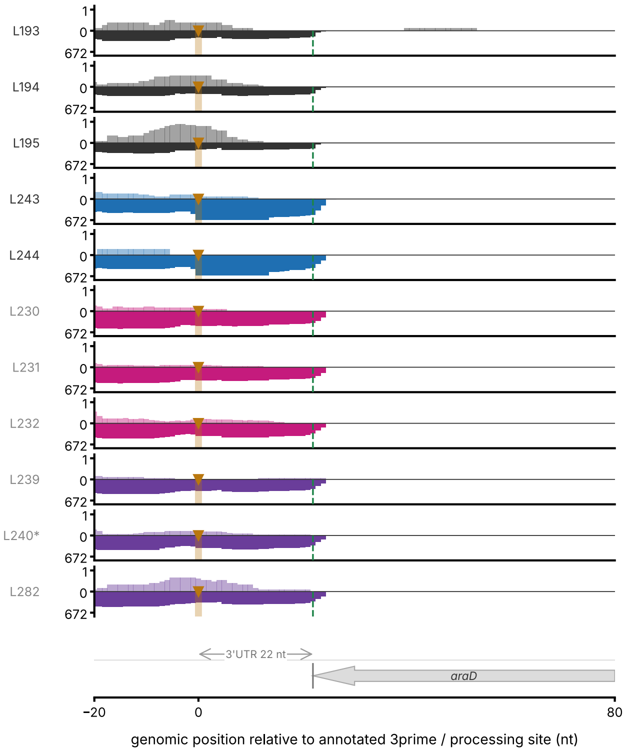

# RNET-seq coverage at the called sites - log2(1+rpm)   page 15/22

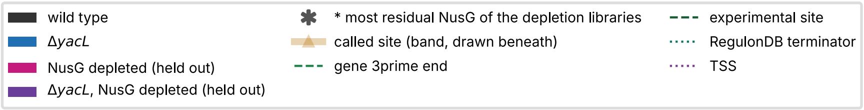


Color is GENOTYPE only. ONE SCALE PER PANEL, shared by every row. The libraries below the rule took no part in calling and are drawn in gray type, for correspondence.
PLUS strand above the axis, MINUS strand below; genomic coordinates. Annotation is drawn only in its own strand half.

**insH2 3prime +324** 574,413 - strand fold 40
predicted (U-tract + hairpin)
\+ quuD 3prime -74 | - THIS PEAK +0

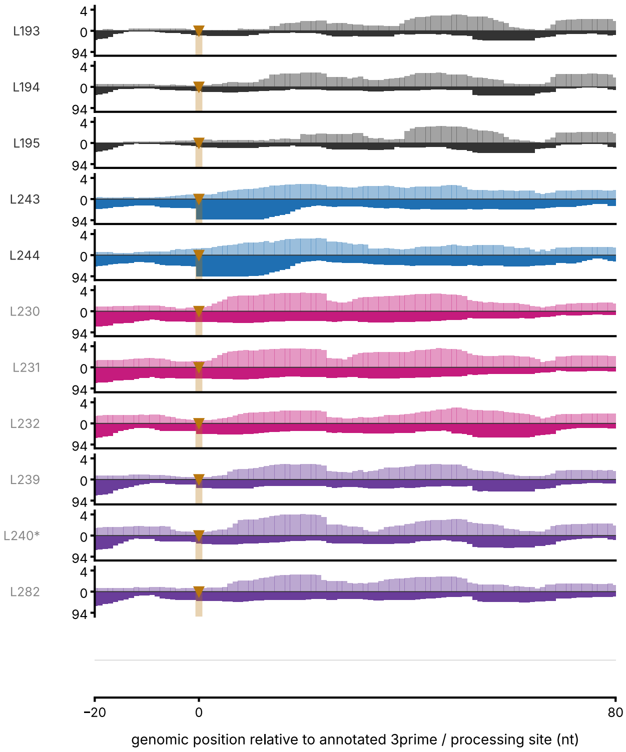


**yhcN 3prime +52** 3,385,853 + strand fold 39
experimental S2 intrinsic terminator
\+ yhcN 3prime -50, S2 +0, THIS PEAK +2 | - yhcO 3prime +6

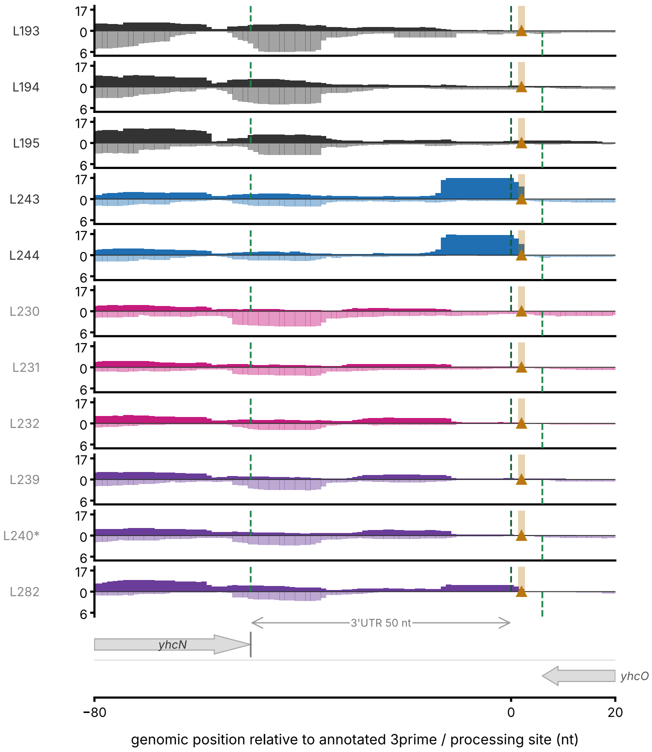


**ybfP 3prime +1589** 717,495 + strand fold 39
unannotated
\+ THIS PEAK +0

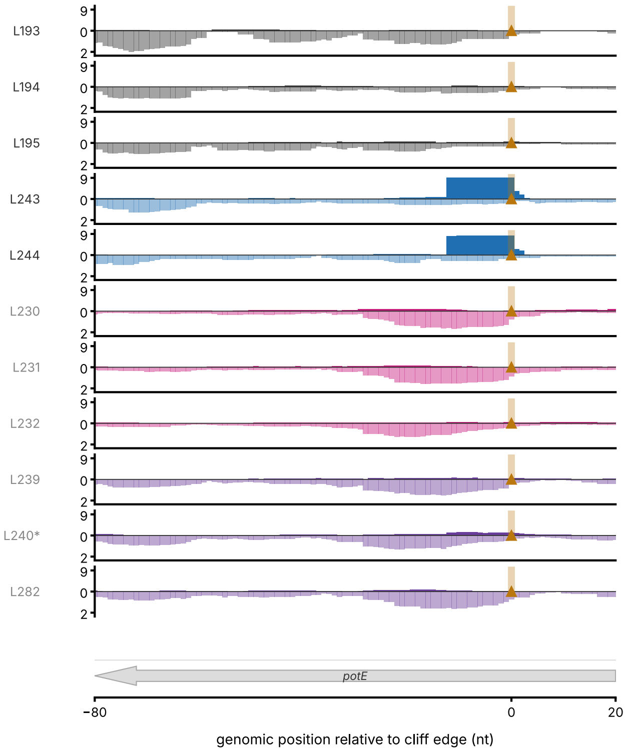


**flgO 3prime** 1,141,063 + strand fold 37
annotated transcript 3prime end
\+ flgL 3prime -77, flgO 3prime +0, THIS PEAK +0 | - S2 +72

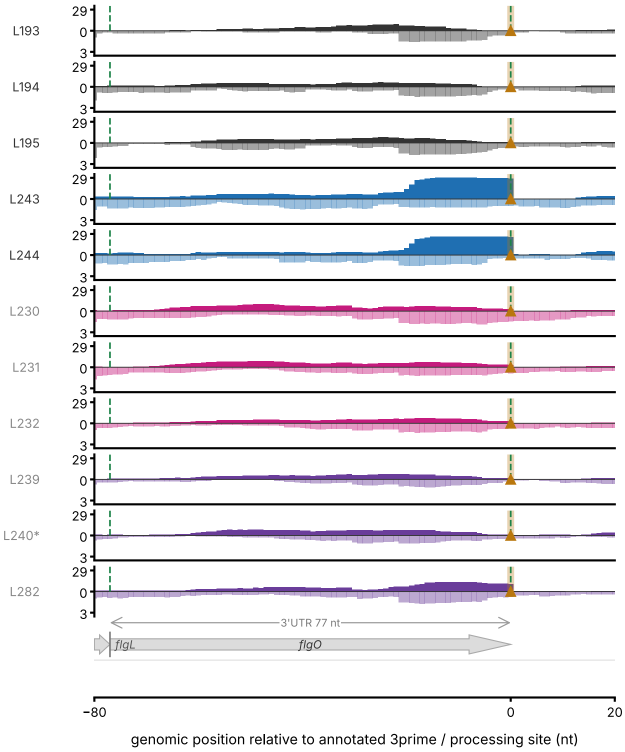

### RNET-seq coverage at the called sites - log2(1+rpm) page 16/22

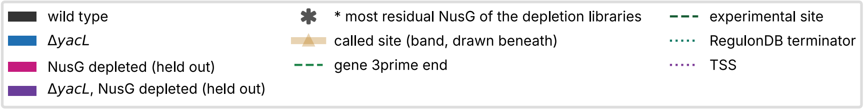


Color is GENOTYPE only. ONE SCALE PER PANEL, shared by every row. The libraries below the rule took no part in calling and are drawn in gray type, for correspondence.
PLUS strand above the axis, MINUS strand below; genomic coordinates. Annotation is drawn only in its own strand half.

**rplI 3prime +56** 4,426,613 + strand fold 36
experimental S2 intrinsic terminator
+ rplI 3prime -51, S2 +0, THIS PEAK +5 | - S3 -32, yjfZ 3prime +20

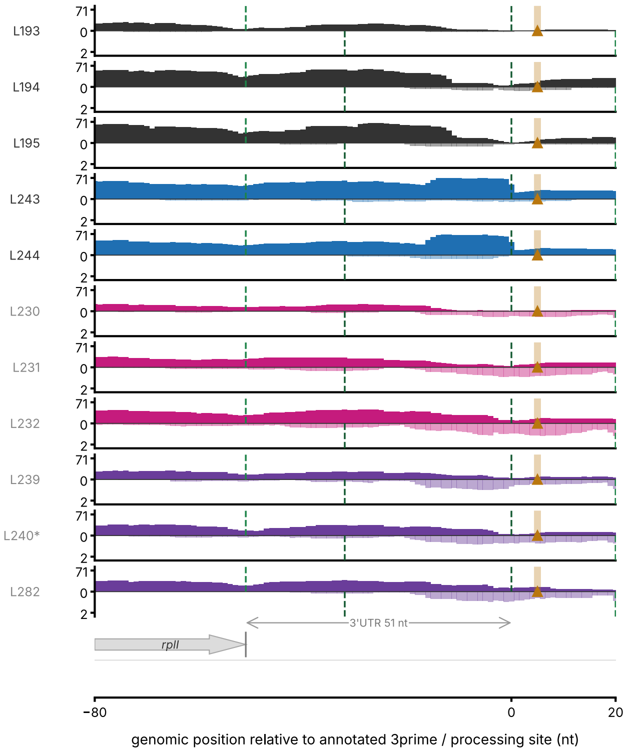


**rpsO 3prime +46** 3,311,369 - strand fold 36
experimental S2 intrinsic terminator
+ sraG 3prime +28 | - TSS pnp -44, THIS PEAK -1, S2 +0, RDB term +2, rpsO 3pri[illegible]

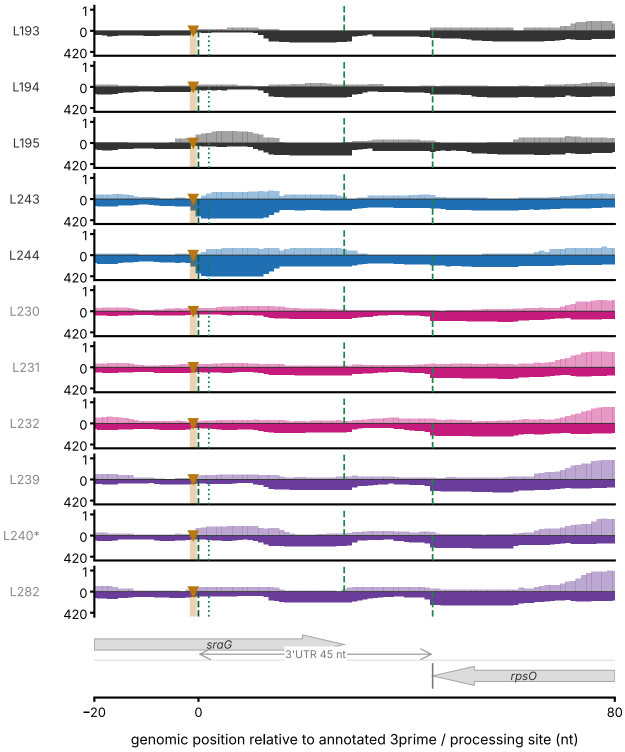


**motR 3prime −1** 1,977,209 - strand fold 36
annotated transcript 3prime end
- RDB term -8, motR 3prime +0, THIS PEAK +1, S3 +2, flhC 3prime +58

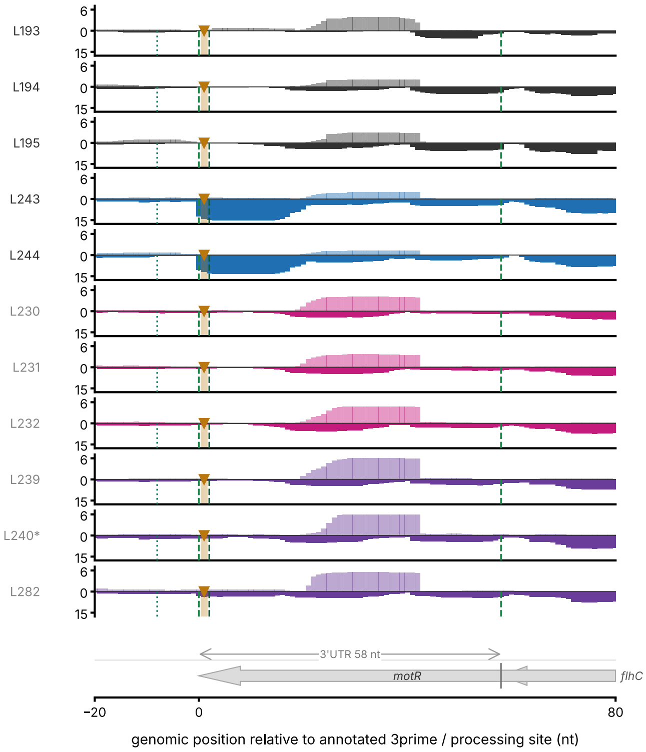


**mdh 3prime +48** 3,383,282 - strand fold 35
experimental S2 intrinsic terminator
+ degS 3prime -15, S3 +33, RDB term +34 | - S2 +0, THIS PEAK +0, mdh 3prime +[illegible]

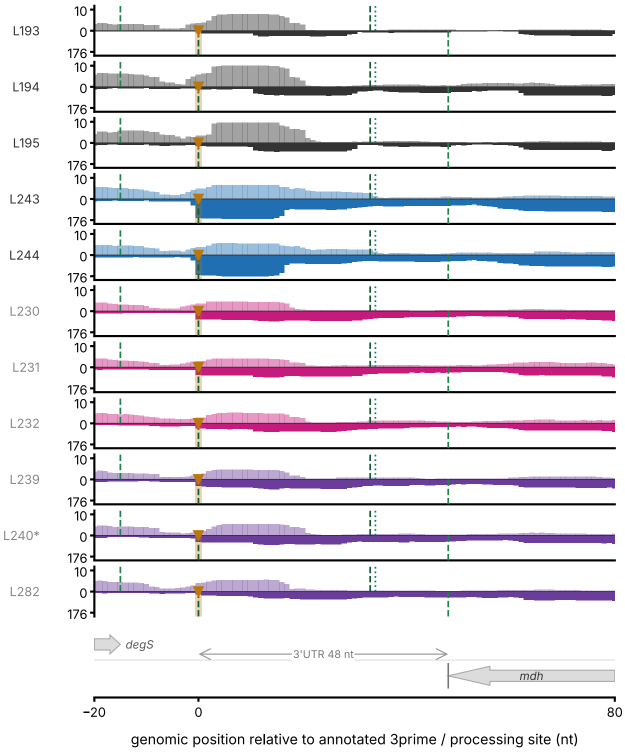

# RNET-seq coverage at the called sites - log2(1+rpm)   page 17/22

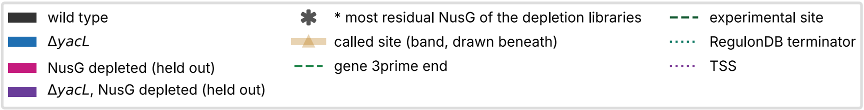


Color is GENOTYPE only. ONE SCALE PER PANEL, shared by every row. The libraries below the rule took no part in calling and are drawn in gray type, for correspondence.
PLUS strand above the axis, MINUS strand below; genomic coordinates. Annotation is drawn only in its own strand half.

**clpX 3prime +59** 458,759 + strand fold 35
RegulonDB rho-independent
+ clpX 3prime -55, RDB term +0, S3 +3, THIS PEAK +4, TSS lon +60, TSS lon +60

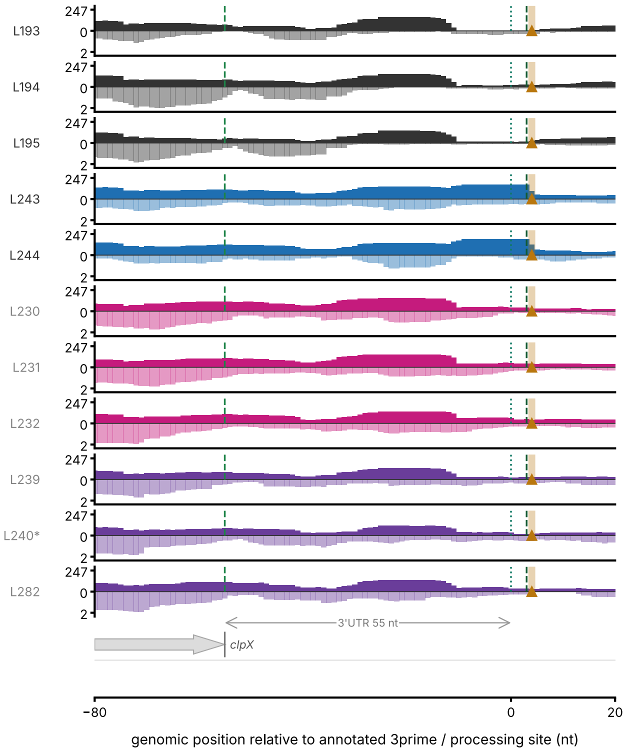


**yhaK 3prime −675** 3,254,345 + strand fold 33
unannotated
+ TSS nan -76, TSS nan -71, TSS nan -54, THIS PEAK +0 | - TSS nan -65

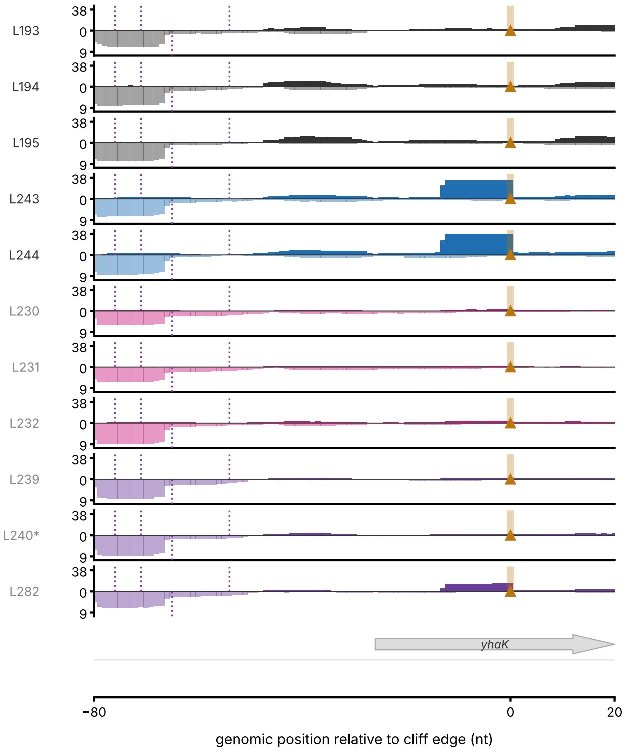


**intergenic** 3,802,418 + strand fold 33
predicted (U-tract + hairpin)
+ THIS PEAK +0

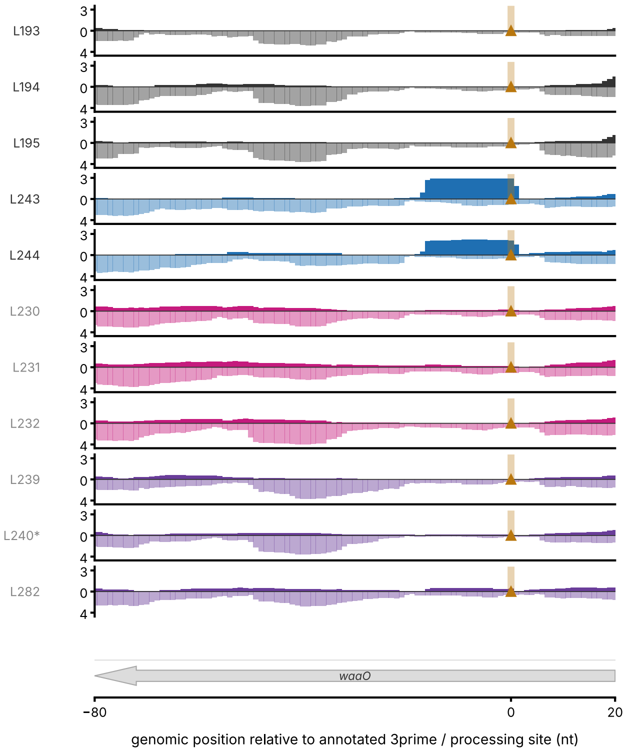


**yagU 3prime +1059** 304,664 + strand fold 32
unannotated
+ THIS PEAK +0

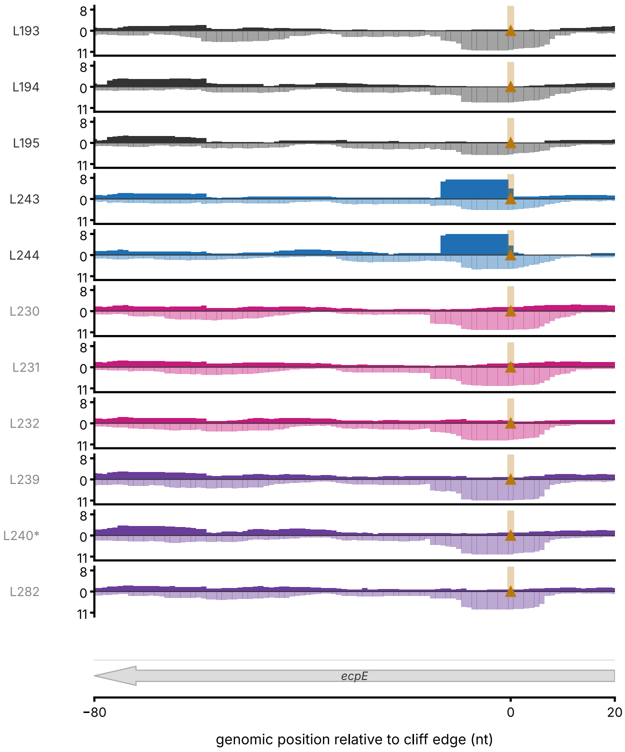

# RNET-seq coverage at the called sites - log2(1+rpm)   page 18/22

- wild type
- Δ*yacL*
- NusG depleted (held out)
- Δ*yacL*, NusG depleted (held out)
- * most residual NusG of the depletion libraries
- called site (band, drawn beneath)
- gene 3prime end
- experimental site
- RegulonDB terminator
- TSS

Color is GENOTYPE only. ONE SCALE PER PANEL, shared by every row. The libraries below the rule took no part in calling and are drawn in gray type, for correspondence.

PLUS strand above the axis, MINUS strand below; genomic coordinates. Annotation is drawn only in its own strand half.

**tufA 3prime +58** 3,470,087 - strand fold 30
predicted (U-tract + hairpin)
- THIS PEAK +0, S2 +6, tufA 3prime +58

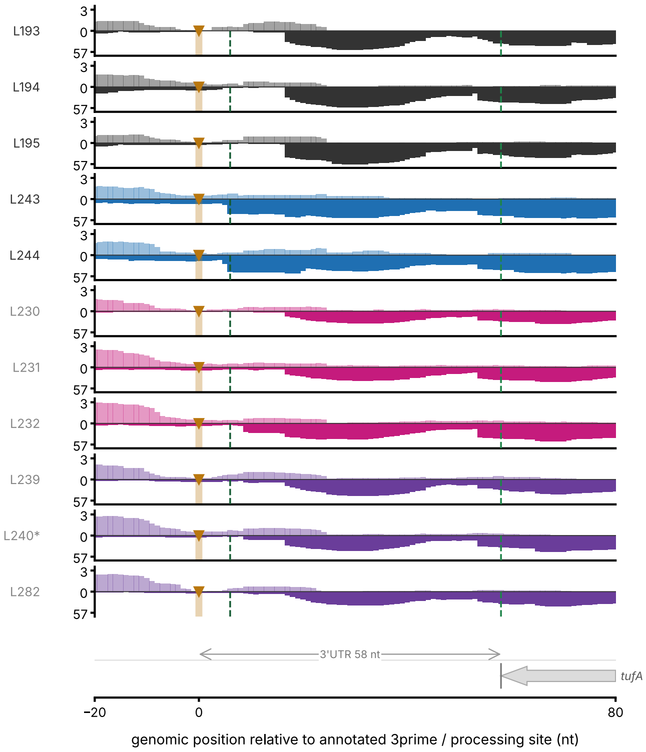



**yfjD 3prime +668** 2,750,728 + strand fold 30
unannotated
+ THIS PEAK +0, TSS nan +35 | - TSS grpE +19

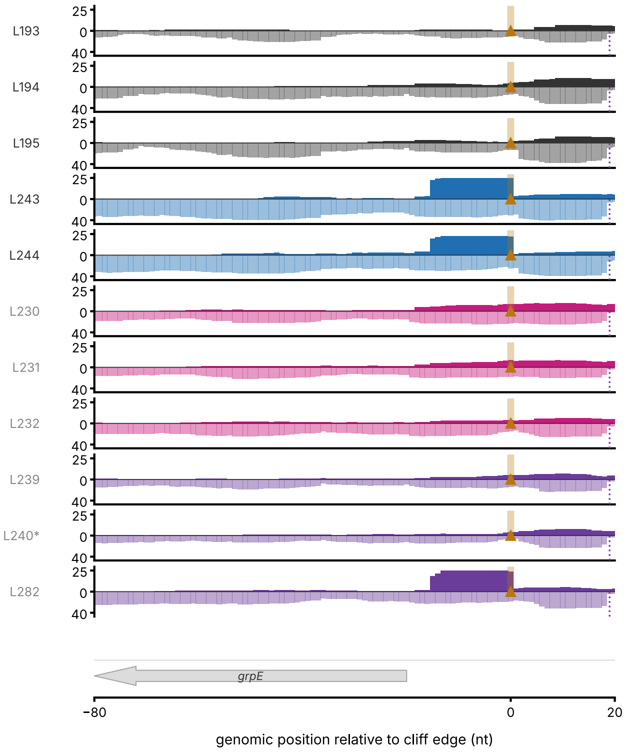



**sgrS 3prime** 77,593 + strand fold 30
annotated transcript 3prime end
+ sgrT 3prime -74, sgrS 3prime +0, S3 +0, THIS PEAK +0

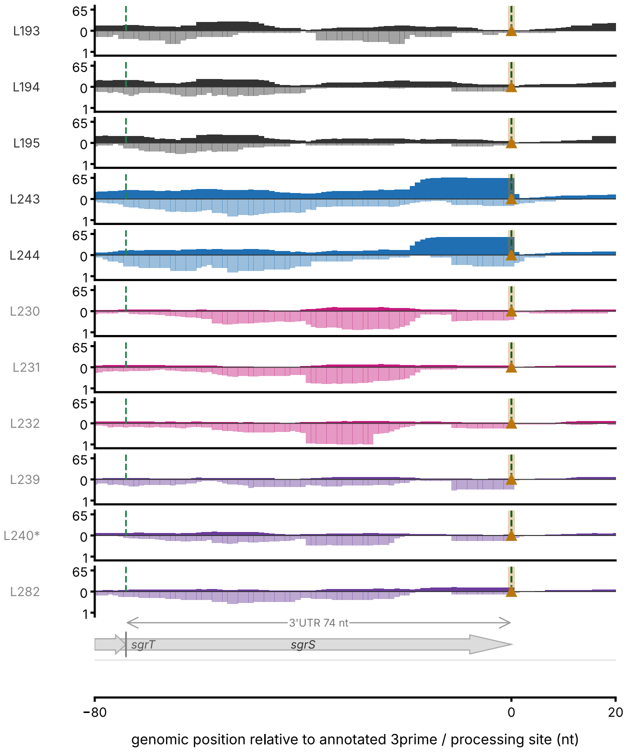



**glmZ 3prime +36** 3,986,639 + strand fold 30
experimental S2 intrinsic terminator
+ glmZ 3prime -35, S2 +0, THIS PEAK +1 | - hemY 3prime +48

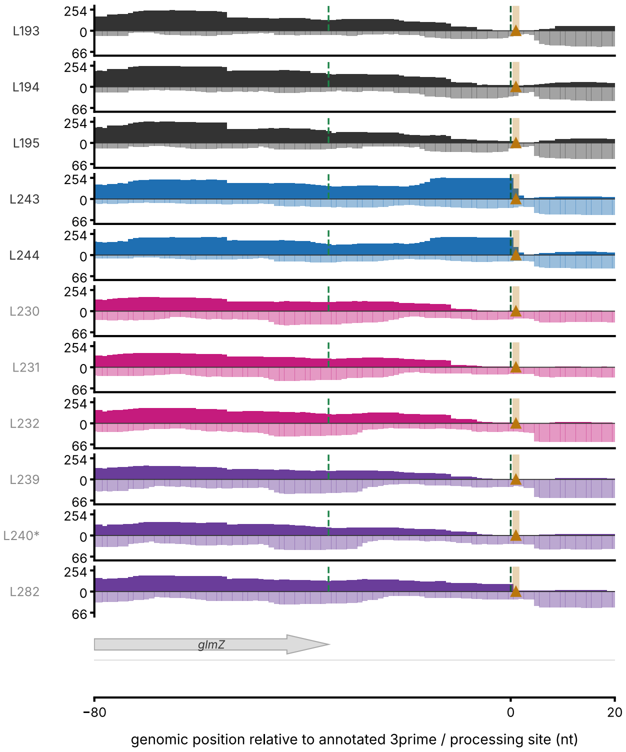

# RNET-seq coverage at the called sites - log2(1+rpm)   page 19/22

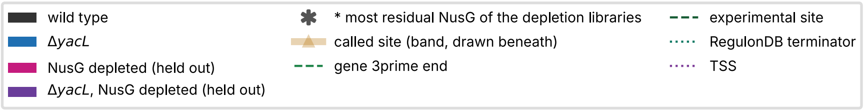


Color is GENOTYPE only. ONE SCALE PER PANEL, shared by every row. The libraries below the rule took no part in calling and are drawn in gray type, for correspondence.
PLUS strand above the axis, MINUS strand below; genomic coordinates. Annotation is drawn only in its own strand half.

**dtpA 3prime +53** 1,714,324 + strand fold 29
experimental S2 intrinsic terminator
+ dtpA 3prime -52, S2 +0, THIS PEAK +1, TSS gstA +4

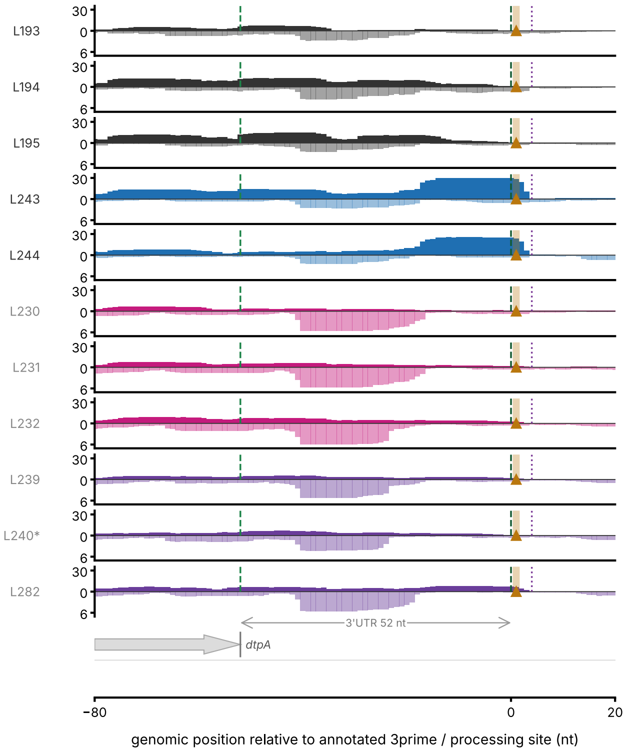


**rplT 3prime +39** 1,799,354 - strand fold 29
experimental S2 intrinsic terminator
- TSS pheM -55, THIS PEAK -2, S2 +0, RDB term +7, rplT 3prime +37

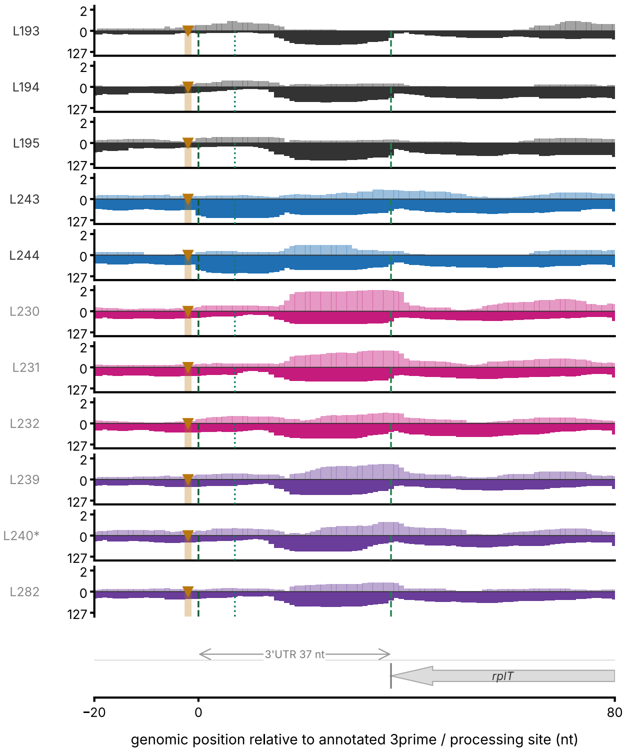


**pyrL 3prime −20** 4,472,419 - strand fold 29
experimental S2 intrinsic terminator
- pyrL 3prime -21, THIS PEAK -1, S2 +0, RDB term +6

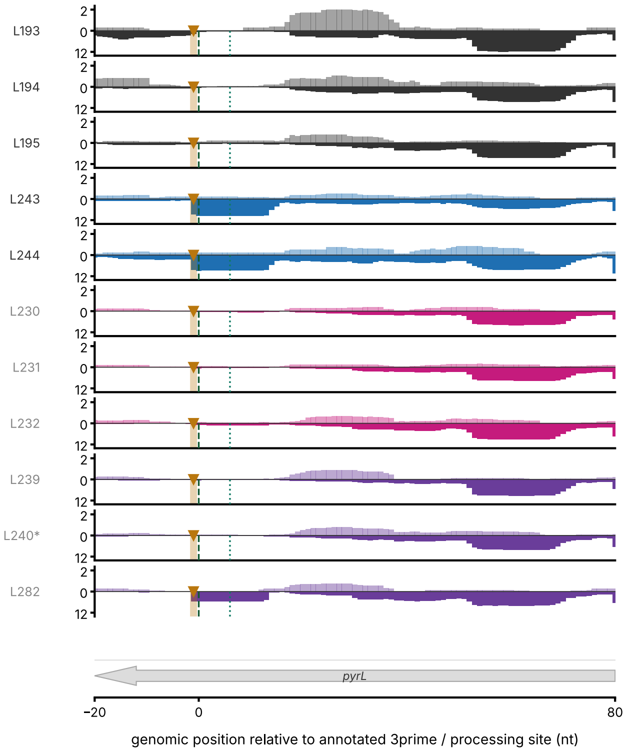


**sdsR 3prime** 1,923,104 - strand fold 28
experimental S2 intrinsic terminator
+ TSS ryeA -40 | - sdsR 3prime +0, S2 +0, THIS PEAK +0

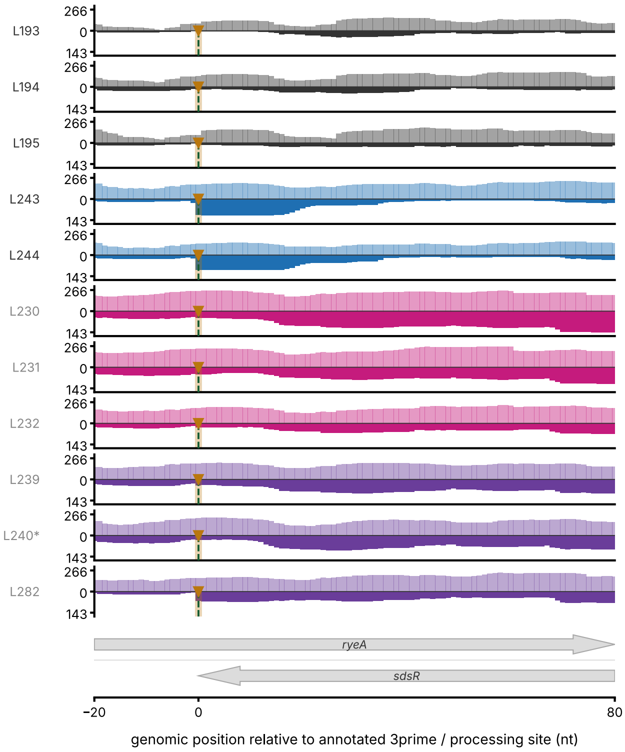

### RNET-seq coverage at the called sites - log2(1+rpm) page 20/22

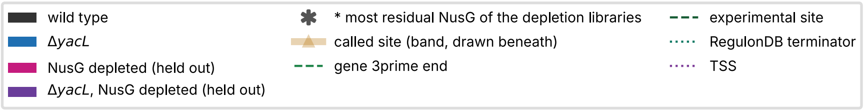


Color is GENOTYPE only. ONE SCALE PER PANEL, shared by every row. The libraries below the rule took no part in calling and are drawn in gray type, for correspondence.
PLUS strand above the axis, MINUS strand below; genomic coordinates. Annotation is drawn only in its own strand half.

**waaZ 3prime +105** 3,799,240 - strand fold 28
unannotated
- THIS PEAK +0

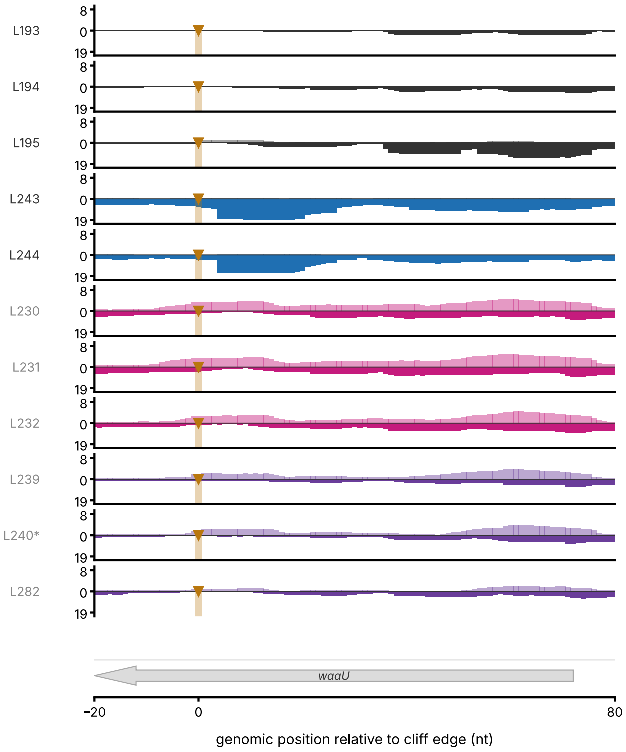


**hupB 3prime +61** 461,784 + strand fold 28
experimental S2 intrinsic terminator
+ hupB 3prime -61, RDB term -42, RDB term -6, S2 +0, THIS PEAK +0, TSS ppiD +35

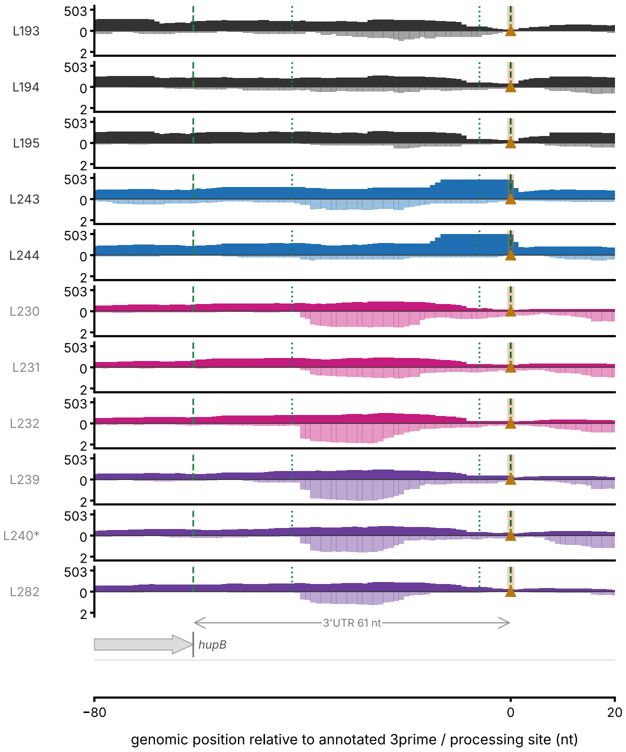


**ypfM 3prime +96** 2,590,711 - strand fold 27
experimental S2 intrinsic terminator
+ acrD 3prime -5 | - THIS PEAK -2, S2 +0

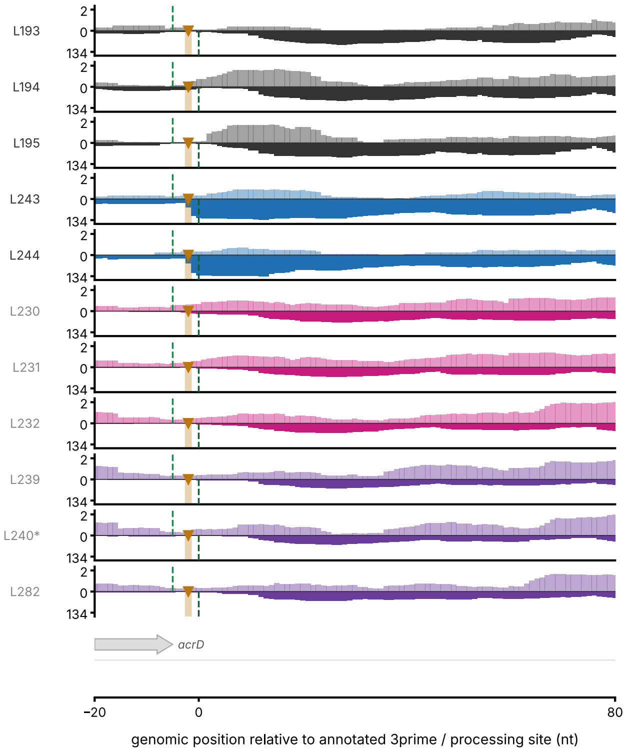


**gpmA 3prime +58** 786,785 - strand fold 27
predicted (U-tract + hairpin)
+ RDB term +36, S3 +39 | - THIS PEAK +0, S2 +7, gpmA 3prime +58

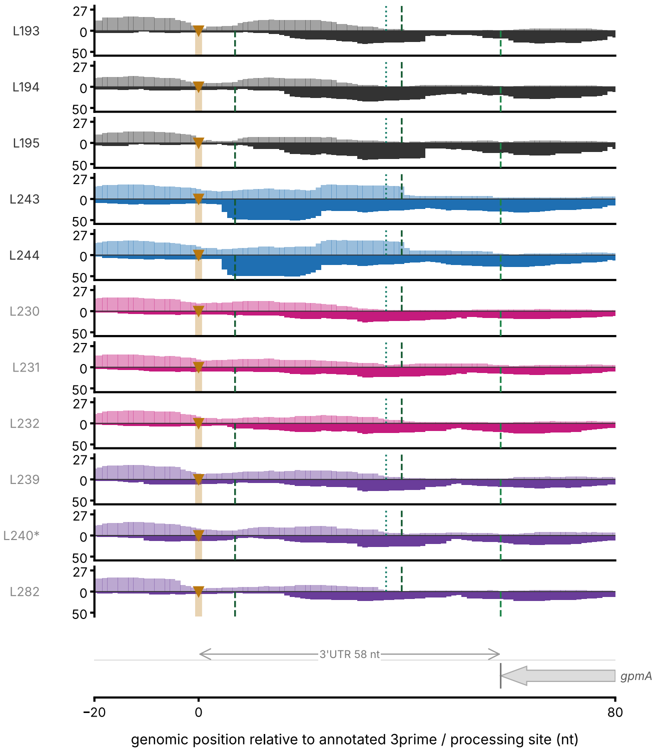

# RNET-seq coverage at the called sites - log2(1+rpm)   page 21/22

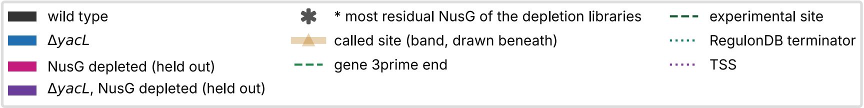



Color is GENOTYPE only. ONE SCALE PER PANEL, shared by every row. The libraries below the rule took no part in calling and are drawn in gray type, for correspondence.
PLUS strand above the axis, MINUS strand below; genomic coordinates. Annotation is drawn only in its own strand half.

**gadY 3prime +4** 3,664,973 + strand fold 27
annotated transcript 3prime end
+ RDB term -8, gadY 3prime +0, S3 +0, THIS PEAK +4 | - RDB term -54, gadX 3prime +17

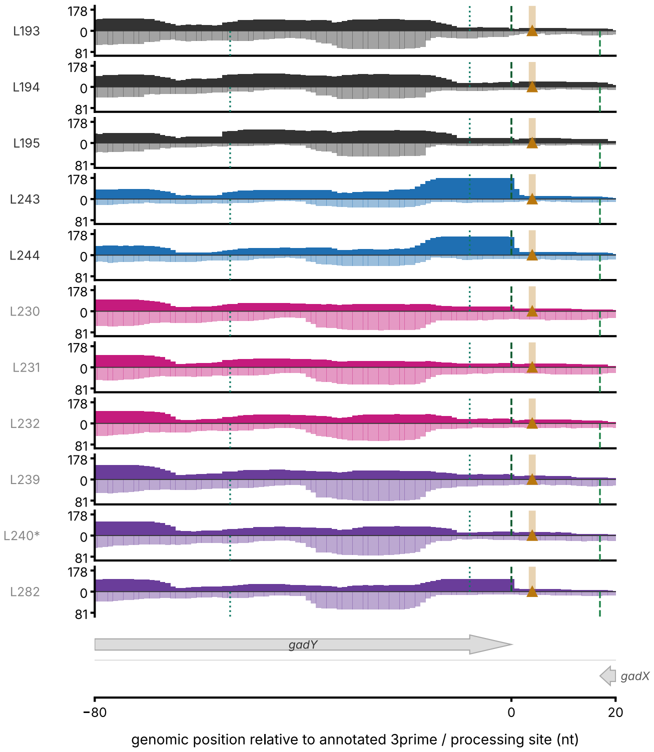



**yehA 3prime +82** 2,187,298 - strand fold 26
predicted (U-tract + hairpin)
+ rcnB 3prime +0 | - THIS PEAK +0

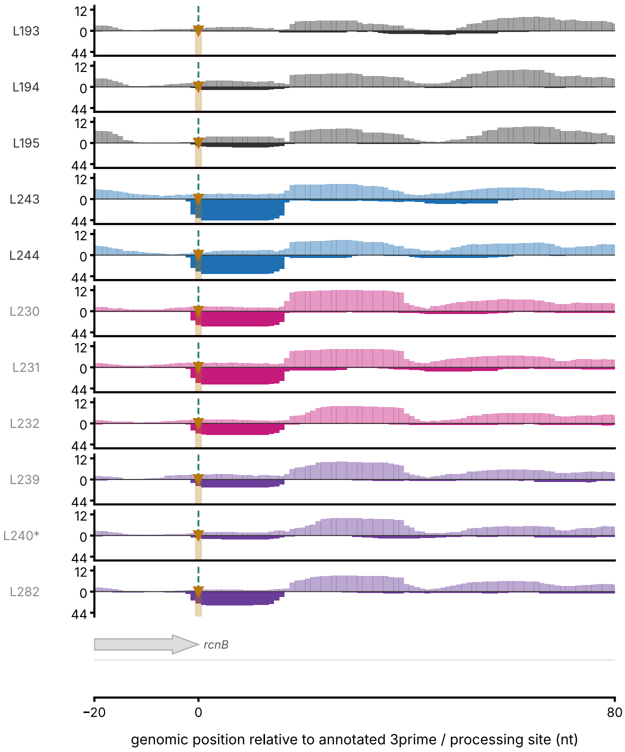



**proS 3prime +37** 217,020 - strand fold 26
RegulonDB rho-independent
- S3 +0, RDB term +0, THIS PEAK +0, proS 3prime +37

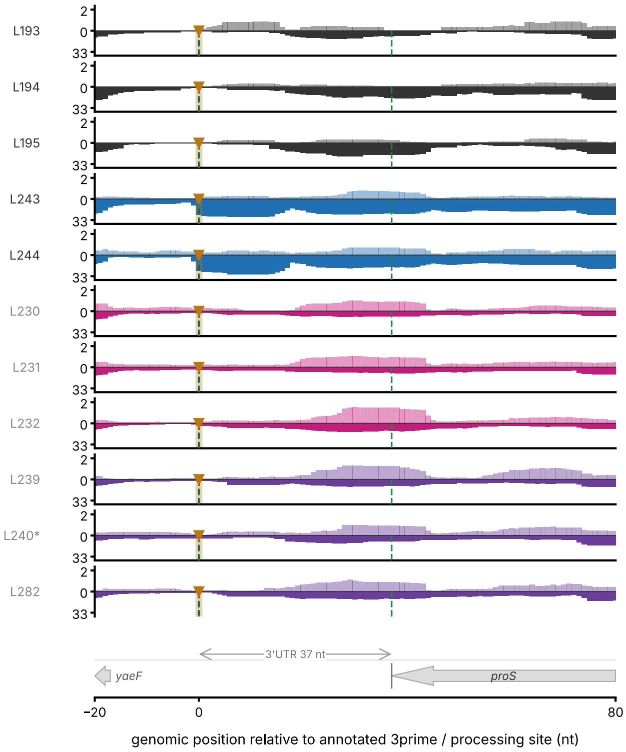



**tufB 3prime +61** 4,177,189 + strand fold 26
experimental S2 intrinsic terminator
+ tufB 3prime -59, TSS secE -10, RDB term -2, S2 +0, THIS PEAK +2

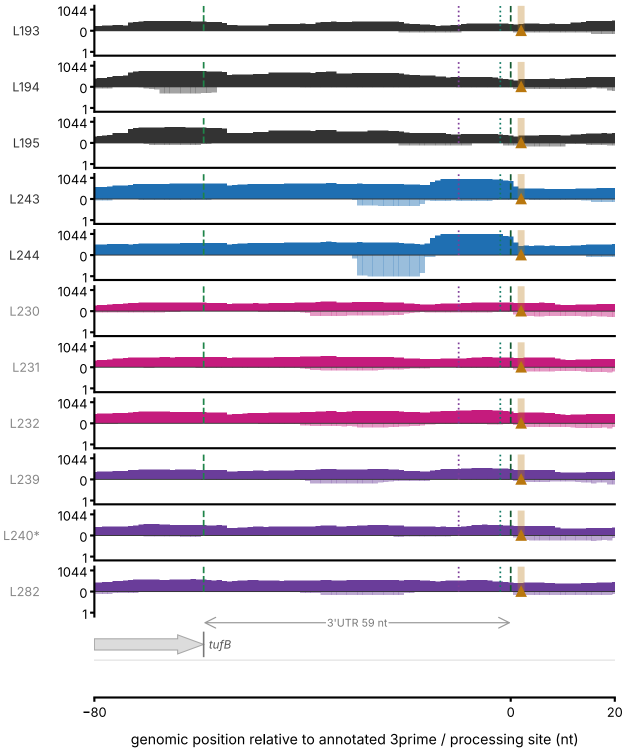

# RNET-seq coverage at the called sites - log2(1+rpm)   page 22/22

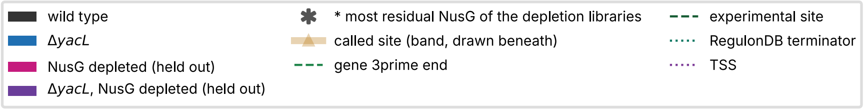



Color is GENOTYPE only. ONE SCALE PER PANEL, shared by every row. The libraries below the rule took no part in calling and are drawn in gray type, for correspondence.

PLUS strand above the axis, MINUS strand below; genomic coordinates. Annotation is drawn only in its own strand half.

**rho 3prime +47** 3,967,723 + strand fold 25
experimental S2 intrinsic terminator
\+ rho 3prime -46, S2 +0, THIS PEAK +1, RDB term +9, TSS wecA +78

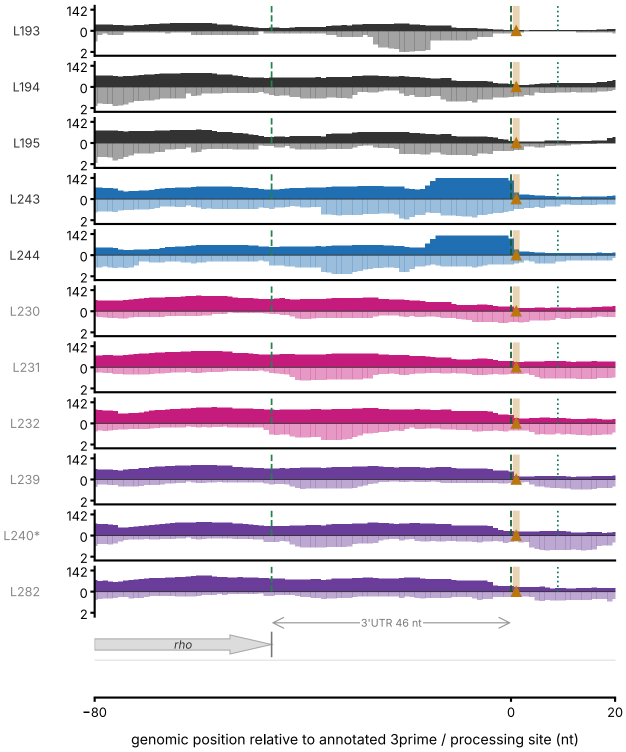



**matP 3prime +1219** 1,020,156 + strand fold 25
unannotated
\+ THIS PEAK +0 | - TSS ompA +31, TSS ompA +35

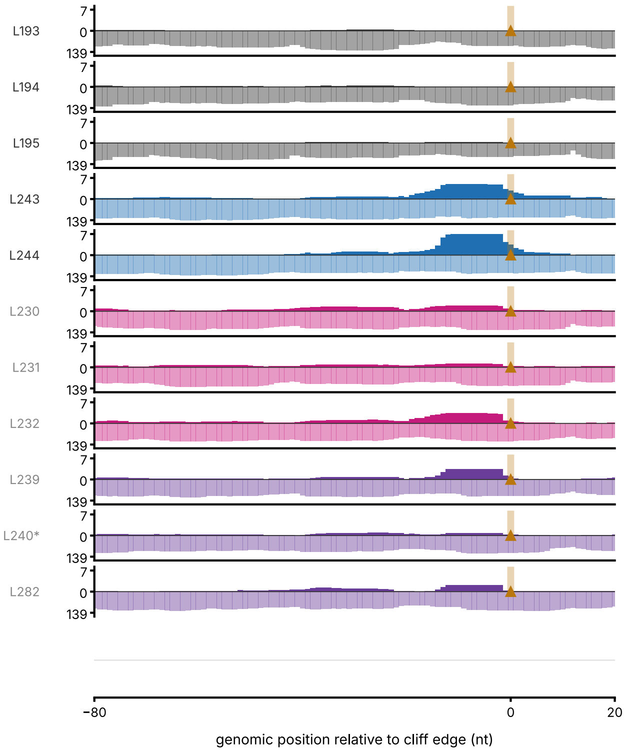

**Figure S7. RNA 3' ends accumulate on RNAP in Δ*yacL* cells. Related to Figure 3.**

Representative RNET-seq coverage plots for all 86 sites exhibiting significant polymerase accumulation in Δ*yacL* cells. Coverage is shown as log2(1 + rpm) for wild-type (gray), Δ*yacL* (blue), NusG-depleted (pink), and Δ*yacL* NusG-depleted (purple) samples. Independent biological replicates are displayed separately. The position identified by the peak-calling pipeline is indicated by the orange triangle. Experimentally mapped transcript 3' ends, gene boundaries, transcription start sites, and annotated terminators are marked as indicated. Plus-strand coverage is plotted above the axis and minus-strand coverage below the axis. Genomic positions are shown relative to the annotated transcript 3' end or processing site. Pages 1-22 display all loci satisfying the significance criteria described in STAR Methods.

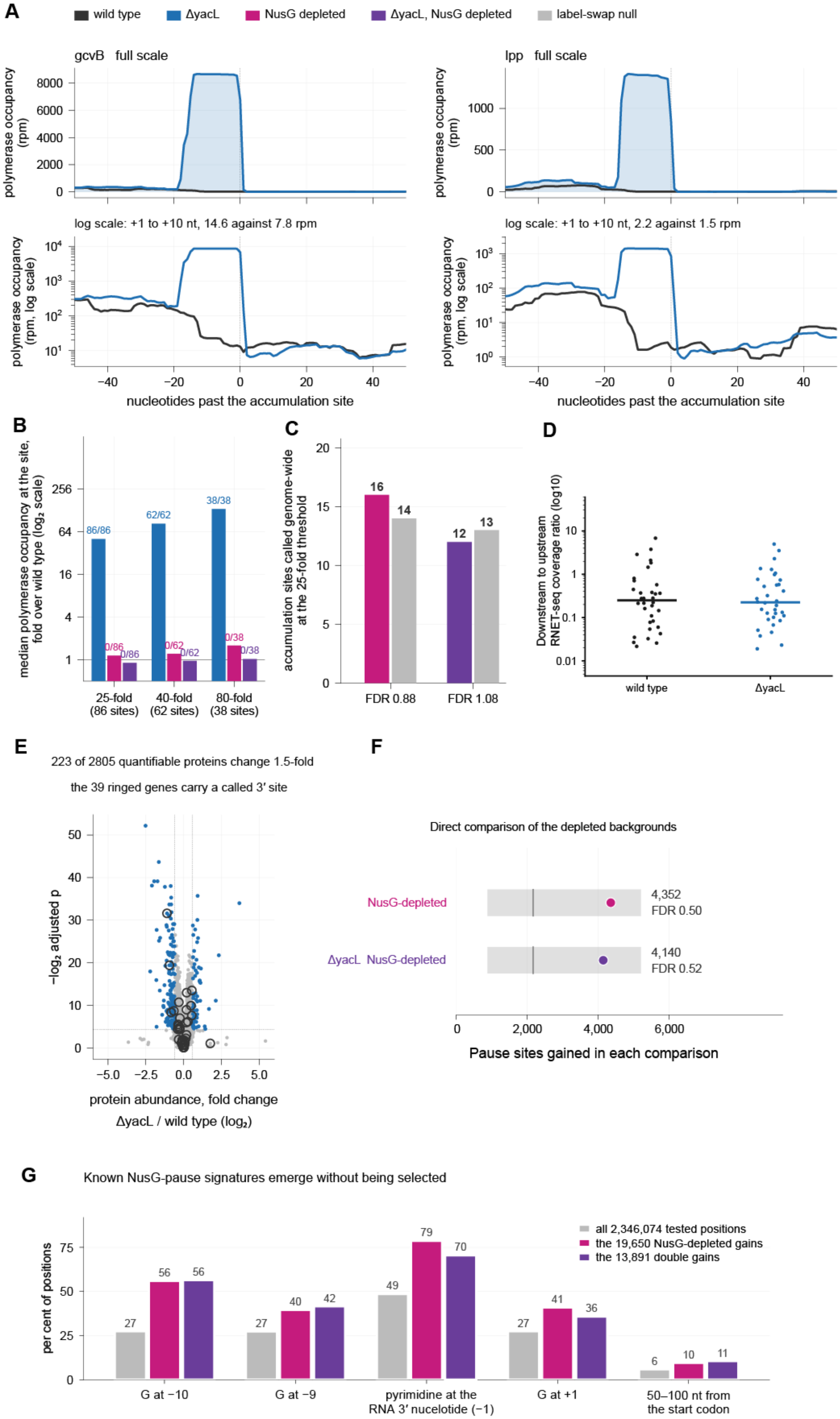

A
wild type
ΔyacL
NusG depleted
ΔyacL, NusG depleted
label-swap null
gcvB full scale
polymerase occupancy (rpm)
8000
6000
4000
2000
0
lpp full scale
polymerase occupancy (rpm)
1000
500
0
log scale: +1 to +10 nt, 14.6 against 7.8 rpm
polymerase occupancy (rpm, log scale)
$10^4$
$10^3$
$10^2$
$10^1$
−40 −20 0 20 40
nucleotides past the accumulation site
log scale: +1 to +10 nt, 2.2 against 1.5 rpm
polymerase occupancy (rpm, log scale)
$10^3$
$10^2$
$10^1$
$10^0$
−40 −20 0 20 40
nucleotides past the accumulation site
B
median polymerase occupancy at the site, fold over wild type ($log_2$ scale)
256
64
16
4
1
86/86 0/86 0/86
62/62 0/62 0/62
38/38 0/38 0/38
25-fold (86 sites)
40-fold (62 sites)
80-fold (38 sites)
C
accumulation sites called genome-wide at the 25-fold threshold
20
15
10
5
0
16 14
12 13
FDR 0.88
FDR 1.08
D
Downstream to upstream RNET-seq coverage ratio (log10)
10
1
0.1
0.01
wild type
ΔyacL
E
223 of 2805 quantifiable proteins change 1.5-fold
the 39 ringed genes carry a called 3′ site
$-log_2$ adjusted p
50
40
30
20
10
0
−5.0 −2.5 0.0 2.5 5.0
protein abundance, fold change
ΔyacL / wild type ($log_2$)
F
Direct comparison of the depleted backgrounds
NusG-depleted
4,352
FDR 0.50
ΔyacL NusG-depleted
4,140
FDR 0.52
0 2,000 4,000 6,000
Pause sites gained in each comparison
G
Known NusG-pause signatures emerge without being selected
per cent of positions
75
50
25
0
all 2,346,074 tested positions
the 19,650 NusG-depleted gains
the 13,891 double gains
27 56 56
G at −10
27 40 42
G at −9
49 79 70
pyrimidine at the RNA 3′ nucelotide (−1)
27 41 36
G at +1
6 10 11
50–100 nt from the start codon

**Figure S8. RNA 3' ends accumulate on RNAP in Δ*yacL* cells, termination efficiency is unchanged, and site formation requires NusG. Related to Figure 3.**

**(A)** RNET-seq coverage at the *gcvB* and *lpp* accumulation sites in wild-type and Δ*yacL* cells. Top, coverage displayed on a linear scale. Bottom, identical regions displayed on a logarithmic scale to visualize signal downstream of the accumulation site. Dashed lines indicate the called site. Occupancy at the called site rises 132-fold at gcvB and 108-fold at lpp in Δ*yacL* cells. Downstream of the site, over +1 to +10 nt, coverage rises only from 7.8 to 14.6 rpm at gcvB and from 1.5 to 2.2 rpm at lpp.

**(B)** Dependence of accumulation sites on NusG. Median enrichment over wild type is shown for the three independently called site sets (25-fold, 40-fold, and 80-fold thresholds) in Δ*yacL* (blue) NusG-depleted (pink), and Δ*yacL* NusG-depleted (purple) cells. Numbers indicate the sites reaching the corresponding calling threshold in each genotype. All sites exceed threshold in Δ*yacL* by construction, whereas none do so in either NusG-depleted background.

**(C)** Genome-wide detection of accumulation sites in NusG-depleted (pink), and ΔyacL NusG-depleted cells, called at the same 25-fold threshold as the primary scan and shown beside the matching label-swap null expectations (gray). Neither background is distinguishable from its null and no called position lay within 25 nt of one of the 86 accumulation sites.

**(D)** The elongating polymerase arriving at each accumulation site, against the elongating polymerase 50–150 nt past it (STAR Methods). The site lies in neither window, so the ratio is independent of how much polymerase is retained there. Of the 86 sites, 34 have an arriving body of at least 1 rpm in both genotypes. Medians are 0.249 in wild type and 0.224 in Δ*yacL*, a 1.08-fold difference (95% confidence interval 0.71 to 1.39), lower in Δ*yacL* at 16 of 34 sites, paired Wilcoxon $p = 0.75$; the genotypes are equivalent within 1.5-fold (two one-sided tests, $p = 0.002$). Termination efficiency per elongating polymerase is therefore unchanged.

**(E)** Whole-cell DIA proteomics comparing Δ*yacL* and wild-type cells (five biological replicates per genotype). Dotted lines indicate adjusted $p = 0.05$ and a 1.5-fold abundance change. Of 2,805 quantifiable proteins, 223 pass both thresholds, with 66 increased and 157 decreased in Δ*yacL* cells. Ringed points denote the 39 quantified proteins encoded by genes containing a called accumulation site.

**(F)** Direct comparison of the two NusG-depleted backgrounds. Positions higher in one depleted background than in the other were called with the same rule used for gained pauses, applied in each direction with the other depleted background as reference, and assessed against a shared label-swap null. 4,352 sites were higher in NusG-depleted cells and 4,140 sites were higher in Δ*yacL* NusG-depleted cells (FDR = 0.50 and 0.52, respectively). Thus, deletion of *yacL* does not measurably alter the pausing landscape of NusG-depleted cells.

**(G)** Independent validation of the pause-site sets gained relative to wild-type using features not used during pause-site calling. Shown are the proportions of sites containing G residues at positions −10 and −9 relative to the RNA 3' end, a pyrimidine at the RNA 3' nucleotide (−1), a G at +1, or occurring 50–100 nt downstream of a translation start codon. Frequencies are shown for all tested positions (gray), the 19,650 pause sites gained upon NusG depletion (magenta), and the 13,891 pause sites gained in Δ*yacL* NusG-depleted cells (purple) relative to wild-type. The two gained pause-site sets display nearly identical sequence and positional signatures and are both strongly enriched relative to the genomic background, consistent with the characteristic features of previously described NusG-sensitive pauses (Yakhnin et al., 2023).

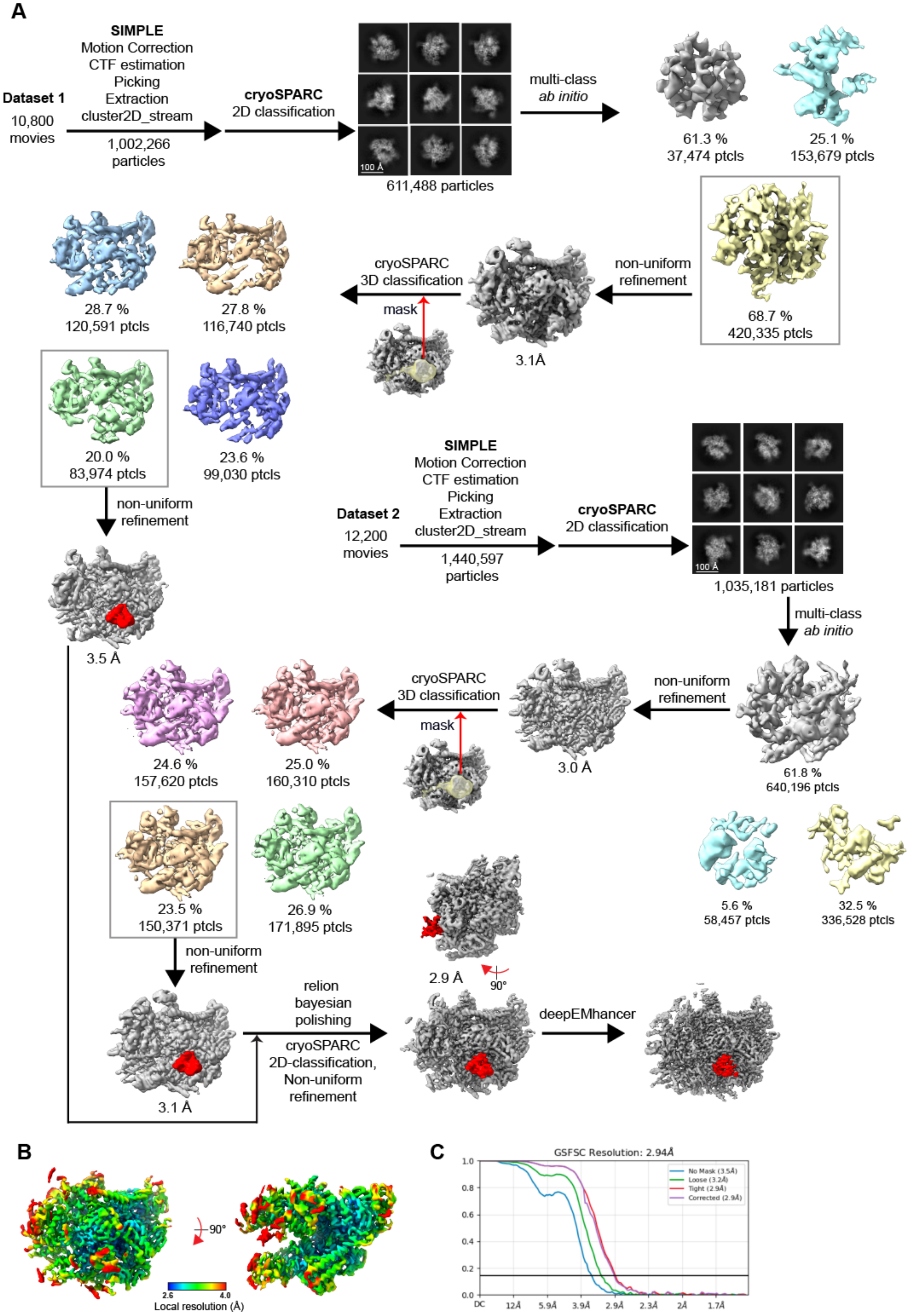

A
Dataset 1
10,800 movies
SIMPLE
Motion Correction
CTF estimation
Picking
Extraction
cluster2D_stream
1,002,266 particles
cryoSPARC
2D classification
100 Å
611,488 particles
multi-class ab initio
61.3 %
37,474 ptcls
25.1 %
153,679 ptcls
68.7 %
420,335 ptcls
non-uniform refinement
3.1Å
cryoSPARC
3D classification
mask
28.7 %
120,591 ptcls
27.8 %
116,740 ptcls
20.0 %
83,974 ptcls
23.6 %
99,030 ptcls
non-uniform refinement
3.5 Å
Dataset 2
12,200 movies
SIMPLE
Motion Correction
CTF estimation
Picking
Extraction
cluster2D_stream
1,440,597 particles
cryoSPARC
2D classification
100 Å
1,035,181 particles
multi-class ab initio
61.8 %
640,196 ptcls
5.6 %
58,457 ptcls
32.5 %
336,528 ptcls
non-uniform refinement
3.0 Å
cryoSPARC
3D classification
mask
24.6 %
157,620 ptcls
25.0 %
160,310 ptcls
23.5 %
150,371 ptcls
26.9 %
171,895 ptcls
non-uniform refinement
3.1 Å
relion bayesian polishing
cryoSPARC 2D-classification, Non-uniform refinement
2.9 Å
90°
deepEMhancer
B
90°
2.6
4.0
Local resolution (Å)
C
GSFSC Resolution: 2.94Å
No Mask (3.5Å)
Loose (3.2Å)
Tight (2.9Å)
Corrected (2.9Å)
1.0
0.8
0.6
0.4
0.2
0.0
DC
12Å
5.9Å
3.9Å
2.9Å
2.3Å
2Å
1.7Å

**Figure S9. Cryo-EM image processing and refinement of the RNAP-YifE complex. Related to Figure 4.**

**(A)** Image-processing workflow used to determine the structure of the RNAP-YifE complex. Two independent cryo-EM datasets were processed separately using SIMPLE for motion correction, CTF estimation, particle picking, and extraction, followed by cryoSPARC 2D classification. Multi-class *ab initio* reconstruction and heterogeneous refinement identified particle populations containing YifE density. Focused three-dimensional classification using a mask encompassing the YifE-binding region resolved YifE-containing subclasses, which were independently refined and subsequently combined. RELION Bayesian polishing and cryoSPARC non-uniform refinement yielded a final 2.9 Å reconstruction. The location of YifE density is highlighted in red.

**(B)** Local-resolution distribution of the final RNAP-YifE reconstruction viewed from two orientations. Maps are colored according to local resolution as indicated.

**(C)** Gold-standard Fourier shell correlation (FSC) curves for the final RNAP-YifE reconstruction. Resolution was estimated using the FSC = 0.143 criterion.

**A**

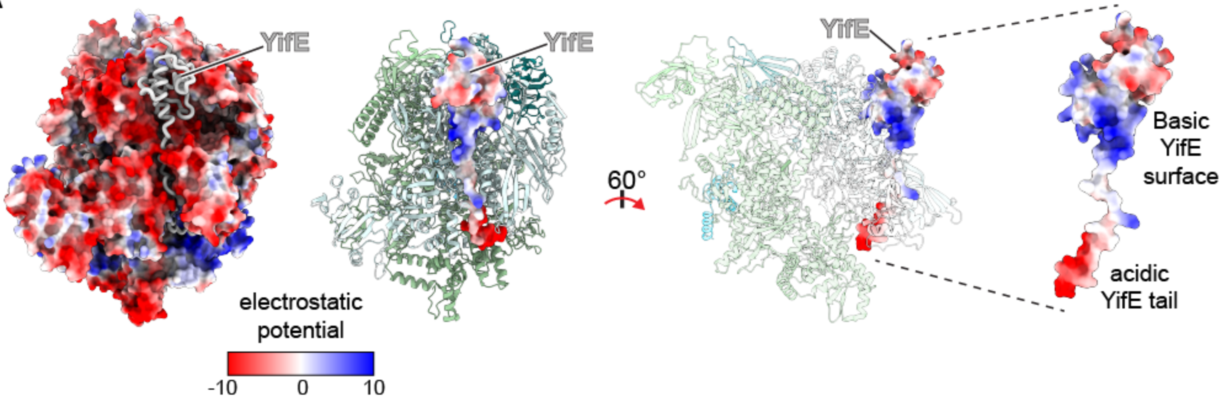


**B**

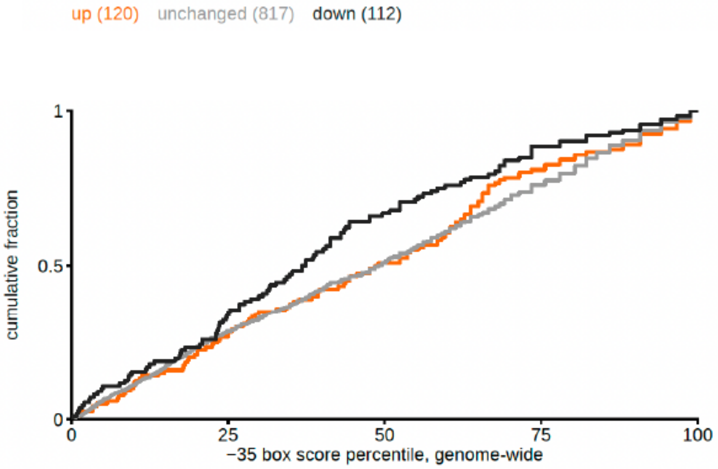


**Figure S10. Structural and promoter analyses supporting the YifE regulatory model. Related to Figure 5.**

**(A)** Electrostatic surface representations of the RNAP-YifE complex. The YifE anchoring domain binds a negatively charged surface of RNA polymerase through a complementary basic patch, masking much of the positive electrostatic potential on YifE upon complex formation. In contrast, the acidic C-terminal tail remains solvent exposed and projects away from the RNAP-binding interface toward the promoter-recognition region. Electrostatic potential is colored from negative (red) to positive (blue).

**(B)** Distribution of −35-element strengths among genes altered in Δ*yifE* (*maoP*) cells. Analysis was restricted to the 1,049 tested genes carrying a single annotated $\sigma^{70}$ promoter. −35 elements were scored independently from −10 elements using the highest-scoring hexamer located 15–33 nt upstream of the mapped transcription start site and converted to percentiles relative to all 1,916 annotated $\sigma^{70}$ promoters. Mean −35-element strength percentiles were 48.0 for genes with increased occupancy in Δ*yifE* (120 genes), 48.5 for unchanged genes (817 genes), and 40.4 for genes with decreased occupancy (112 genes). The difference between the increased and decreased groups was nominally significant (Mann-Whitney $p = 0.042$) but did not remain significant after correction for testing both promoter elements ($p = 0.085$). In contrast to the −10-element analysis shown in Figure 5D, the −35 element does not exhibit a robust association with the Δ*yifE* transcriptional response.

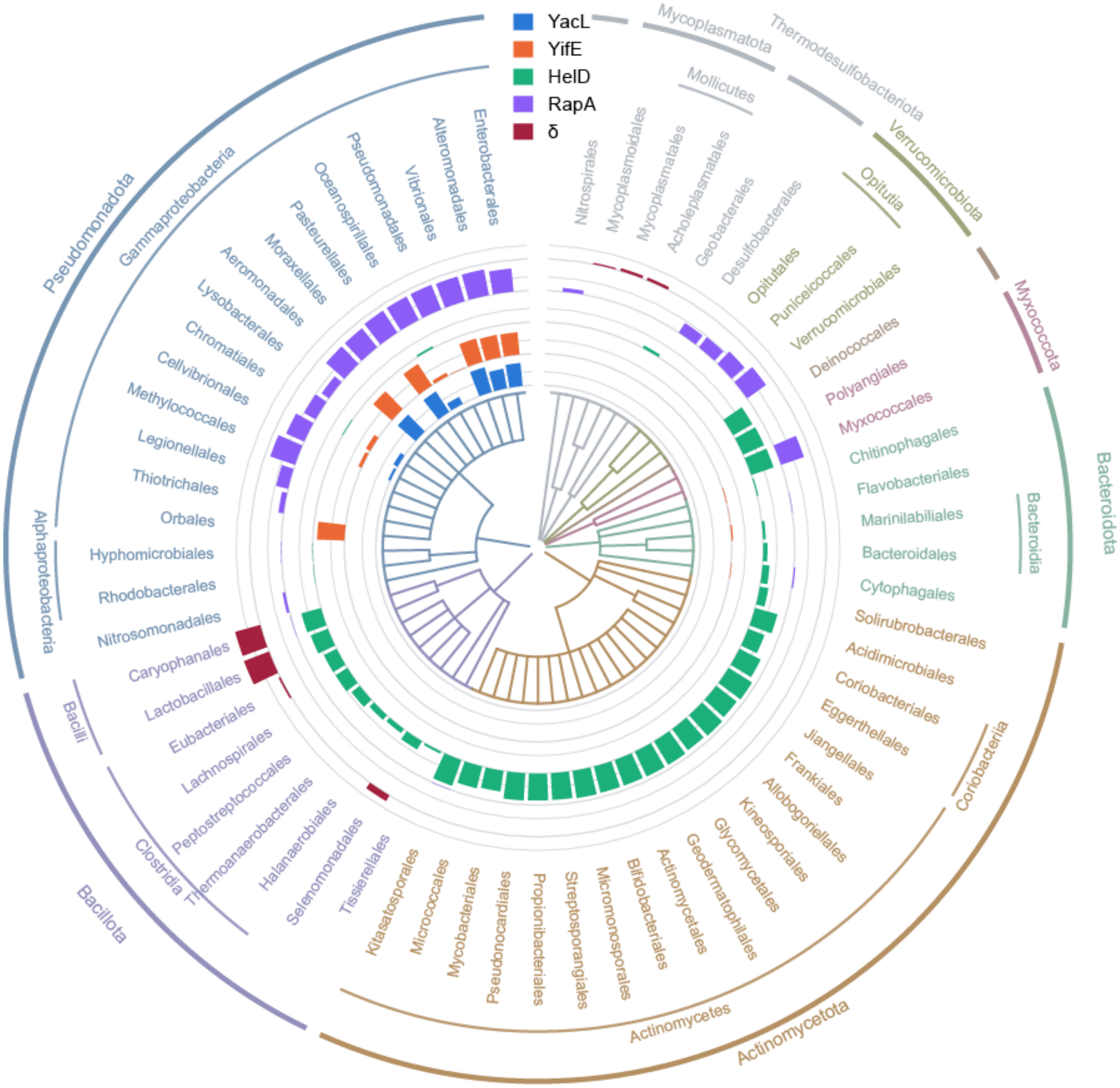


**Figure S11. Taxonomic distribution of YacL, YifE, HelD, RapA and the Bacillota δ subunit across bacterial orders. Related to Figure 6.**

Prevalence of each family among the organisms of 63 bacterial orders, from UniProt Pfam annotations (STAR Methods). The centre is a cladogram showing grouping only; branch lengths carry no information. Rings are YacL (blue), YifE (orange), HelD (green), RapA (purple) and δ (dark red), each bar the percentage of that order's organisms in UniProt carrying the family. δ was counted as PF05066 at 130 to 260 residues with an acidic C-terminal tail, since PF05066 alone is the HARE-HTH domain. YacL and YifE are almost entirely gammaproteobacterial (1,228 of 1,245 and 1,210 of 1,227, with none in the Actinomycetota), HelD is 95% Gram-positive and absent from the Enterobacterales, RapA is predominantly gammaproteobacterial (2,406 of 2,582), and δ is confined to the Bacillota (2,025 of 2,040). Per-order counts and percentages, including the orders not drawn, are given in Table S11.
