## Supplementary material for "RNA polymerase occlusion factors restrict nucleic-acid engagement": Tabl_S5

**Table S5. Cryo-EM data collection, refinement, and validation statistics**

|  | RNA polymerase DSS-treated  Core  (EMD-90081)  (PDB 40GO) | RNA polymerase DSS-treated Initiation complex  (EMD-90084) | RNA polymerase NusG-YacL  (EMD-90082)  (PDB 40GP) | RNA polymerase – YifE  (EMD-90083)  (PDB 40GQ) |
| --- | --- | --- | --- | --- |
| **Data collection and processing** |  |  |  |  |
| Magnification | 165,000 | 165,000 | 165,000 | 165,000 |
| Voltage (kV) | 300 | 300 | 300 | 300 |
| Electron exposure (e–/Å^2^) | 53.7-57.3 | 53.7-57.3 | 51.8-58.3 | 52.4 |
| Defocus range (μm) | -2.0 to -0.5 | -2.0 to -0.5 | -2.0 to -0.5 | -2.0 to -0.5 |
| Pixel size (Å) | 0.732 | 0.732 | 0.731 | 0.732 |
| Symmetry imposed | C1 | C1 | C1 | C1 |
| Initial particle images (no.) | 4,346,241 | 4,346,241 | 4,081,351 | 2,442,863 |
| Final particle images (no.) | 1,153,756 | 241,227 | 1,728,941 | 222,287 |
| Map resolution (Å)  FSC threshold | 2.3  0.143 | 2.6  0.143 | 2.6  0.143 | 2.9  0.143 |
| Map resolution range (Å) | 1.9-12.9 | 2.2-21.1 | 2.2-12.5 | 2.5-21.3 |
| **Refinement** |  |  |  |  |
| Model resolution (Å)  FSC threshold | 2.1  0.5 | -  - | 2.9  0.5 | 2.8  0.5 |
| Map sharpening *B* factor (Å^2^) | deepEMhancer | - | deepEMhancer | deepEMhancer |
| Model composition  Non-hydrogen atoms  Protein residues  Ligands | 23,110  2,949  0 | -  -  - | 24,839  3,164  0 | 23,817  3033  0 |
| *B* factors (Å^2^)  Protein  Ligand | 52.8  --- | -  - | 69.8  --- | 84.5  --- |
| R.m.s. deviations  Bond lengths (Å)  Bond angles (°) | 0.003  0.506 | -  - | 0.004  0.571 | 0.003  0.500 |
| Validation  MolProbity score  Clashscore  Poor rotamers (%) | 1.4  4.8  1.6 | -  -  - | 2.0  7.9  3.9 | 1.8  6.3  3.7 |
| Ramachandran plot  Favored (%)  Allowed (%)  Disallowed (%) | 98.3  1.7  0 | -  -  - | 91.1  2.9  0 | 98.1  1.9  0 |
| CC (mask) | 0.83 | - | 0.76 | 0.80 |
